# Age and sex shape the cellular and molecular architecture of human antiviral immunity

**DOI:** 10.64898/2026.12.04.771085

**Authors:** Marwan Sharawy, Aurélie Bisiaux, Jan Madacki, Zhi Li, Lúa Castelo-Martínez, Yann Aquino, Oguzhan Parasayan, Mohamed Khaled, Cian Reid, Thomas Bigot, Vincent Bondet, Florian Dubois, Farah Rahal, Tom Dott, Slobodan Culina, Bernd Jagla, Milena Hasan, Darragh Duffy, Etienne Patin, Maxime Rotival, Lluís Quintana-Murci, the Milieu Intérieur Consortium

**Author notes:** These authors contributed equally to this work (Aurélie Bisiaux, Jan Madacki). These authors jointly supervised this work (Maxime Rotival, Lluís Quintana-Murci). The full list of members of the Consortium appears at the end of the paper.

## Abstract

Age and sex shape immune response variation, yet their interplay with pathogen exposure, sex-chromosome biology, and genetics remains unclear. We profiled blood cells from 384 age- and sex-stratified individuals by single-cell transcriptomics with and without viral stimulation. Over half of age-associated effects emerge only upon viral challenge, whereas sexual dimorphism is largely pre-established at baseline. Age and sex exert predominantly additive and directionally concordant effects, with virus-induced genes more highly expressed in younger individuals and females. While X-chromosome inactivation escape remains largely stable across age and cellular states, Y-chromosome loss remodels antiviral programs in innate cells. Importantly, Y-chromosome loss in regulatory T cells can arise after T-cell receptor rearrangement, identifying another route to mosaicism beyond age-associated hematopoietic progenitor inheritance. Furthermore, we show that genotype-by-age and genotype-by-sex interactions frequently involve stimulation-responsive genetic effects. These findings reveal how age and sex shape the context-dependent cellular and molecular architecture of human antiviral immunity.

## INTRODUCTION

Age and biological sex are among the strongest determinants of human immune variation.^1–4^ Aging is accompanied by extensive remodeling of the immune system, including changes in cellular composition, progressive immune dysfunction (immunosenescence), and chronic, low-grade inflammation (inflammaging).^2,4–8^ Likewise, sex influences immune cell frequencies, transcriptional states, cytokine production, and antibody responses^9–12^. For example, males generally have higher natural killer (NK) cell frequencies, whereas females exhibit both higher proportions of CD4^+^ T cells and stronger antibody responses to vaccination.^13–16^ These differences are reflected in disease risk, with males showing greater susceptibility to, or severity of, some infectious diseases, whereas autoimmune diseases are more prevalent in females.^1,9,17–20^ Furthermore, immune aging follows distinct trajectories in males and females,^13,21–29^ with sex differences in immune traits and disease susceptibility evolving across the lifespan.^1,19,30–32^

Most studies of age- and sex-associated immune variation have focused on the steady state, but considerably less is known about their effects in response to pathogen exposure. Bulk and single-cell studies show that immune stimulation profoundly remodels transcriptional programs and can reveal effects that are weak or undetectable in unstimulated cells.^33–42^ Distinguishing constitutive from challenge-dependent effects of age and sex is particularly relevant to immune aging, as chronological age reflects both intrinsic biological changes and cumulative environmental and pathogen exposures.^8,43^ Moreover, how age and sex interact to generate sex-specific trajectories of immune aging during immune challenge remains poorly understood.

Sex-chromosome dosage and mosaicism provide additional sources of immune variation.^3,44^ The X chromosome contains numerous immune-related genes, and in females, random X-chromosome inactivation (XCI) generates a cellular mosaic in which either the maternal or paternal X chromosome is silenced.^3,44–46^ Additionally, XCI is incomplete, with at least 23% of X-linked genes showing evidence of escape from silencing and expression from both X chromosomes.^47–49^ XCI escape varies across individuals, tissues, and cell types,^47,48^ while XCI skewing toward preferential inactivation of one parental X chromosome increases with age.^50^ In males, mosaic loss of the Y chromosome (LoY) is the most common somatic chromosomal alteration in blood,^51^ increases markedly with age, and is associated with altered immune function and age-related diseases.^44,52–59^ LoY also varies across immune lineages and is associated with cell-type-specific transcriptional changes.^51,54^ Yet, how these sex-chromosome features vary with age and upon viral encounter across cell types, and how they contribute to transcriptional heterogeneity, remain incompletely characterized.

Host genetic variation is another major determinant of immune heterogeneity, with effects that depend strongly on cellular context. Like transcriptional responses themselves, genetic regulation can be stimulation-dependent: expression quantitative trait loci (eQTLs) show cell-type-specific effects or become detectable only following pathogen exposure.^34,40,41,60^ Although age and sex can also modify genetic effects on gene expression,^61–65^ such interactions have been studied predominantly in unstimulated or bulk tissues, with age and sex often treated as covariates rather than explicitly tested as modifiers of genetic effects. Age and sex alter cellular states and regulatory environments and may therefore modify the magnitude and context dependence of genetic effects.^65^ However, how broadly they influence genetic regulation across cell types during pathogen exposure is largely unknown.

Here, we investigate how age and sex shape antiviral immunity using SARS-CoV-2 and influenza A virus (IAV) as models of common viral infection, whose clinical outcomes vary markedly between sexes and across the life course.^66–68^ We integrate population-scale single-cell transcriptomics following ex vivo viral stimulation with serological profiling and quantitative genetics approaches to characterize the independent and interactive effects of age and sex on immune transcriptional programs across cell types and conditions. We further examine how these effects relate to prior pathogen exposure, disease-associated programs, sex chromosome biology, and regulatory genetic variation.

## RESULTS

### Single-cell analysis identifies age- and sex-dependent shifts in cell composition

We generated a single-cell transcriptomic atlas of peripheral blood mononuclear cells (PBMCs) from 384 healthy individuals aged 30-80 years (52% female, 48% male, **Table S1A-B**). PBMCs were stimulated for 6 h with SARS-CoV-2 (COV; Omicron), influenza A virus (IAV; pdm09), or medium alone prior to scRNA-seq (**Figure 1A**). After quality control, over 1.5 million cells were assigned to 42 immune subsets using iterative clustering, automated label transfer, and integration with CITE-seq data (**Figures 1B**, **S1**, and **S2**; **Methods**). We first examined age- and sex-associated differences in immune cell composition using scCODA.^69^ We recapitulated established hallmarks of immune aging,^15,26,28,29,70^ including declines in naive CD8⁺ and CD8αα⁺ T cells, naive γδ T cells, and MAIT cells, alongside an increase in Th2 CD4⁺ T cells (**Figures 1C** and **S3; Table S1C-D**). Females showed higher frequencies of naive CD8⁺ T cells and switched memory B cells, whereas males were enriched for CD56^dim^ and adaptive NK cells as well as CD14⁺ monocytes. Notably, naive B cells declined selectively with age in males (FDR < 0.05), a pattern validated by flow cytometry (interaction *P* = 6.9 × 10^-4^; **Figure S4A**). Viral stimulation minimally altered immune cell composition at this time-point; therefore, compositional analyses were performed independently of stimulation condition (**Note S1** and **Figure S5**).

**Figure 1.**
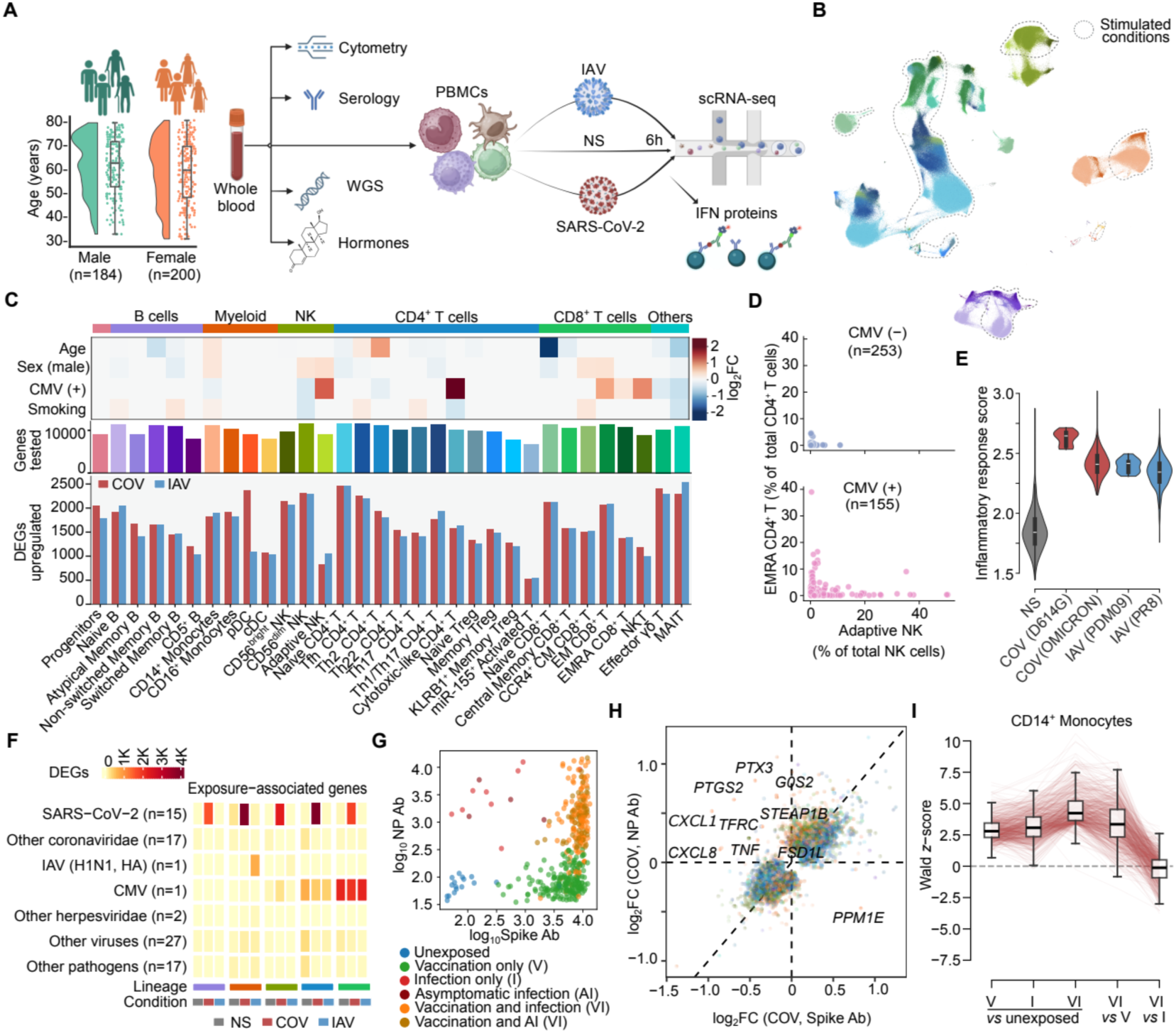
Study design and determinants of immune variation. (A) Schematic of the study design. Figure created with Biorender.com. (B) UMAP of integrated scRNA-seq data, colored by cell type (colors as in C). Dashed outlines mark clusters predominantly composed of cells from SARS-CoV-2- or IAV-+-stimulated samples. (C) Immune cell-type composition and transcriptional activity. *Top:* Effects of age, sex, CMV serostatus, and smoking on cell-type proportions (colors indicate scCODA log_2_ fold changes). *Middle*: Number of expressed genes included in differential expression analyses, by cell type. *Bottom*: Number of genes upregulated by IAV or SARS-CoV-2 (COV) stimulation in each cell type (FDR < 0.05, log_2_FC > 0.3). Only cell types with ≥5 cells in ≥30 individuals are displayed. (D) Flow cytometry-derived estimates of EMRA CD4^+^ T-cell and adaptive NK-cell proportions by CMV serostatus. (E) Donor-level Hallmark inflammatory response scores in CD14⁺ monocytes, unstimulated (NS) or stimulated with two SARS-CoV-2 strains (COV, red) or two influenza A virus strains (IAV, blue). (F) Number of genes associated with prior pathogen exposure in at least one cell type, shown by pathogen family, immune lineage, and stimulation condition. The number of antigens tested is indicated for each pathogen family. (G) Anti-nucleocapsid (NP) versus anti-Spike (Wuhan strain) antibody levels, with donors colored by vaccination and self-reported SARS-CoV-2 infection history. Donors with high anti-NP levels but no reported infection were classified as having serological evidence of previously unreported infection. (H) Gene-expression fold changes associated with a 10-fold increase in anti-Spike or anti-NP antibody levels. Dots represent genes (colored by cell type as in C); genes with significantly different effects between the two antibodies are highlighted. (I) Effects of vaccination and prior infection (self-reported or inferred from serology) on CD14^+^ monocyte responses to SARS-CoV-2 stimulation. Box plots show the median and interquartile range (IQR), with whiskers extending to 1.5× IQR, for Wald *Z*-scores of genes significantly upregulated (FDR < 0.05) in at least one of the vaccinated (V), infected (I) or vaccinated and infected (VI) groups relative to unexposed individuals. Lines connect *Z*-scores of individual genes across five comparisons: vaccination only versus unexposed, infection only versus unexposed, both exposures versus unexposed, both versus vaccination only, and both versus infection only.

As cytomegalovirus (CMV) is a major driver of immune cell composition,^15,71–73^ particularly within adaptive NK and effector-memory T cell compartments (**Figure 1C**), we next asked whether the frequencies of these populations expand in a coordinated manner. Among CMV-seropositive individuals, adaptive NK and EMRA CD4^+^ T cell frequencies were largely decoupled,^74^ with negligible correlations in flow cytometry data (R² = 0.015; **Figure 1D, Table S1E**) and scRNA-seq data (R² = 0.0001; **Figure S4B**). The same pattern was observed in an independent longitudinal cohort^28^ (R² = 0.0003; **Figures S4C-S4F**), where both populations remained stable over a 3-year period, suggesting persistent inter-individual variation rather than short-term temporal fluctuations. Thus, CMV-associated remodeling of these innate and adaptive immune compartments occurs along largely independent axes.

### Prior viral exposure modulates transcriptional responses to viral challenge

Both SARS-CoV-2 and IAV elicited broad transcriptional responses, with 6,535 genes upregulated in at least one cell type and condition (FDR < 0.05, log_2_FC > 0.3; **Table S2A**). Responses to both viruses were highly correlated across cell types, with myeloid cells exhibiting the strongest transcriptional remodeling^75^ (**Figure S6**), and dominated by interferon-stimulated genes (ISGs), reflecting a shared antiviral program (**Figure S6** and **Table S2B**). Plasmacytoid dendritic cells (pDCs) were the main exception, upregulating more than twice as many genes upon SARS-CoV-2 stimulation as upon IAV. Notably, induction of type I and III interferons (IFNs) was weaker and more variable across individuals following SARS-CoV-2 stimulation (**Figure S7**). SARS-CoV-2-stimulated pDCs were additionally enriched for NRF2 signaling (KEAP1-NFE2L2 pathway; R-HSA-9755511; BH-adjusted GSEA *P* = 6.6 × 10^-4^), consistent with NRF2-mediated suppression of IFN signaling during SARS-CoV-2 infection.^76–78^ In CD14⁺ and CD16⁺ monocytes, the response to Omicron lacked the strong inflammatory program reported for the early SARS-CoV-2 D614G strain,^34^ a difference confirmed by targeted stimulation experiments (**Figures 1E** and **S8; Table S2C; Note S2**). Beyond differential gene expression, viral stimulation triggered widespread remodeling of 3′ UTR length, affecting 3,166 genes across cell types (FDR < 0.05; **Table S2D**). In most cases (79.2% of gene-cell type pairs), stimulation induced 3′ UTR shortening, predominantly among upregulated antiviral genes (median odds ratio (OR) ≈ 4.9; median Fisher’s exact *P* < 2.2 × 10^-24^; **Figure S9**). Given that 3′ UTR shortening can enhance mRNA stability and protein production through the loss of microRNA-binding sites,^79,80^ these changes support post-transcriptional regulation as a feature of the antiviral response.^81^

We next asked whether prior pathogen exposure was associated with transcriptional responses to ex vivo viral challenge. We profiled serum levels of 80 antibodies against 30 viral and 7 microbial pathogens (**Methods, Table S2E**). Overall, 32% of tested pathogens were associated with differential expression of over 20 genes in at least one cell type, with CMV, IAV, and SARS-CoV-2 showing the strongest effects (**Figures 1F** and **S10; Table S2F; Note S3**). CMV serostatus was associated with expression of 1,651 genes across baseline and stimulated conditions, with effects concentrated in cell types expanded in CMV-seropositive individuals, consistent with coordinated changes in both cellular composition and transcriptional state accompanying latent infection.^28^ Differentially expressed genes were strongly enriched for cytotoxic pathways, including ‘Cell Killing’ and ‘Leukocyte Mediated Cytotoxicity’, driven by a core gene set (*GZMB, PRF1, NKG7, KLRD1, KLRK1,* and *CD226*), collectively defining a cytolytic effector program (**Figure S11, Table S2G**). By contrast, IAV antibody titers (H1N1 hemagglutinin, HA) were associated with gene expression almost exclusively following IAV stimulation, identifying 604 differentially expressed genes (FDR < 0.05), 94% of which were detected in CD14^+^ monocytes. These genes strongly correlated with IAV stimulation-responsive genes (ρ = 0.71; **Figure S11D**), including ISGs and inflammatory mediators such as *CXCL11*, *IFITM3*, and *SLAMF7*, and were enriched for antigen processing and presentation, TNFα signaling via NF-κB, and type II IFN response pathways (**Table S2H**).

For prior SARS-CoV-2 exposure, among 415 individuals with serological data, 385 had received at least two vaccine doses and 136 reported prior infection. As expected, Spike antibody titers strongly correlated with vaccination status, whereas nucleocapsid (NP) titers were elevated exclusively in previously infected individuals, enabling identification of likely unreported asymptomatic infections (n = 69; **Figures 1G, S12A** and **S12B**). When modeled separately, both NP and Spike titers were associated with expression changes exclusively following SARS-CoV-2 stimulation, most prominently in CD14^+^ monocytes and, to a lesser extent, CD4^+^ T cell subsets (**Figure S10A**). NP- and Spike-associated log₂ fold-change estimates were highly concordant across cell types (median Spearman *r* = 0.846; range 0.62-0.89; **Figures 1H** and **S12C**), and only partially recapitulated HA-associated effects following IAV stimulation (**Figure S13** and **Note S4**).

To distinguish transcriptional responses linked to vaccination and infection, we fitted a joint model including both antibody titers simultaneously, identifying 2,741 and 1,334 genes independently associated with NP and Spike titers, respectively (**Figures S12D** and **S12E; Note S5**). Genes linked to both antibody signatures were correlated with SARS-CoV2 stimulation-responsive genes and enriched for IFN-γ signaling across cell types (**Figure S12F-I; Table S2I**), with increased expression of ISGs including *IRF1*, *SOCS1* and *CXCL10* in CD14^+^ monocytes. By contrast, NP titers specifically marked an inflammatory signature in CD14^+^ and CD16^+^ monocytes, including increased expression of *TNF* and *CXCL8* in CD14^+^ monocytes, together with higher *IFNG* expression in CD56^dim^ NK cells. Exposure-stratified analyses revealed that all exposed groups showed a shared transcriptional response relative to unexposed controls (**Figures 1I** and **S14**; **Note S5; Table S2J**). Individuals with hybrid immunity showed a stronger response than those with vaccination alone, similar to that of infected-only individuals, indicating that prior vaccination and infection leave overlapping transcriptional imprints revealed upon viral re-exposure, rather than qualitatively distinct programs.

### Viral stimulation reveals cryptic cell type-specific effects of immune aging

We next examined how aging affects transcriptional landscapes at baseline and following viral stimulation while correcting for sex and serology-derived covariates (**Methods**). Aging was associated with 6,850 gene-cell type expression changes (4,033 unique genes; FDR < 0.05, |log_2_FC| > 0.005 per year, corresponding to |log_2_FC| > 0.1 over two decades). Age effects were predominantly linear and cell type-specific: naive CD4⁺ T cells were the most affected,^26,28,29,70,82^ with 1,808 age-associated genes across conditions, followed by CD56^dim^ NK cells and CD14⁺ monocytes (**Figure 2A**; **Note S6; Table S3A**). Notably, 55% of age-associated gene-cell type pairs were detected only following stimulation (FDR < 0.05 stimulated, *P* > 0.05 baseline), rising to 76.2% in myeloid cells. Younger individuals exhibited stronger induction of stimulation-response genes and antiviral pathways, including ’Hallmark IFN-α response’, ’negative regulation of viral genome replication’ (GO:0045071), and ’antigen processing and presentation of peptide antigen via MHC class I’ (GO:0002474) (**Figures S15A-F**; **Table S3B**). Although more age-associated genes were detected following IAV than SARS-CoV-2 stimulation, the direction of age effects was highly concordant across stimuli within cell types (**Figures 2B** and **S15G**), with no significant age × stimulus interaction (FDR < 0.05). Age effects were nevertheless stronger for IAV, with regression slopes exceeding 1.0 across most cell types (range, 0.9-2.4; **Figure 2C**). Thus, viral stimuli elicit largely concordant age-associated transcriptional changes that differ primarily in magnitude.

**Figure 2.**
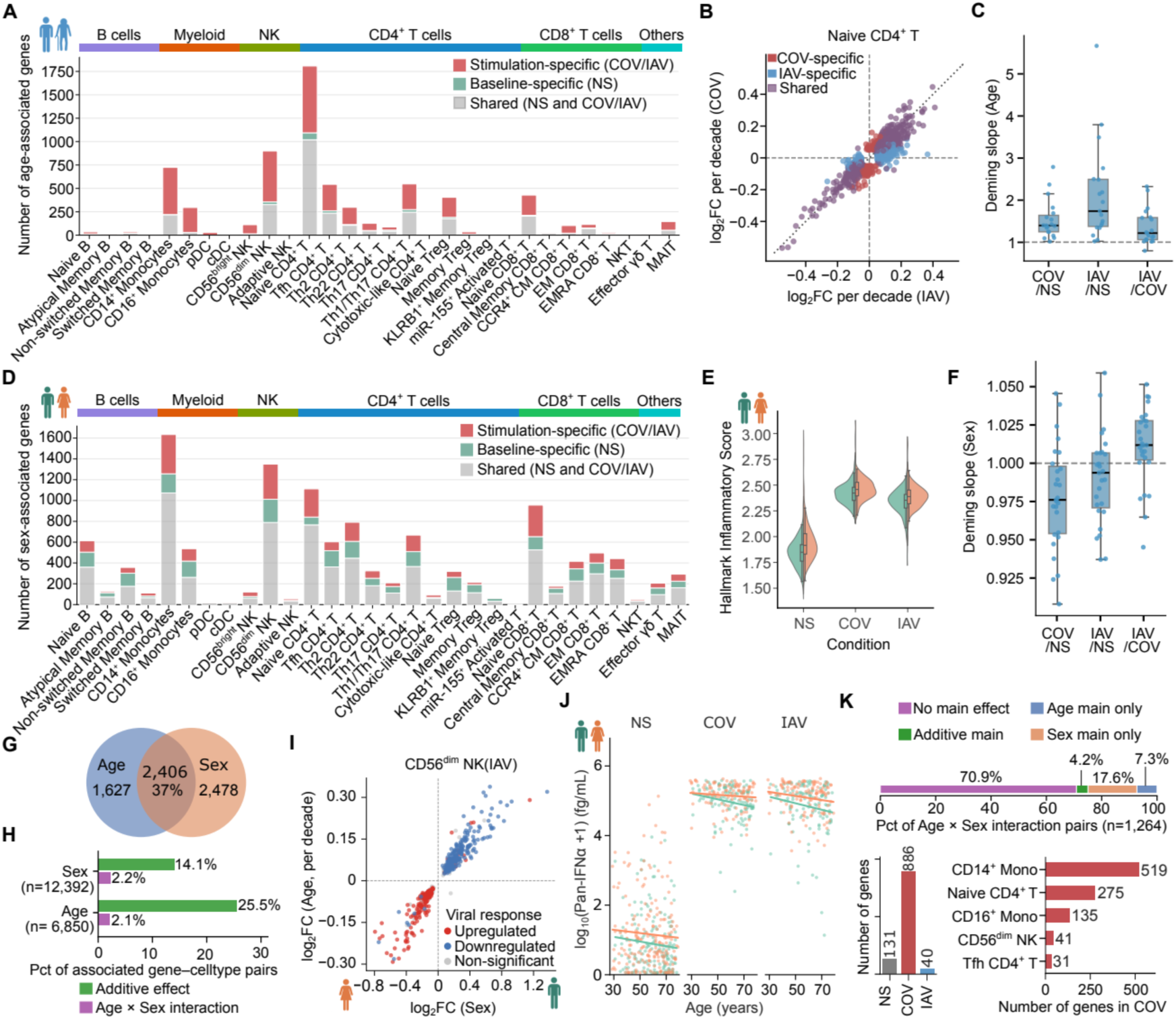
Age and sex shape immune transcriptional responses. (A) Number of age-associated genes by cell type (FDR<5%, |log_2_FC|> 0.05 per decade). Associations are classified as stimulation-specific (*P* > 0.05 at baseline), baseline-specific (FDR < 0.05 at baseline and *P* > 0.05 for both stimuli), or shared. (B) Age-associated expression changes (log_2_FC per decade) in naïve CD4^+^ T cells stimulated with COV or IAV. Genes meeting FDR < 0.05 and |log_2_FC|> 0.05 per decade are colored by their association with age across stimulation conditions. (C) Ratios of age-associated effect sizes between stimulation conditions. Each dot shows the ratio for a given cell type, estimated as the Deming regression slope of age effect sizes in one condition versus another. Dashed line indicates a slope of 1 (equal age-associated effects in both conditions). (D) Same as (A) for sex-associated genes (FDR < 0.05; |log_2_FC|> 0.2). (E) Hallmark inflammatory response scores in CD14^+^ monocytes by sex (male, green; female, orange) and stimulation condition. (F) Same as (C) for sex effects. (G) Overlap between age- and sex-associated genes pooled across cell types and conditions. (H) Percentage of significant sex-associated (n = 12,392) and age-associated (n = 6,850) gene-cell-type pairs exhibiting additive effects (green) or Age × Sex interactions (purple). (I) Comparison of age and sex effects in IAV-stimulated CD56^+^ dim NK cells. Only genes associated with both factors are shown (*DDX3Y* Y-chromosome outlier removed). Colors indicate upregulation (red), downregulation (blue) or no significant response (grey) upon IAV stimulation (FDR<5%, |log2FC|>0.3). (J) Pan-IFNα protein concentrations (log_10_) plotted against age across conditions. Regression lines are fitted separately for males and females (male, green; female, orange). (K) *Top*: Percentage of gene-cell-type pairs with significant Age × Sex interactions (n = 1,264), classified by significant main effects in the additive model (age only, blue; sex only, orange; both, green; neither, purple). *Bottom left*: Number of unique genes with significant Age × Sex interactions by stimulation condition. *Bottom right*: Number of genes with significant Age × Sex interactions under SARS-CoV-2 (COV) stimulation, by cell type.

We further examined the contribution of lifestyle covariates, including 15 variables spanning smoking, diet, and socioeconomic status, and found limited associations with gene expression **(Figure S16; Note S7**), suggesting that these factors explain little of age-associated transcriptional variation in antiviral immunity. Age-associated post-transcriptional effects were also limited, with only five genes showing age-associated changes in 3′ UTR usage across cell types and conditions (**Methods**). Together, these findings reveal a stimulation- and cell type-specific component of immune aging, with age-associated attenuation of antiviral programs becoming more apparent upon pathogen challenge.

### Pre-existing sexual dimorphism persists upon viral exposure

We next assessed the impact of biological sex on transcriptional output and found that sex effects were more broadly distributed across cell types than age effects. Sex was associated with 12,392 gene-cell type expression changes involving 4,884 unique genes (FDR < 0.05, |log_2_FC|>0.2; **Table S3C**). Effects were most pronounced in innate immune subsets, particularly CD14⁺ monocytes and CD56^dim^ NK cells, with 1,634 and 1,350 sex-associated genes across conditions, respectively. Unlike age effects, sex differences were largely preserved across conditions: ∼80% of effects detected following viral stimulation were already present at baseline (**Figures 2D**). Females consistently displayed stronger induction of stimulation-response genes than males, including IFN-related programs, with enrichment of the Hallmark IFN-α and IFN-γ response pathways across multiple cell types (FDR < 0.05, **Figures S17A-S17E**, **Table S3D**). Similarly, the stronger inflammatory profile observed in female CD14⁺ monocytes at baseline persisted following stimulation (FDR < 0.05; **Figures 2E** and **S17F**), characterized by higher expression of the NF-κB component *RELA*, the innate immune sensors *NOD2* and *NLRP3*, and inflammatory cytokines and chemokines such as *IL1B*, *IL6*, *CXCL9*, and *CXCL10*. Despite the persistence of these baseline signatures, viral stimulation attenuated the magnitude of sexual dimorphism, with sex effects up to 10% larger at baseline than following viral stimulation (**Figure 2F**).

As observed for age, sex had limited post-transcriptional effects, with only eight genes showing differential 3′ UTR usage between sexes. Circulating levels of steroid hormones^83^ (n = 17) also showed limited associations with gene expression across cell types and conditions (**Note S7)**, suggesting that transient variation in hormones at the time of sampling accounts for little of the observed sex-associated transcriptional variation in this controlled experimental system, apart from two steroid precursors (11-deoxycortisol and 11-deoxycorticosterone). Collectively, these findings indicate that sex-biased transcriptional programs are largely present before viral challenge and maintained following stimulation, with females displaying stronger innate antiviral and inflammatory transcriptional signatures.

### Age and sex exert predominantly additive effects with context-specific interactions

Age- and sex-associated genes overlapped extensively: 37% of genes associated with either factor were shared (n=2,406 genes, OR = 3.5, Fisher’s exact *P* < 5.5 × 10^-225^; **Figure 2G**). Therefore, we asked whether these shared transcriptional patterns reflected additive or interactive effects. Among age- and sex-associated gene-cell type pairs, additive effects were common (25.5% and 14.1%, respectively), whereas age × sex interactions were rare (2.1% and 2.2%, respectively) (**Figure 2H**; **Table S3E)**. These effects showed a marked directional bias: genes induced upon viral stimulation (FDR < 0.05; |log_2_FC|>0.3) were consistently more highly expressed in females and younger individuals, whereas downregulated genes showed higher expression in males and older individuals. This pattern was consistent across innate and adaptive compartments, including CD56^dim^ NK cells, CD14⁺ monocytes, effector memory CD8⁺ T cells, and naïve, Tfh and Th2 CD4⁺ cells (**Figures 2I, S18,** and **S19; Note S8**), suggesting that attenuated antiviral responses characterize both immune aging and male sex.

To investigate the basis of this attenuation, we quantified IFN-α, IFN-β, and IFN-γ protein levels using Simoa assays (**Methods**). IFN-α showed the strongest association with these transcriptional patterns: its levels declined with age following viral stimulation (IAV: *P* = 0.0173; SARS-CoV-2: *P* = 0.025; baseline > 0.05), were consistently lower in males (*P <* 0.02), and strongly correlated with ISG expression scores (**Figures 2J** and **S20A**). Flow cytometry further revealed an age-associated decline in the frequencies of pDCs, a major source of type I IFNs during viral infection,^84^ together with higher baseline frequencies in females (**Figure S20B**). Adjusting for ISG score modestly reduced age- and sex-associated effect sizes (median reductions of 9.9% and 6%, respectively), while rendering approximately one-third of previously significant associations non-significant (33.6% of age-associated and 35.4% of sex-associated signals, FDR > 0.05) (**Note S9**). This attenuation was strongest following viral stimulation for age-associated effects but at baseline for sex effects. These associations link type I IFN availability to the weaker antiviral transcriptional response observed in males and older individuals, while indicating that most age- and sex-associated regulatory effects extend beyond variation in type I IFN signaling.

Although age×sex interactions were rare among genes with significant age or sex effects, extending the analysis at the transcriptome-wide scale identified 1,264 significant interactions (gene-cell type pairs), representing a regulatory class largely undetected by single-factor models. Notably, 70.9% occurred in gene-cell type pairs lacking both age and sex effects (**Figure 2K; Table S3E**). More than 89% of these interactions were detected following SARS-CoV-2 stimulation and were enriched in CD14⁺ and CD16⁺ monocytes and naive CD4⁺ T cells (**Figure 2K**). Sex-stratified analyses further revealed divergent age-associated transcriptional trajectories following SARS-CoV-2 stimulation. In CD14⁺ monocytes, significant age-associated remodeling was almost entirely male-specific, with 1,212 age-associated genes detected in males compared with only 26 in females (FDR < 0.05; **Figure S21A)**. Accordingly, 50.3% of male-specific age-associated genes exhibited age×sex interactions (interaction *P* < 0.01; **Figure S21B**). These male-specific age-associated changes were enriched for genes involved in response to hypoxia, including *LDHA, PGK1, TPI1,* and *PFKP,* whose expression decreased with age in male CD14⁺ monocytes (NES=-2.86, adjusted *P* < 4.6 × 10^-19^; **Table S3F**). By contrast, age-associated remodeling was predominantly female-driven in CD56^dim^ NK cells and naive CD4⁺ T cells, with ∼3.33- and 3.48-fold more age-associated genes in females, respectively; 28% and 21% of these genes also showed significant age×sex interactions (interaction *P* < 0.01). Together, these findings reveal predominantly additive and directionally concordant effects of age and sex on transcriptional programs, alongside a context- and cell type-specific layer of sex-dependent immune aging.

### Age and sex alter disease-associated transcriptional programs

To investigate the disease relevance of age- and sex-associated transcriptional programs, we used the single-cell disease relevance score (scDRS)^85^ to assess the aggregate expression of GWAS-implicated genes for each individual, cell type, and condition. (**Figure S22; Note S10**). In total, 18 cell types displayed age- or sex-associated scDRS changes from at least one disease (FDR < 0.05; **Figures S23A** and **S23B; Table S3G**). The strongest age effects were observed in baseline CD14^+^ monocytes (four significant traits), where age was associated with increased scores for autoimmune diseases (Graves’ disease and myasthenia gravis, Student’s *P* < 0.002) and decreased scores for hepatitis C and endometriosis (*P* < 0.002). Notably, scores for genes associated with severe COVID-19 decreased with age in SARS-CoV-2-stimulated MAIT cells, linking age-associated MAIT cell remodeling to transcriptional programs associated with COVID-19^86^ (*P* < 0.006, **Figure S23C**). Among cell types contributing to sex-associated differences in disease-associated programs, CD14^+^ monocytes were again prominent (18 trait-condition pairs; FDR < 0.05, **Figure S23B**), with higher scores in females for rheumatic fever, candidiasis, and mononucleosis (*P* < 7.2×10^-4^). Memory regulatory T cells (Tregs) also displayed widespread sex differences (15 trait-condition pairs; FDR < 0.05), with higher scores in females for genes associated with autoimmune diseases such as asthma, systemic lupus erythematosus (SLE) and eczema (*P* < 0.002), while atypical memory B cells showed female-biased scores for Sjögren’s syndrome and Crohn’s disease (*P* < 0.002; **Figure S23D**). Finally, SARS-CoV-2-stimulated CD14^+^ monocytes exhibited sex-dependent age trajectories for programs associated with yeast infection, intestinal infectious disease, and lymph node neoplasm (age × sex interaction; FDR < 0.1), with scores decreasing with age in females but increasing in males (**Figure S23E**). Together, these results indicate that disease-associated transcriptional programs vary with age and sex across immune cell types in a stimulation-dependent manner.

### X-chromosome inactivation escape shapes sex-biased transcriptional programs

We next investigated the contribution of sex chromosome dosage alterations to sex-biased transcriptional programs. Sex-chromosome transcripts were strongly enriched among sex-associated effects: 214 of the 421 tested (50.8%) were differentially expressed in at least one cell type and condition (**Figure 3A**), accounting for ∼12% of the 12,392 sex-associated gene-cell type pairs identified (OR = 4.7; Fisher’s exact *P* < 2.2×10^-16^). We therefore examined whether X-chromosome inactivation (XCI) escape contributes to sex-biased transcriptional variation. To quantify XCI escape, we applied the scLinaX framework,^48^ which models single-cell allele-specific expression to estimate transcription from the inactive X chromosome (Xi). Canonical escapee genes showed higher Xi expression than other X-linked genes outside the pseudoautosomal region (PAR)^47,48^ and escape estimates strongly correlated with female-biased expression of X-linked genes (**Figures 3B,C** and **S24A,B**). By contrast, PAR genes showed little or no sex bias despite high XCI escape, consistent with balanced dosage from both sex chromosomes (**Figures 3C** and **S24B; Table S4A**).

**Figure 3.**
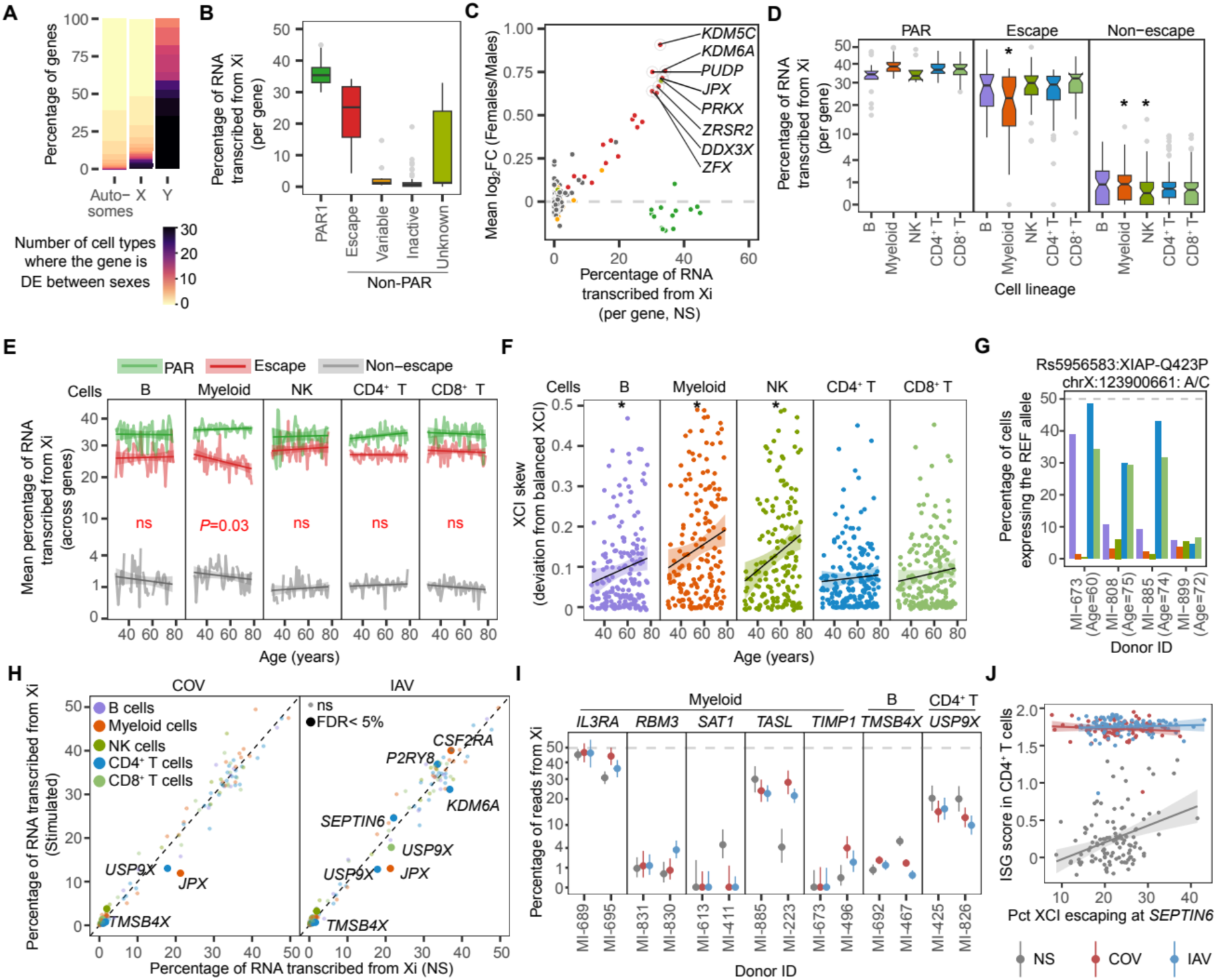
Contribution of X-chromosome inactivation escape to sex-biased transcriptional programs. (A) Cell-type specificity of sex-differentially expressed (DE) genes by chromosome group. Bars show the distribution of the number of cell types in which each gene is differentially expressed between sexes, separately for autosomal, X-linked, and Y-linked genes. (B) Baseline XCI escape levels (Xi expression ratio), stratified by PAR localization and annotated escape status. (C) Sex differences in X-linked gene expression plotted against baseline XCI escape levels. Each dot represents a gene, colored by genomic localization and annotated escape status as in (B). (D) Baseline XCI escape across lineages. Boxplots show distributions of median Xi expression ratios for genes with >30 informative reads in at least three donors, grouped as PAR or non-PAR genes classified as escaping (mean Xi expression ratio > 0.1) or not escaping (mean ratio < 0.1). *Student’s *P* <0.01 (each lineage versus all others). (E) Age-associated variation in XCI escape across lineages. Mean percentage of RNA transcribed from Xi are shown by donor age and lineage for PAR genes (green), non-PAR genes escaping XCI (red, mean Xi expression ratio > 0.1), and non-escaping genes (grey, mean ratio<0.1). For each donor and lineage, Xi expression ratio is estimated across all conditions. Regression lines and 95% CIs are shown for each lineage and escape status; significance is indicated for escape genes (ns: not significant; Student’s test *P* > 0.05). (F) Age-associated increase in XCI skewing across lineages. For each donor, skewing is shown as the absolute deviation from balanced XCI (50%) in the proportion of cells inactivating the reference haplotype. *Student’s test *P* < 0.05. (G) Estimated percentage of cells expressing the reference allele of the non-synonymous variant rs5956583, across five lineages in four donors with high XCI skewing. Colors denote lineages as in F. (H) Baseline (NS) versus stimulated XCI escape levels for SARS-CoV-2 (COV, left) and IAV (right). Each dot represents a gene-lineage pair. Only genes with 30 informative reads in at least three individuals for both conditions are shown. Significant changes are highlighted (FDR < 0.05; XCI escape > 3%). Dashed lines indicate equal expression from both chromosomes. (I) Donor-specific changes in XCI escape following stimulation. For each gene, Xi expression ratios are shown at baseline and after stimulation for the donor with the largest difference between conditions (right) and a randomly selected donor matched for baseline transcript count. Error bars indicate 95% binomial CIs. (J) ISG expression scores in CD4^+^ T cells plotted against Xi-derived expression of *SEPTIN6*. Colors indicate stimulation conditions; regression lines and 95% CIs are fitted separately for each condition.

XCI escape varied across cell types: myeloid lineages displayed both weaker escape of canonical escapee genes and greater leakage from inactivated genes, suggesting reduced escape specificity (Student’s *P* < 0.008; **Figure 3D**). Escape remained largely stable with age, declining modestly in myeloid cells (*P* < 0.03; **Figure 3E**). By contrast, we confirmed an age-associated increase in XCI skewing toward a single parental haplotype,^50^ particularly in myeloid and NK cell lineages (adjusted Student’s *P* < 0.038; **Figures 3F** and **S24C; Table S4B**). Illustrating the functional potential of lineage-specific XCI skewing, we identified nine women carrying heterozygous X-linked nonsynonymous variants for which <5% of cells expressed the reference allele in at least one lineage. These included the rs5956583 (Gln423Pro) variant in *XIAP*, which alters its ubiquitin-associated domain and has been associated with increased TNF-α secretion and periodic fever syndromes^87^ (**Figure 3G**).

These observations highlight how age-associated XCI skewing can generate extreme, lineage-specific allelic imbalance at loci carrying heterozygous non-synonymous variants.

We next examined the effects of viral stimulation on XCI escape. Xi expression ratios remained highly stable across conditions (Spearman’s ρ > 0.94; **Figure 3H**), yet seven escapee genes (*CXorf38*, *DDX3X*, *FUNDC1*, *KDM6A*, *PRKX*, *UBA1*, and *ZRSR2*) were induced by viral challenge. Among these, *DDX3X,* a well-established regulator of antiviral responses,^88^ showed consistently higher expression in females across multiple cell types following stimulation (|log_2_FC| > 0.34 across 27 cell types, Xi expression ratio = 31%). We also identified 10 genes with modest but significant stimulation-induced changes in Xi expression ratios (|ΔXi expression ratio| = 0.2-9.2%; adjusted Student’s *P* < 0.05; **Table S4C**), including the XIST activator *JPX* and the receptor *CSF2RA* in myeloid cells, and the hematopoietic regulator *SEPTIN6* in CD4^+^ T cells (**Figure S24D**). XCI escape also varied among individuals, with Xi expression of the TLR7/8 adaptor *TASL* and the receptor *IL3RA* increasing upon stimulation in a subset of individuals (|ΔXi expression ratio| = 3-24%, BH-adjusted Fisher’s exact *P* <0.05; **Figures 3I** and **S24E; Table S4D**). Finally, XCI escape at *SEPTIN6* and PAR-located *P2RY8* was associated with increased basal ISG expression and reduced SARS-CoV-2-induced ISG responses in CD4^+^ T cells, respectively (FDR < 0.05; **Figures 3J** and **S24F; Table S4E**). Collectively, these findings show that XCI escape is largely stable with age and following viral challenge, while gene- and individual-specific variation in Xi expression is associated with antiviral transcriptional responses in females.

### Regulatory T cells reveal a noncanonical form of mosaic Y chromosome loss

We next investigated mosaic loss of the Y chromosome (LoY)^51^ as a source of immune variation in males. We quantified LoY using bulk whole-genome sequencing (WGS) and, at single-cell resolution, by identifying cells lacking expression of Y-linked genes (**Methods; Figures 4A** and **S25; Note S11; Table S5A**). LoY frequencies varied markedly across immune lineages, peaking in NK and myeloid cells and lowest in T cells, consistent with previous studies^53,54^ (**Figures 4B** and **S25D**). LoY also increased with age in innate and hematopoietic progenitor cells, reaching up to 80% of these compartments in one donor (**Figures S25D** and **S26**). Within individuals, LoY frequencies were highly concordant across lineages, with strong correlations between hematopoietic progenitors and their differentiated progeny (**Figures 4C** and **S25E**), supporting a model in which age-associated LoY is propagated from hematopoietic progenitors.^51^

**Figure 4.**
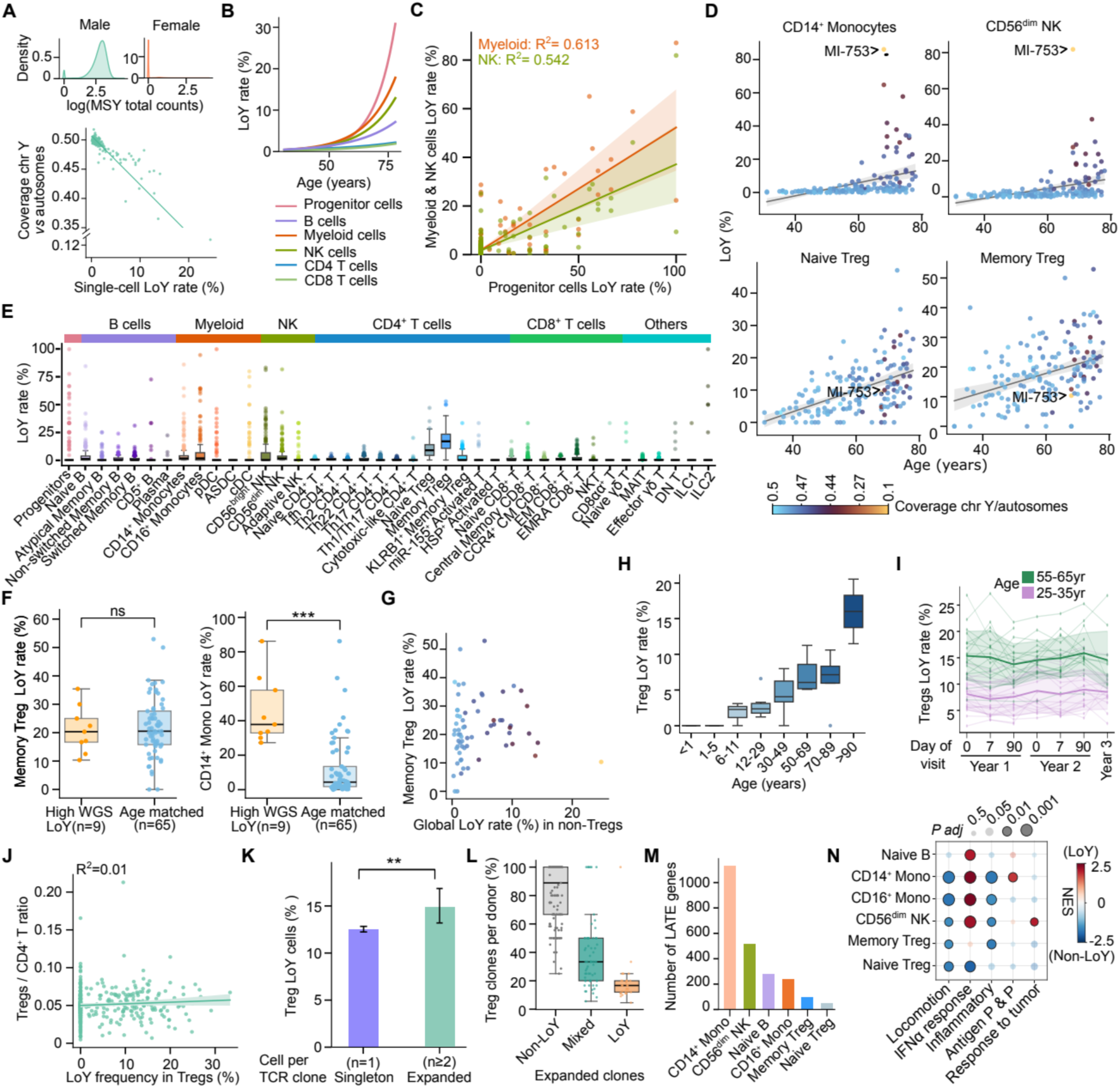
Distinct routes of Y-chromosome loss in innate leukocytes and Tregs. (A) *Top*: Distribution of log-transformed summed reads per cell from the male-specific region of chromosome Y (MSY) in male (green, left) and female (orange, right) donors. *Bottom*: Donor-level chrY/autosome coverage from WGS versus single-cell LoY rate. Each dot represents a male donor; the line shows a linear fit (note the y-axis break). (B) Age-associated LoY rates by immune lineage, modeled using a Gaussian GLM with a log link. (C) Myeloid (orange) and NK (green) LoY rates versus progenitor LoY rate. Dots represent donors; lines show linear fits with 95% CIs; R² values are indicated. (D) LoY rates versus age for CD14⁺ monocytes, CD56^dim^ NK cells, naive Tregs, and memory Tregs. Dots represent donors, colored by chrY/autosome coverage (scale below); lines show linear fits with 95% CIs. Donor MI-753, with high global LoY, is highlighted. (E) LoY rates by cell type, grouped by lineage (top bar). Boxplots show medians and interquartile ranges (IQRs), whiskers extend to 1.5 × IQR, and dots represent individual donors. (F) Memory Treg (left) and CD14⁺ monocyte (right) LoY rates in donors with high WGS-derived LoY (chrY/autosome coverage < 0.45; orange, n = 9) versus age-matched donors (blue, n = 65). Boxplots show medians and IQRs, whiskers extend to 1.5 × IQR, and dots represent donors. ns, not significant; *** *P* < 0.001 (Wilcoxon rank-sum test). (G) Memory Treg LoY rates versus LoY rates in non-Treg cells across donors; dots are colored by chrY/autosome coverage (scale as in D). (H) Treg LoY rates across age groups in an independent cohort^82^. Boxplots show medians and IQRs, with whiskers extending to 1.5 × IQR. (I) Longitudinal LoY rates in total Tregs from donors aged 25-35 years (purple) and 55-65 years (green), sampled over 3 years^28^. Thin lines represent individual donors; thick lines show group means with 95% CIs. (J) Flow cytometry-derived Treg frequency (Treg/CD4⁺ T-cell ratio) versus Treg LoY rate across donors. The line shows a linear regression fit with shaded 95% CIs; R² is indicated. (K) Percentage of LoY cells among Tregs belonging to singleton (one cell) or expanded (≥ 2 cells) TCR clonotypes in an independent cohort ^29^. Bars show means with 95% binomial CIs; \*\**P* < 0.01. (L) Per-donor proportions of expanded Treg clonotypes containing only Y-retaining cells (non-LoY), both LoY and Y-retaining cells (mixed), or only LoY cells (LoY)^29^. Boxplots show medians and IQRs of non-zero values, whiskers extend to 1.5 × IQR, and dots represent donors. (M) Number of LoY-associated transcriptional effect (LATE) genes by cell type, identified by differential expression between LoY and non-LoY cells within donors (MAST mixed model, FDR < 0.05, |log_2_FC>0.1|). (N) Gene set enrichment analysis comparing LoY and non-LoY cells by cell type for selected gene sets (GO:BP locomotion, inflammatory response, antigen processing and presentation [P & P], response to tumor cell, and Hallmark IFNα response). Color indicates normalized enrichment scores (NES; red, increased in LoY; blue, decreased in LoY); dot size indicates BH-adjusted *P*-values.

Tregs, however, deviated from this canonical pattern. Memory and naive Tregs showed the highest LoY frequencies^54^ (median 17% and 12%, respectively; **Figures 4D,E**). Notably, LoY in Tregs was detected in nearly all donors, including young individuals and those with little or no detectable LoY in other cell types. Among individuals with high global LoY frequency, whose non-Treg LoY closely tracked WGS-based estimates, Treg LoY remained comparable to that of age-matched individuals (**Figures 4F,G** and **S27**). In two independent cohorts,^28,82^ we detected LoY-positive Tregs from 6 years of age, with frequencies remaining stable over 3 years of follow-up (**Figure 4H,I**). These observations suggest that Treg-associated LoY is partly uncoupled from age-associated hematopoietic LoY. Flow cytometry further showed that neither Treg global abundance nor their proportion within the CD4⁺ compartment correlated with global or Treg-specific LoY levels (**Figures 4J** and **S27**).

To examine whether Treg-associated LoY could arise during peripheral clonal expansion, we analyzed paired single-cell TCR/BCR-sequencing data from an independent healthy aging cohort.^29^ Tregs again showed the highest LoY frequencies (**Figure S28A**), with little evidence of clonal dominance across naive and memory subsets (mean normalized Gini coefficient = 0.007). Nonetheless, LoY-positive Tregs were significantly enriched in expanded clonotypes (>1 cell per clonotype, n = 722) compared with singletons (**Figure 4K**; OR = 2.29, Fisher’s exact test *P* = 9.72 × 10^-19^). Remarkably, 142 expanded clonotypes (19.7%) contained both LoY-positive and Y-retaining cells sharing identical TCR sequences (**Figures 4L** and **S29, Table S5B,C**). As TCR identity is established through somatic V(D)J recombination, these mixed clonotypes provide strong evidence of LoY acquisition after TCR-rearrangement. By contrast, naive B cells, which also displayed LoY (mean 4% in our study and 6.6% in the healthy aging cohort^29^) but undergo minimal peripheral division, contained exclusively singleton LoY-positive BCR clones, consistent with progenitor-derived LoY. Together, these findings identify post-TCR-rearrangement acquisition of LoY in Tregs as an additional route to Y-chromosome mosaicism, beyond canonical age-associated LoY inheritance from hematopoietic progenitors.

### LoY preferentially remodels antiviral programs in innate leukocytes

To characterize the transcriptional consequences of LoY, we mapped LoY-associated transcriptional effects (LATEs; **Methods; Note S12**), identifying 1,847 autosomal and 45 non-PAR X-linked genes with LATEs in at least one cell type (FDR < 0.05, log_2_FC>0.1; **Table S5D**). LATEs were concentrated in CD14⁺ monocytes and CD56^dim^ NK cells (1,132 and 515 genes, respectively; **Figure 4M**), whereas transcriptional effects in Tregs were limited (51 and 101 genes in naive and memory Tregs, respectively). LoY-positive cells showed decreased expression of genes involved in ‘regulation of locomotion’ (GO:0040012, mean NES=-1.64, BH-adjusted *P* < 0.05 in 5 out of the 6 cell types tested; **Figure 4N**; **Table S5E**) and ‘inflammatory response’ (GO:0006954, mean NES=-1.56, BH-adjusted *P* < 0.05 in 4 out of 6 cell types). Notably, LoY was associated with increased expression of type I IFN-responsive genes across all non-Treg lineages (Hallmark IFNα response, MSigDb M5911, mean NES=2.2, BH-adjusted *P* < 8.3×10^-4^), whereas the opposite pattern was observed in naive Tregs (NES=-2.02, BH-adjusted *P* < 8.3×10^-4^), with decreased expression of key ISGs such as *IFITM1* and *IFITM2*, as well as *NFKB1*.

LoY was also associated with cell-type-specific effector programs in innate cells. In CD14⁺ monocytes, LoY was associated with increased expression of genes involved in MHC class I antigen presentation (e.g., *HLA-A*, *HLA-B*, *HLA-C,* and *HLA-E*; GO:0002474, NES = 2.1, BH-adjusted *P* < 0.002). In CD56^dim^ NK cells, genes upregulated in LoY cells were enriched for pathways related to antitumor responses (e.g., *NKG7*, *KLRC2,* and *HAVCR2*; GO:0002347; NES=1.97; BH-adjusted *P* < 0.036), NK cytotoxicity (GO:0042267) and cell killing (GO:0001906) (**Table S5E**). Collectively, these findings reveal pronounced cell-type-specific transcriptional effects of LoY, with canonical age-associated LoY preferentially linked to the remodeling of antiviral and effector programs in innate leukocytes, highlighting a source of immune heterogeneity in older males.

### Age and sex modify context-dependent genetic regulation

To map the genetic basis of variation in antiviral immunity, we performed molecular quantitative trait loci (molQTL) mapping for gene expression (eQTLs), transcriptional responses to viral stimulation (reQTLs), and isoform usage (isoQTLs) across lineages, cell types, and conditions (**Methods; Note S13**). At the cell-type level, we identified 11,102 eQTLs affecting 7,087 genes, 2,045 reQTLs affecting 1,865 genes, and 734 isoQTLs affecting 666 genes (FDR < 0.05; **Figures S30A-D; Table S6A**). Effect sizes of reQTLs were highly correlated between IAV and SARS-CoV-2 stimulation (Spearman’s ρ = 0.95; **Figure S30E**), whereas the three molQTL classes showed distinct genomic distributions (**Figures 5A,B** and **S31A**). MolQTLs were enriched among variants associated with complex traits, with 193 colocalizing with immune or infectious disease loci (PP_H4_ > 0.8; **Figures S31B,C; Table S6B**). Evolutionary analyses identified 19 GWAS-colocalizing molQTLs that also colocalized with signatures of positive selection (PP_H4_ > 0.8; **Figures S31C-F; Table S6C**) and revealed that highly constrained genes were depleted for molQTLs but more likely to harbor disease-associated alleles (**Figures 5C,D**). More broadly, highly constrained genes were less likely to differ between males and females but more likely to be age-associated, whereas rapidly evolving genes were enriched among sex-associated genes (**Figures 5E** and **S32; Note S14**).

**Figure 5.**
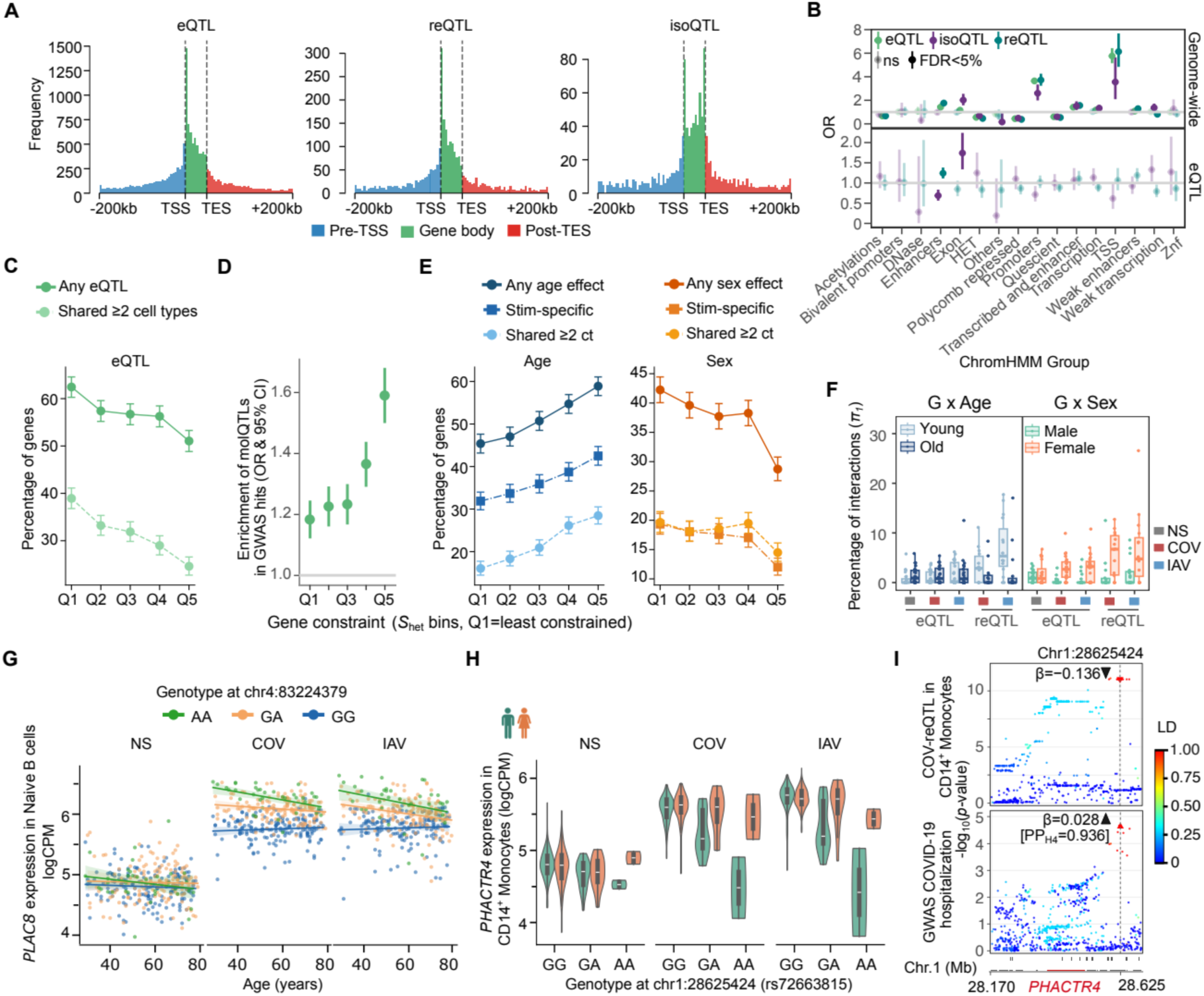
Molecular QTLs are shaped by gene constraint and modulated by age and sex. (A) Positional distribution of index SNPs from independent eQTL, reQTL, and isoQTL signals relative to gene structure. Each gene body was scaled to 50 kb between the transcription start site (TSS) and transcription end site (TES), with 200-kb flanking regions shown at their true scale. SNPs are colored by location: pre-TSS (blue), gene body (green), and post-TES (red). (B) Enrichment of molecular QTL variants across ChromHMM chromatin state groups. *Top:* Enrichment of eQTL (green), isoQTL (purple), and reQTL (teal) variants relative to all tested variants genome-wide. *Bottom:* Enrichment of isoQTL and reQTL variants relative to baseline eQTL variants. Points show odds ratios (ORs) with 95% binomial CIs; filled symbols indicate FDR < 0.05, and open symbols indicate non-significant results (ns). (C) Percentage of genes with at least one eQTL (green) or with an eQTL shared across ≥2 cell types (light green), by quintile of selective constraint (*s*_het_; Q1, least constrained; Q5, most constrained). Error bars indicate 95% binomial CIs. (D) Enrichment of molecular QTLs among GWAS hits across quintiles of selective constraint (*s*_het_). Points show ORs with 95% binomial CIs. (E) Percentage of genes associated with age (left, blue) or sex (right, orange) by *s*_het_ quintile, considering all associations, stimulation-specific effects (stim), or effects shared across ≥2 cell types. Error bars indicate 95% binomial CIs. (F) Proportion of molecular QTLs with G × age (left) or G × sex (right) interactions, estimated from interaction *P*-value distributions (Storey’s π_1_), for eQTLs and reQTLs under each condition. Interactions are stratified by effect direction: stronger allelic effects in younger versus older donors (left) and in males versus females (right). Boxes show medians and IQRs, whiskers extend to 1.5 × IQR, and dots represent individual cell types. (G) Example of a G × age interaction: *PLAC8* expression (logCPM) in naive B cells versus donor age, stratified by genotype at chr4:83224379 (rs11933384) under each condition. Lines show genotype-specific linear fits. (H) Example of a G × sex interaction: *PHACTR4* expression (logCPM) in CD14⁺ monocytes by genotype at chr1:28625424 (rs72663815) under each condition. Violins show expression distributions; inner boxes show medians and IQRs (females, orange; males, green). (I) Colocalization at the *PHACTR4* locus between a SARS-CoV-2-induced reQTL in CD14⁺ monocytes (top) and a GWAS signal for COVID-19 hospitalization (bottom, HGI-B2). Variants are colored by LD (r²) with the reQTL index SNP rs72663815 (red diamond). The reQTL effect sizes (β) and posterior probability of a shared causal variant (PP_H4_) are indicated; the genomic position of *PHACTR4* is shown below.

We next assessed the modulation of genetic regulatory effects by age and sex, identifying 37 molQTLs with genotype-by-age (G×age) and 57 with genotype-by-sex (G×sex) interactions in at least one cell type or stimulation condition (FDR < 0.1; **Table S6A**). These interactions were highly cell type-specific: 92% of G×age and 95% of G×sex interactions were detected in a single cell type, and 84% and 54%, respectively, involved reQTLs. Accounting for weaker effects undetectable at the current sample size (**Methods**), we estimated that, on average across cell types, 1.7% and 3.9% of eQTLs had age- and sex-dependent effects (π_1_), respectively, rising to 10% and 8% among IAV reQTLs (**Figure 5F; Table S6D**). We then examined interaction directionality among reQTLs, which capture genetic effects on stimulation-induced expression changes. Among reQTLs with G×age interactions, genetic effects were systematically stronger in younger individuals following IAV stimulation (adjusted Wilcoxon rank-sum *P* = 0.024; **Note S15**), whereas those with G×sex interactions had stronger effects in females following stimulation with either virus (adjusted Wilcoxon rank-sum *P* = 0.036).

An illustrative G×age interaction involved the rs11933384-A allele, associated with a stronger *PLAC8* response to SARS-CoV-2 stimulation in naive B cells from younger individuals (**Figure 5G**). *PLAC8* is an interferon-responsive gene implicated in IFNγ production, autophagy, and SARS-CoV-2 entry into host cells,^89,90^ illustrating age-dependent genetic regulation in a specific cellular and stimulation context. A G×sex interaction involved a cis-reQTL for *PHACTR4*, a phosphatase and actin regulator involved in macrophage migration and phagocytosis.^91^ In stimulated CD14^+^ monocytes, *PHACTR4* expression decreased more strongly in males carrying the minor allele (**Figure 5H**). This signal colocalized with a genetic association for COVID-19 severity^92^ (COVID-B2; PP_H4_ = 0.92), with lower *PHACTR4* expression associated with increased hospitalization risk (**Figure 5I)**, notably in light of the documented male bias in COVID-19 severity.^93^ Together, these findings reveal cell-type- and stimulation-specific modulation of genetic regulatory effects by age and sex, linking context-dependent regulation to immune heterogeneity and disease-associated variation.

## DISCUSSION

Our findings reveal a cryptic dimension of immune aging that only becomes apparent only upon viral challenge: diminished induction of antiviral programs with age, particularly those mediated by type I IFN. This extends the molecular framework of immune aging beyond chronic inflammation and declining immune function at steady-state,^5,6,94–96^ revealing reduced antiviral responsiveness that may contribute to greater viral disease severity.^30,97,98^ Sex follows a different pattern: transcriptional differences between females and males are already present at baseline and are modestly attenuated, rather than amplified, by stimulation. The limited transcriptional associations with measured lifestyle factors and circulating steroid hormones suggest that intrinsic age- and sex-related factors shape immune transcriptional programs. CD14^+^ monocytes and memory Tregs show systematic sex biases in transcriptional programs associated with infectious and autoimmune diseases (**Figure S23**), consistent with established sex differences in immune-mediated disease susceptibility.^1,9,17–20^ Viral challenge further reveals sex-dependent trajectories of immune aging that may contribute to differences in disease risk across the lifespan.^1,23,26^. Age and sex exert largely additive but directionally concordant effects, with virus-induced genes more highly expressed in females and younger individuals. Yet SARS-CoV-2 stimulation unmasks cell type-specific age-by-sex interactions, including at *NLRP3,* whose expression increases with age specifically in male monocytes. Given the role of the NLRP3 inflammasome in SARS-CoV-2-driven inflammation and COVID-19 severity,^99,100^ this interaction suggests sex-dependent aging of myeloid inflammatory programs.

Sex-chromosome biology adds distinct sources of immune heterogeneity. XCI escape remains largely stable with age and viral stimulation, whereas LoY follows age- and cell type-dependent patterns.^52–54,101^ Strikingly, our analysis identify a noncanonical route of LoY acquisition in Tregs. Canonical LoY arises in hematopoietic stem and progenitor cells and propagates to differentiated progeny, particularly NK and myeloid cells.^51^ The low LoY frequencies in conventional T cells may reflect selection against Y-chromosome-deficient cells or the longevity of peripheral T cells, some of which may have differentiated before LoY occurred in progenitors.^51^ By contrast, LoY in Tregs is detectable from childhood, in individuals with little or no LoY elsewhere and, importantly, within mixed clonotypes containing both LoY-positive and Y-retaining cells with identical TCR sequences. These clonotypes provide strong evidence of LoY acquisition after TCR rearrangement, potentially during peripheral Treg expansion, consistent with higher LoY frequencies in memory than naïve Tregs (**Figure 4E**). The lack of association between LoY frequency and Treg abundance further argues against preferential differentiation of LoY-positive CD4⁺ T cells into Tregs.^54,101^ Why LoY accumulates specifically in Tregs remains unclear. Their high peripheral turnover relative to conventional memory CD4^+^ T cells^102^ may create more opportunities for mitotic Y-chromosome loss, consistent with evidence linking LoY to chromosome mis-segregation during cell division.^51^ The limited transcriptional impact of LoY in Tregs compared with innate leukocytes,^53,59^ together with its longitudinal stability, suggests that Y loss may be well tolerated in this lineage. Treg-associated LoY may thus have functional implications distinct from those of canonical LoY associated with mortality and disease.^103–105^ Functional assays and longitudinal clonal tracking are needed to establish the mechanisms and consequences of Treg-associated LoY.

Our genetic analyses show that age and sex modify genetic regulatory effects in ways that depend on cell identity and viral exposure, revealing interactions that may be missed by steady-state or bulk-tissue QTL analyses.^61–65^ G×age effects at reQTLs tend to be stronger in younger individuals and are not enriched among constrained genes, a pattern that contrasts with a simple extension of Medawar’s hypothesis of aging^106^ in which late-acting variants escape purifying selection and accumulate near constrained genes (**Note S15**). Non-genetic influences, including prior infections and epigenetic drift, may increasingly shape antiviral responses with age, reducing the relative contribution of genetic variation. Constrained genes are enriched for age-associated expression changes but not G×age interactions, potentially reflecting their scarcity of common cis-regulatory variants^107,108^ and suggesting a greater contribution of non-genetic or trans-regulatory mechanisms to their age-associated expression patterns. Sex-biased genes, by contrast, are enriched among rapidly evolving loci, consistent with sex-specific selective pressures. Stronger genetic effects in females at reQTLs with G×sex interactions may reflect sex differences in the genetic regulation of antiviral immunity, alongside their more vigorous immune responses.^9^ Additional G×age and G×sex interactions may emerge in other life stages, hormonal states, or tissues undergoing substantial age- or sex-dependent remodeling, including the thymus, adipose tissue, and reproductive or mucosal sites.^65^

Together, our findings reveal complementary dimensions of immune aging and sexual dimorphism, spanning antiviral responsiveness, sex-chromosome regulation and mosaicism, and context-dependent genetic regulation. In doing so, they provide a molecular framework for investigating age- and sex-related differences in susceptibility to infectious and immune-mediated diseases.

### Limitations of the study

Our experimental design captures only a subset of the contexts in which age and sex shape immune responses. Stimulations IAV and SARS-CoV-2 were performed at a single time point, limiting our ability to detect age- and sex-dependent effects at other stages of the response or following exposure to other pathogens. PBMCs were cultured in a controlled ex vivo system that does not preserve the donor-specific hormonal milieu and therefore cannot capture the acute effects of circulating hormones. Additionally, PBMC profiling excludes granulocytes and tissue-resident immune populations, whose responses may exhibit distinct age- and sex-dependent trajectories. Our cohort does not include children or adolescents, among whom effects may be more pronounced and nonlinear. Finally, the detection of G×age and G×sex interactions is limited by statistical power, particularly for weaker effects and those involving genes under strong evolutionary constraint. Larger cohorts spanning broader age ranges and biological contexts will be needed to characterize these effects more fully.

## METHODS

### Clinical protocol and sample collection

Detailed clinical protocols, ethics approvals, and study implementation for the Milieu Intérieur V3 cohort are described in detail in ref.^43^. Briefly, this 10-year follow-up Milieu Intérieur study included 415 compensated participants from the original cohort of 1,000 healthy individuals.^109^ The study was approved by the French ‘Agence Nationale de Sécurité du Médicament’ (ANSM) on 30th November 2021 and by the ‘Comité de Protection des Personnes — Nord Ouest III’ on 27th January 2022. The study was sponsored by the Institut Pasteur (ID-RCB Number: 2021-A02621-40) and conducted as a single-center study without any investigational product. The protocol was registered on ClinicalTrials.gov (study# NCT05381857). The study was designed to be a 10-year follow-up of the original Milieu Intérieur “V1” cohort (NCT01699893 and NCT03905993), and prior enrollment in the V1 study was used as the principal inclusion criterion. A single visit was organized between March and October 2022, during which participants completed health questionnaires and medical examinations and provided blood and nasal swab samples at Biotrial, Rennes, France (Contract Research Organization, SIREN: 351 643 523). Samples were subsequently transported to the Institut Pasteur for flow cytometry and for isolation of peripheral blood mononuclear cells (PBMCs), plasma, and DNA.

### Peripheral blood mononuclear cell isolation

PBMCs were isolated using SepMate^TM^ tubes (STEMCELL technologies) according to the manufacturer’s instructions. Briefly, for each participant, two SepMate tubes containing 15 ml of Ficoll were used. Blood was diluted in Dulbecco’s Phosphate Buffered Saline (DPBS), layered onto Ficoll, and centrifuged at 1,000g for 20 min at room temperature without brake. The upper layer containing enriched mononuclear cells was transferred to 50ml-conical tubes, brought to 50 ml with DPBS, and centrifuged at 1,000g for 10 min at room temperature. The two cell suspensions from each participant were pooled in a single tube using 9,5 ml of cold DPBS, and cells were counted with a CASY automated cell counter. Cells were then centrifuged at 1,000g for 10 min at room temperature and resuspended in cold FBS containing 10% DMSO. The cell suspension was divided into three aliquots, placed in pre-cooled Mr. Frosty freezing container, transferred immediately to -80°C for at least 16 h, and subsequently transferred to liquid nitrogen (-200°C) for long-term storage.

### Viral stock production

To evaluate individual and population differences in the immune responses to viruses, we selected two respiratory RNA viruses of major public health importance, influenza A virus (IAV) and SARS-CoV-2. For IAV, we chose the H1N1 pdm09 virus (A/Paris/2507/2013), an isolate from the 2013-2014 epidemic season. For SARS-CoV-2, we chose the Omicron strain (Human SARS-CoV-2 hCoV-19/France/BRE-IPP34319/2022, Omicron, lineage BA.5.1).

Both strains were supplied by the National Reference Centre for Respiratory Viruses hosted by Institut Pasteur and headed by S. Van der Werf. IAV was provided in ready-to-use aliquots and stored at -80 °C. SARS-CoV-2 stock production was conducted using African green monkey kidney Vero E6 cells. Cells were maintained at 37 °C in 5% CO_2_ in Dulbecco’s Modified Eagle Medium (DMEM; Sigma-Aldrich) supplemented with 10% fetal bovine serum (FBS, Dutscher) and 1% penicillin-streptomycin (Gibco, Thermo Fisher Scientific).

Cells were plated at 80% confluence in 150-cm^2^ flasks and infected with SARS-CoV-2 at a multiplicity of infection (MOI) of 0.001 in DMEM with 0% FBS and 1% penicillin-streptomycin. After 1 h, the inoculum was removed and replaced with DMEM supplemented with 2% FBS and 1% penicillin-streptomycin, and cells were incubated for 3-4 days at 37 °C in 5% CO_2_. The cell culture supernatant was collected and centrifuged at 3,000 rpm for 10 min to remove cellular debris. The viral suspension was then concentrated by polyethylene glycol (PEG) precipitation (Sigma-Aldrich). Briefly, 1 L of the cell culture supernatant was incubated with 250 ml of 40% PEG solution (8% PEG final) overnight at 4 °C. The suspension was centrifuged at 10,000*g* for 30 min at 4 °C and the resulting pellet was resuspended in 100 ml of RPMI medium (Gibco, Thermo Fisher Scientific) supplemented with 10% heat-inactivated FBS (R10 medium) and viral aliquots were stored at -80 °C.

SARS-CoV-2 viral titers were determined using TCID50 assay: Vero E6 cells were plated in flat-bottom 96-well plate at 1.5×10^5^ cells/ml and incubated with 10-fold serial dilutions of the virus for 3 days at 37°C in 5% CO_2_. On day 3, cytopathic effects were assessed by microscopy, and viral titers were calculated using the Reed-Muench method.

### In vitro peripheral blood mononuclear cell stimulation

We performed single-cell RNA sequencing (scRNA-seq) of unstimulated, IAV-stimulated (A/Paris/2507/2013, MOI 0.5) and SARS-CoV-2-stimulated (hCoV-19/France/BRE-IPP34319/2022, MOI 0.5) PBMCs from 384 of the 415 V3 participants across 24 experimental runs, following a 6-hour stimulation period. We additionally generated cellular indexing of transcriptomes and epitopes by sequencing (CITE-seq) data for two runs (runs 20-21) to validate cell-type annotations. The 6-hour timepoint was selected based on prior time-course studies from our laboratory.^34^ To minimize confounding by experimental run, samples were allocated to ensure a balanced distribution of participant age and sex within each run (**Figure S1A**). Stimulation experiments were conducted in two batches: runs 1-11 were performed between May and July 2023, and runs 12-24 between January and April 2024.

For each run, cryopreserved PBMCs were thawed in a 37 °C water bath, transferred to 25 ml of warm R10 medium at 37 °C, and centrifuged at 300g for 10 min at room temperature. Cells were counted, resuspended at 2×10^6^ cells per ml in warm R10 in 25 cm^2^ flasks, and rested overnight at 37 °C. The following morning, PBMCs were washed and resuspended at a density of 2.2×10^6^ cells per ml in R10; 178 µl of a suspension containing 4×10^5^ cells from each sample was then plated in a 96-well untreated plate (Greiner Bio-One) for each of the three sets of stimulation conditions. We added 22 µl of either R10 (non-stimulated), SARS-CoV-2 or IAV stock (corresponding to 2 × 10^5^ focus-forming units diluted in R10) to the cells, so as to achieve a multiplicity of infection (MOI) of 0.5 and an optimal PBMC concentration of 2×10^6^ cells per ml. Cells were incubated at 37 °C for 6 h for all runs (runs 1 to 24), in a biosafety level 3 (BSL-3) facility at Institut Pasteur. Following stimulation, plates were centrifuged at 300g for 10 min, and supernatants were stored at -20 °C until use. All samples from the same run were resuspended in DPBS (Gibco), supplemented with 0.04% bovine serum albumin (BSA, Miltenyi Biotec), and multiplexed in four pools according to a pre-established study design.^34^ Cells from each pool were counted using the Cell Countess II automated cell counter (Thermo Fisher Scientific), and cell density was adjusted to 1,000 viable cells/µl in DPBS containing 0.04% BSA. This experimental procedure was also applied to six additional libraries generated from PBMCs of eight individuals included in the main experiment, under three conditions: unstimulated, stimulated with SARS-CoV-2 (early D614G strain, BetaCoV/France/GE1973/2020), or stimulated with IAV (H1N1/PR/8/1934).

### scRNA-seq library preparation

We generated scRNA-seq cDNA libraries in duplicate with Chromium Single Cell 3′ Library and Gel Bead Kits (v.3.1), loading ∼20,000 cells on the Chromium Controller (10x Genomics) to reach a target of ∼10,000 cells per library. Library quality and concentration were assessed using the Agilent 2100 Bioanalyzer and a Qubit fluorometer (Thermo Fisher Scientific). The final products were processed for high-throughput sequencing on a NovaSeqX platform (Illumina) targeting 48,000 reads per cell on average (runs 1-11) or 51,000 reads per cell on average (runs 12-24). One library (L176) produced very low cDNA recovery after library preparation and was filtered out prior to sequencing.

### Cellular indexing of transcriptomes and epitopes by sequencing

To confirm the identity of our transcriptome-based, high-resolution cell-type classification, two experimental runs (runs 20 and 21) were used to perform cellular indexing of transcriptomes and epitopes by sequencing (CITE-seq), according to the manufacturer’s instructions (10x Genomics). PBMCs were washed, resuspended in chilled 1% BSA in DPBS and incubated with TruStain FcX blocking solution (BioLegend) for 10 min at 4°C. Cells were then stained with a cocktail of TotalSeq-B antibodies (BioLegend) for 30 minutes at 4°C in the dark. After staining, cells were washed three times. Cell density was then adjusted to 1,000 viable cells per µl in 1% BSA in DPBS. We generated scRNA-seq and cell protein libraries with the Chromium Single Cell 3′ Reagent Kit (v3.1), using the Feature Barcoding technology for Cell Surface Proteins (10x Genomics). In total, 19 cell surface proteins were captured: CD3, CD4, CD8, CD16, CD20, CD25, CD27, CD38, CD45RA, CD45RO, CD56 (NCAM), CD57, CD62L, CD69, CD103, CD137 (4-1BB), CD194 (CCR4), HLA-DR, and TIGIT (VSTM3).

### Supernatant cytokine assays

Supernatants from cell cultures were used to quantify IFNα, IFNβ and IFNγ protein concentrations using a SIMOA digital ELISA multiplex test developed as a Quanterix Homebrew according to the manufacturer’s instructions (https://portal.quanterix.com/). The SIMOA Pan-IFNα assay was developed with two autoantibodies specific for IFNα isolated and cloned (Evitria) from two patients with autoimmune polyglandular syndrome type 1.^110^ These antibodies were used for the quantification of all IFNα subtypes with a similar sensitivity. The 8H1 antibody was used as a capture antibody, while the 12H5 antibody was biotinylated (biotin/antibody ratio = 30:1) and used as the detector antibody. Recombinant IFNα17/αI (PBL Assay Science) was used as calibrator. For the IFNβ assay, the 710322-9 IgG1, kappa, mouse monoclonal antibody (PBL Assay Science) was used as a capture antibody, while the 710323-9 IgG1 kappa mouse monoclonal antibody was biotinylated (biotin/antibody ratio = 40:1) and used as the detector antibody. Recombinant IFNβ protein (PBL Assay Science) was used as a calibrator. For the IFNγ assay, the MD-1 antibody clone (BioLegend) was used as a capture antibody, while the MAB285 antibody clone (R&D Systems) was biotinylated (biotin/antibody ratio = 40:1) and used as the detector antibody. Recombinant IFNγ protein (PBL Assay Science) was used as a calibrator. For all three assays, capture antibodies were coated onto paramagnetic beads at a concentration of 0.3 mg ml^−1^, detection antibodies were used at 0.3 µg ml^−1^, and the SBG enzyme was used at 150 pM. The limits of detection, accounting for sample dilution, were 0.02 fg ml^−1^ for IFNα, 0.06 pg ml^−1^ for IFNβ, and 1.4 fg ml^−1^ for IFNγ.

### Spectral flow cytometry

Flow cytometry data were generated using an ID7000™ Spectral Cell Analyzer (Sony Biotechnology). Sample staining, handling, and acquisition followed the standardized protocol previously described,^111^ and the gating strategy for innate and adaptive immune cell subsets was applied as reported therein. Because the ID7000 does not perform volumetric cell counting, 50 µL of 123count eBeads™ Counting Beads (Invitrogen) were added to each well before acquisition, and absolute cell counts were calculated according to the manufacturer’s instructions. The data were analyzed manually using FlowJov.10 software. Cell counts and median fluorescence intensity (MFI) values were subsequently extracted using the R package CyFj11 (ref.^112^).

### Luminex-based serological data

Serum samples were tested for antibodies against a broad panel of common respiratory pathogens and pathogens targeted by routine vaccination using bead-based multiplex assays.^113^ A 43-plex assay included antigens from adenovirus, cytomegalovirus (CMV), Epstein-Barr virus, echovirus, coxsackievirus B3, hepatitis A virus, hepatitis B virus, hepatitis C virus, measles, mumps, rubella, norovirus, respiratory syncytial virus (RSV), rhinovirus, rotavirus, varicella-zoster virus, human papillomavirus, influenza A virus, human seasonal coronaviruses 229E, NL63, OC43, and HKU1, and SARS-CoV-2. Antigens were purchased from Native Antigen (Oxford, UK), ProSpec-Tany Techno Gene (Israel), or Ray Biotech (Georgia, US). Samples were assayed at a final dilution of 1:200. Plates were read on a Luminex IntelliFlex system, and median fluorescence intensities (MFIs) were converted into relative antibody units using a five-parameter logistic curve fitted to a standard curve included in each plate, thereby accounting for inter-assay variation. Resulting measurements were log-transformed to improve their approximation to a normal distribution. CMV serostatus was determined using a threshold derived from a Gaussian mixture model, as previously described.^113^

### Lifestyle variables and hormonal data

To assess the impact of lifestyle covariates on immune responses, we manually selected 12 variables from the V3 eCRF questionnaires,^43^ summarizing major aspects of participant lifestyle and social environment, while avoiding redundant variables and focusing on the most frequent environmental exposures. Selected variables included binary smoking status (active smokers vs non-smokers/ex-smokers); household and social environment (living alone, living with children, number of children, and living with pets); socioeconomic indicators (net salary, educational attainment, home ownership); physical activity (total hours of physical activity per week) and sleep duration (hours), and reproductive factors in women including menopausal status and contraceptive use (pills, intrauterine device, or other). We also included a composite ELO score previously developed to rank socioeconomic status among MI donors.^114^ Finally, we extracted 82 dietary variables, including 17 binary eating habits variables (e.g., lunch skipping, fast-food consumption) and 65 ordinal item-specific intake frequency variables, which were scaled and centered before computing the first two principal components using the *pca()* function from the *pcaMethods* R package (v1.86).^115^ Hormone measurements were obtained from Deltourbe *et al*.^83^, who quantified 17 hormones in the 415 Milieu Intérieur V3 participants^43^ included in this study.

### Whole-genome sequencing (WGS) and genetic demultiplexing

High-coverage (>30x) whole-genome sequencing (WGS) data from V1 individuals were processed as detailed in ref.^14^. Because WGS data were unavailable for 19 V3 individuals, genetic demultiplexing was performed using previously generated genotyping data.^15^ Prior to demultiplexing, quality control (QC) and imputation were performed following the sceQTL-Gen Consortium^116^ Snakemake pipeline, executed from a provided Singularity image. The workflow included: (1) updating variant coordinates to the hg38 reference genome (liftover), (2) filtering for high-quality variants and individuals, (3) phasing SNP genotypes using Eagle2,^117^ (4) imputing genotypes with Minimac4 using the 1000 Genomes^118^ hg38 reference panel, and (5) performing post-imputation processing to finalize the genotype dataset. The resulting vcf_4_demultiplex output file—containing phased and imputed genotypes restricted to exonic regions—was subsequently used to demultiplex individual cells from single-cell libraries.

### scRNA-seq data processing

Paired-end sequencing reads from each of the 191 scRNA-seq cDNA libraries were independently processed and aligned using Cell Ranger (version 7.22)^119^ to a custom concatenated reference comprising the human genome and transcriptome (10x Genomics GRCh38/hg38 Human Transcriptome Reference, 2024 Released; Ensembl v93), together with the genome sequences of SARS-CoV-2 (Omicron BA.5.1, hCoV-19/France/BRE-IPP34319/2022) and IAV (H1N1pdm09/A/Paris/2507/2013). We recovered a mean of 9,840 cell-containing droplets per library (**Figure S1B**). The proportion of reads mapping to intronic regions varied across and within experimental batches (**Figure S1C**) and was thus included as a covariate in all downstream models to mitigate technical variation. Each droplet was assigned to its donor of origin using Demuxlet (v0.1),^120^ based on genotyping data available for each participant.

Singlet and doublet assignments were compared with those obtained using Freemuxlet (v0.1),^120^ showing good concordance between the two approaches (**Figure S1D**). Feature-barcode matrices for droplets classified as singlets by Demuxlet in each scRNA-seq library were imported into AnnData objects. Low-quality or dying cells were removed using hard thresholds based on total unique molecular identifier (UMI) counts (<1,500 UMIs), number of detected features (<500), mitochondrial transcript content (>20%), and hemoglobin transcript content (>10%) (**Figure S1E**). Cells classified by Demuxlet as doublets (10% of cells; hereafter referred to as genetic doublets) were also excluded. We further used Scrublet^121^ to identify cryptic doublets, corresponding to multiple cells from the same individual captured within a single droplet and therefore not detectable by genotype-based demultiplexing. This secondary filter removed 3% of the QC-passed cells that had not been flagged as genetic doublet (52,873 barcodes), of which 65% (34,690) were also flagged by DoubletDetection,^122^ an independent doublet detection method used with default settings (**Figure S1F**). Eight participant samples identified as contaminated during the 6-hour stimulation period, all originating from a single experimental run, were excluded from further analysis. Library 146 was also excluded because of an exceptionally high doublet rate and poor overall sequencing quality (**Figure S1D**). Two additional participant samples were excluded because of aberrant cellular composition, with B cells representing >95% of recovered cells, an anomalous distribution independently confirmed by flow cytometry profiling.

Raw UMI counts were log-normalized using a unit pseudo count and library size factors (i.e., the number of UMIs associated with each barcode) obtained from the `computeSumFactors` function implemented in *scranPY*.^123^ AnnData objects from all 191 libraries were then concatenated into a single object for downstream analysis. For CITE-seq data, raw counts were normalized using a centered log-ratio (CLR) transformation implemented in MOUN.^124^ The same processing described in this section was performed on the additional six scRNA-seq libraries prepared from cells stimulated with different strains of SARS-CoV-2 (D614G) and IAV (PR8).

### Highly variable gene selection

Highly variable genes were identified from raw counts using binomial deviance, as implemented in the R package *scry*,^125^ to obtain per-gene binomial deviance values. A bimodal distribution was then fitted to the gene-level log_10_(binomial deviance) values using `scipy.optimize.curve_fit`, and their distribution was modeled as the sum of two Gaussian components:

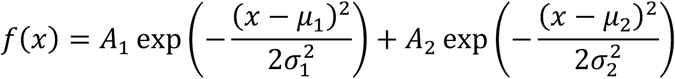

where *μ*_i_, *σ*_i_, and *A*_i_denote the mean, standard deviation, and amplitude of each Gaussian component, respectively. After fitting, the second (rightmost) Gaussian component was used to characterize genes with the largest binomial deviance values. Genes were classified as non-variable and excluded if their log₁₀(binomial deviance + 1) was below the 5^th^ percentile threshold of this component:

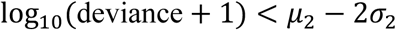

Remaining genes were considered as highly variable. This procedure identified 12,456 highly variable genes (**Figure S1G**). As an independent assessment of gene-level variability, we calculated the mean and variance of log-transformed counts for each gene and decomposed the variance into biological and technical components using the `fitTrendPoisson` and `modelGeneVarByPoisson` functions from *scran*.^126^ This approach assumes Poisson-distributed technical noise and simulates such data to derive the expected mean–variance relationship in the absence of biological variation, with variance exceeding this expectation attributed to biological variation. `modelGeneVarByPoisson` was applied separately to each sequencing library, and variance estimates were combined across libraries using `combineVar`. Genes identified as highly variable by binomial deviance showed increased mean expression and biological variance (**Figure S1H**).

### Dimensionality reduction and batch correction

We processed the data using the Self-Assembling Manifolds (*SAM*),^127^ an iterative unsupervised method for feature selection and manifold reconstruction that improves dimensionality reduction. *SAM* was run with `k=100`, `weight_PCs=False`, and `preprocessing=’StandardScaler’`, using the recommended settings for large datasets. SAM generated gene weights, principal component (PC) embeddings, a nearest-neighbor graph, and two-dimensional UMAP projections for visualization. Harmony^128^ was applied to the SAM-derived PCs to reduce variation associated with experimental batch (batches 1 and 2) and stimulation condition. Leiden clustering was then performed on the Harmony-corrected representation to identify cell populations while minimizing clustering driven by experimental condition (**Figure S2A**). Following this correction, UMAP visualization showed that cells primarily grouped according to cell identity rather than stimulation condition (**Figure S1I**). For the UMAP visualization shown in **Figure 1B**, the same computational workflow was repeated with experimental batch, but not stimulation condition, included as a Harmony covariate, thereby retaining stimulation-associated transcriptional variation in the embedding.

### Cell type annotation

Cell types were annotated using an iterative, top-down clustering strategy integrating canonical marker-gene expression, CITE-seq surface-protein markers, and predictions from four independent CellTypist models.^129^ These included two built-in CellTypist PBMC models (`Healthy_COVID19_PBMC.pkl` and `Adult_COVID19_PBMC.pkl`) and two custom-trained models. The first was trained on scRNA-seq data from an independent population cohort,^34^ comprising PBMCs stimulated for 6h with SARS-CoV-2 or IAV encompassing 21 cell types and the top 12,000 highly variable genes. The second was derived from the Immune Health Atlas,^28^ downloaded from the Allen Institute for Immunology (https://apps.allenimmunology.org/aifi/resources/imm-health-atlas/labeling/), and comprised three levels of annotation resolution: AIFI_L1 (9 broad cell classes), AIFI_L2 (29 intermediate cell classes), and AIFI_L3 (71 high-resolution cell classes). All CellTypist models were applied at the single-cell level.

Cells were first assigned to three broad meta-clusters — myeloid, B lymphoid, and T/NK lymphoid — based on transcriptional profiles from unsupervised Leiden clusters, followed by annotation using canonical lineage-marker expression (e.g., *CD3E*, *CD14*, *FCGR3A*, *MS4A1*, *BANK1*, *NKG7*, *KLRD1*, *CD34*, *CD20*, *CD3*, *CD4*, *CD8*, *HLA-DRA*; **Figure S2B**), supported by CITE-seq data where available. Within each meta-cluster, highly variable gene selection and PC analyses were repeated, Harmony was applied to reduce variation associated with experimental batch and stimulation condition, and a neighborhood graph was constructed for Leiden sub-clustering. Marker genes for each cluster were identified using `scanpy.tl.rank_genes_groups` with default parameters. Cluster identities were assigned based on concordance across the four CellTypist models and expression of canonical markers within each unsupervised cluster. As a general criterion, a label was considered supported when at least two CellTypist models showed concordant majority predictions for a given cluster and the predicted identity was consistent with its marker-gene expression. Confidently annotated clusters were removed from subsequent iterations, and the remaining unannotated cells were iteratively processed and reclustered to resolve less abundant or closely related populations. This iterative procedure was continued until the remaining clusters could not be assigned a stable identity based on concordant CellTypist predictions and canonical marker expression. For example, within the B-cell meta-cluster, two clusters (0 and 1) were consistently annotated as naive B cells based on predictions from Aquino *et al*.,^34^ the Human Immune Health Atlas L2 model, and the built-in CellTypist PBMC model (**Figure S2C**), together with expression of canonical naive B-cell markers, including *IGHD*, *TCL1A*, *FOXP1*, *PDE4D*, and *IGHM* (**Figure S2D**). Higher resolution annotation using the Human Immune Health Atlas L3 model classified 99.5% of cells in cluster 0 as ISG+ naive B cells, supporting the notion that this cluster represents an interferon-stimulated naive B-cell state within the naive B-cell compartment.

Annotations were further refined within each meta-cluster using subset-specific CellTypist models trained on matched immune-cell populations from the cell atlas of Terekhova *et al*.^29^. These models were applied selectively within the myeloid and B-cell meta-clusters to distinguish closely related populations that could not be robustly resolved using the global reference models alone. For example, a B cell-specific model comprising nine B-cell subtypes supported the identification of a CD5⁺ B cell population: 94% of cells in one Leiden cluster were predicted as CD5⁺ B cells (**Figure S2E**), consistent with expression of markers including *APOD, LEF1, CD5, ABCA9, ABCA6*, and *CTLA4* (**Figure S2F**). Within the T/NK meta-cluster, one population remained ambiguous after this procedure. To resolve this population, an additional CellTypist model was trained on the confidently annotated T/NK cells from the present dataset and used to transfer labels to the remaining unannotated cells. Finally, after completion of the annotation procedure, a CellTypist logistic-regression model was trained on the entire dataset using all genes and cells and 42 final fine-grained cell-type labels (`use_SGD = False`). This final model was exported and made available for label transfer in external datasets, and was used to transfer labels to the additional 6 libraries stimulated with SARS-COV-2 (D614G) and IAV (PR8).

### Compositional analysis

Changes in cell-type composition were analyzed using scCODA^69^. Cell counts were aggregated per sample and per sample-condition pair. Two models were fitted:

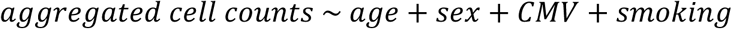

to assess associations with host demographic and biological covariates, and

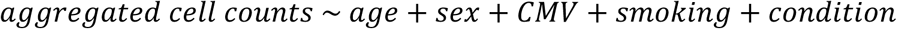

to additionally assess the effect of stimulation condition. The reference cell type was set to automatic selection, allowing scCODA to designate as reference the cell population exhibiting the most stable relative abundance across samples. Parameter inference was performed using No-U-Turn Hamiltonian Monte Carlo sampling via the `run_nuts()` function. Age was treated as a continuous covariate and min-max normalized prior to model fitting, as recommended in the scCODA framework.^69^ Effects were considered credible at an FDR=5%.

For visualization of effect sizes in **Figure S3**, complementary linear models were fitted to log-normalized cell counts using the same covariates. Associations between cell-type abundance and 17 measured hormones were further assessed using linear models including age, sex, CMV serostatus, smoking status, the hormone of interest, and a technical batch covariate for hormone measurements. An FDR < 0.05 was used as the threshold for significance.

### Pseudobulk aggregation

Pseudobulk profiles were generated using the `decoupler.pp.pseudobulk()` function from the decoupleR Python package.^130^ Raw counts were summed across cells to generate one pseudobulk profile for each donor-cell type-stimulation condition combination. For both gene-expression counts generated by Cell Ranger^119^ and 3′ UTR isoform-expression counts generated by scUTRquant^131^ (see below), pseudobulk profiles were retained only for donor-cell type-condition combinations containing at least five cells.

### Differential gene expression analyses

Differential gene expression analysis was performed using the pyDESeq2 (v.0.5.4)^132,133^ in Python (v.3.11.4) and was restricted to the predefined set of highly variable genes. Genes with a mean log(CPM + 1) < 1 within a given cell type across conditions were excluded from testing in that cell type. Raw pseudobulk counts were used as input to pyDESeq2. Pseudobulk profiles comprising fewer than five cells were excluded, as described above, and cell types represented by fewer than 30 participants were not analyzed.

The following design formulas and contrasts of interest were used for the different analyses. To identify transcriptional effects of viral stimulation, gene expression was modeled jointly across all three conditions within each cell type using the design:

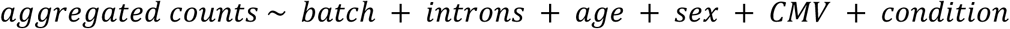

Contrasts of interest were SARS-CoV-2 versus non-stimulated, IAV versus non-stimulated, and IAV versus SARS-CoV-2. Here, `batch` denotes the experimental batch, and `introns` denotes the proportion of reads mapping to intronic regions for each library and was included as a covariate to account for library-level variation in intronic read content. Age was modeled as a continuous variable in years, whereas sex and CMV serostatus were modeled as categorical variables.

To assess the impact of pre-existing antiviral serology on gene expression, an initial discovery analysis was performed separately within each cell type and stimulation condition using the design:

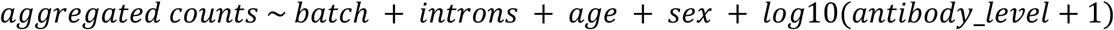

The coefficient `log10(antibody_level+1)` was used as a contrast of interest. For SARS-CoV-2 stimulated samples, the independent contributions of anti-Spike and anti-NP levels were subsequently assessed in a model including both serological measurements simultaneously:

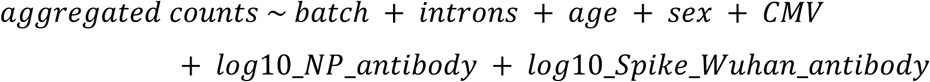

For antibodies displaying weak but significant effects in the initial discovery analysis, a secondary analysis was performed adding CMV serostatus as a covariate, as well as anti-NP and anti-Spike antibody titers for SARS-CoV-2-stimulated samples, and IAV (anti-HA) antibody titers for IAV-stimulated samples, to exclude antibody cross-reactivity.

To assess the effects of age and sex on gene expression, models were fitted independently within each cell type and condition using:

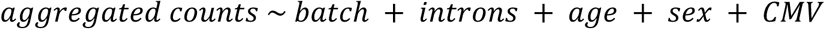

with contrasts of interest: the continuous age coefficient, the sex coefficient (male versus female), and the CMV serostatus coefficient (seropositive versus seronegative). For SARS-CoV-2-stimulated samples, anti-NP and anti-Spike antibody titers were additionally included as covariates, whereas IAV antibody titers were included for IAV-stimulated samples.

To test whether age effects differed between stimulation conditions, expression in both IAV- and SARS-CoV-2-stimulated samples was modeled jointly using an age-by-condition interaction:

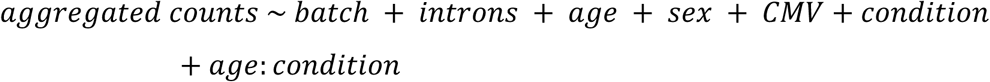

Similarly, sex-by-conditions interactions were tested using:

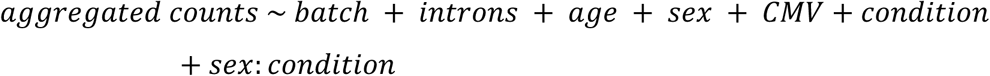

Age-by-sex interactions were tested independently within each cell type and condition by adding an age:sex interaction term to the corresponding condition-specific model.

Associations of hormonal measurements (H) and environmental variables (E) with gene expression were assessed separately for each measured covariate using the design:

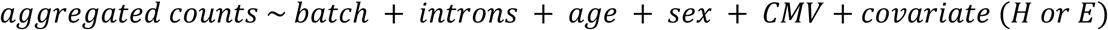

Again, For SARS-CoV-2-stimulated samples, anti-NP and anti-Spike antibody titers were additionally included as covariates, whereas IAV antibody titers were included for IAV-stimulated samples. Across analyses, genes were considered differentially expressed at a false discovery rate (FDR) < 0.05 together with an analysis-specific minimum effect-size threshold. Absolute log_2_ fold-change (LFC) thresholds were > 0.3 for stimulation effects, > 0.2 for sex and CMV effects, and > 0.005 per year for age effects, corresponding to a |LFC| > 0.1 over 20 years. For age, sex, and CMV, these effect-size thresholds were determined empirically as the 95th percentile of the absolute fold-change distribution among non-significant genes (*P* > 0.5), thereby restricting reported associations to effects exceeding the empirical background distribution.

### Gene set enrichment analysis

Genes were ranked according to the Wald statistic obtained from pyDESeq2^132^ differential expression analyses. Pre-ranked gene set enrichment analysis was performed using the FGSEA R package (v.1.18)^134^ against the Hallmark, Reactome, and Gene Ontology (GO) gene-set collections. Pathways with a Benjamini-Hochberg-adjusted *P* value < 0.05 were considered significantly enriched.

### Pathway score computation

Pathway scores were computed for three gene sets from the MSigDB Hallmark collection^135^ (interferon-alpha response, inflammatory response, and TNF-α signaling via NF-κB). Scores were computed from log(CPM + 1) normalized expression profiles independently within each cell type-condition combination, following the control-gene subtraction framework implemented in `scanpy.tl.score_genes`.^136^ In this framework, pathway scores are calculated as the mean expression of genes in the target gene set minus the mean expression of a matched control gene set, sampled from comparable expression-level bins. To account for experimental batch effects before score calculation, a per-gene batch correction was performed within each cell type-condition subset. For each gene in both the target and control sets, a linear mixed-effects model was fitted with age, sex, and relevant serological covariates as fixed effects and experimental run as a random intercept:

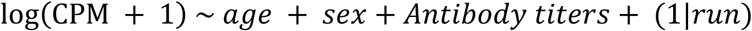

Models were fitted by restricted maximum likelihood. The estimated run-specific random intercept was then subtracted from each expression value for the corresponding gene to obtain batch-corrected expression values. Genes for which the mixed model failed to converge were retained without correction. Pathway scores were then computed from the corrected expression matrices.

### 3’ UTR isoform quantification

3′ UTR isoform quantification was performed using scUTRquant,^131^ executed in Singularity mode. For each library, Cell Ranger BAM files were used as input together with the prebuilt hg38 UTROME GTFs annotation and *kallisto* index. scUTRquant generated an AnnData (`.h5ad`) object containing approximately 49,000 features per library. AnnData objects from all libraries were concatenated using SCANPY (v.12),^136^ and raw isoform counts were aggregated into pseudobulk profiles by individual, cell type, and condition as described above. For each gene with more than one detected 3′ UTR isoform, relative 3′ UTR usage was summarized within each pseudobulk sample using the weighted UTR index (WUI), following Fansler *et al*.^131^ Isoforms were ordered from shortest to longest and assigned evenly spaced weights between 0 and 1 (e.g., 0, 1 for genes with two isoforms; 0, 0.5, 1 for three isoforms, and so forth). A WUI of 1 indicates exclusive usage of the longest annotated isoform among the isoforms considered.

To assess stimulation-associated changes in 3′ UTR usage (IAV-stimulated vs. non-stimulated and SARS-CoV-2-stimulated vs. non-stimulated), linear models were fitted to WUI values within each cell type :

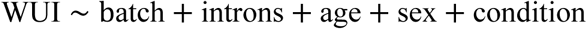

Multiple testing was corrected using the Benjamini–Hochberg (BH) method, and genes were considered significant at FDR < 0.05 and |beta| > 0.05.

Additionally, within each cell type and condition, we performed modeling to detect the effects of age and sex on 3’ UTR usage:

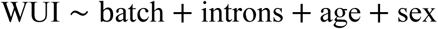

### Nonlinear age effects

Nonlinear effects of age on gene expression were assessed using DESeq2_1.32.0.^133^ Age was modeled using natural cubic splines with three degrees of freedom (`df = 3`), implemented with the R package `splines`. To test for significant nonlinear age-associated expression patterns against a standard linear model, a likelihood ratio test (LRT) was performed comparing the full spline model within each cell type and stimulation condition:

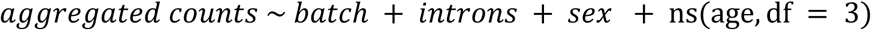

with the reduced linear model:

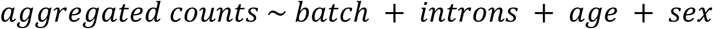

In parallel, to explicitly test for accelerating or decelerating quadratic age-associated trends while adjusting for linear age, a second age-associated model was specified including a second-order polynomial age term (age^2):

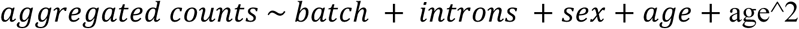

### Comparison of age and sex effects across cell type and stimulation conditions

To assess cell type sharing and specificity of age-associated transcriptional effects, we applied multivariate adaptive shrinkage (mash)^137^ to per-cell-type and condition effect sizes and standard errors from PyDESeq2.^132^ Because donors contributed measurements across all cell types and conditions, we estimated and corrected for the resulting donor-level sample correlation prior to model fitting. Data-driven covariance matrices, capturing sparse (FLASH) and broad (PCA) patterns of effect sharing among genes with a significant age effect in at least one cell type (*P* < 0.001), were combined with canonical covariance matrices and used to fit the mash mixture model; posterior effect sizes and local false sign rates (lfsr) were then computed for all genes. Age effects were considered significant at lfsr < 0.05.

In addition, to quantify variation in the amplitude of age and sex effects across stimulation, we compared gene-level effects of age and sex (log_2_ fold changes) pairwise across stimulation conditions (IAV versus mock, SARS-CoV-2 versus mock, and IAV versus SARS-CoV-2).

Weighted Deming regression was used to estimate the slope while accounting for uncertainty in both conditions, with inverse-variance weighting based on the corresponding LFC standard errors. Analyses were restricted to genes significant in at least one condition and included cell types with at least 30 significant genes. For each cell type and comparison, a single regression slope was obtained. 95% confidence intervals were estimated from 500 bootstrap resamples.

### GWAS summary statistics dataset

We retrieved GWAS summary statistics from three large databases and consortia including data of infectious, inflammatory and autoimmune diseases: the GWAS Catalog,^138^ the COVID-19 Host Genetics Initiative,^92^ and the 23andMe research program.^139^ From GWAS Catalog v1.0.2 (accessed on December 21, 2022), we retrieved summary statistics of all GWASs whose accession number was associated with an Experimental Factor Ontology (EFO) term linked to one of the three following categories: ‘infectious disease’ EFO (EFO_0005741), ‘autoimmune disease’ EFO (EFO_0005140) or ‘immune system disease’ EFO (EFO_0000540). For all GWASs, we further obtained associated sample sizes (if available, number of cases and controls), genetic ancestry of the participants (when available), variant IDs, genetic position of the variants as well as their effect and non-effect alleles, and beta, standard error and *P*-value estimations. We used the harmonized information of GWAS Catalog (indicated by a prefix ‘hm_’ in the provided files), meaning that all genomic position data was reported against the same and latest genome build (here, everything is reported on hg38 coordinates). We also accessed the Covid19 Host Genetics Initiative databases and downloaded summary statistics for the A2 (critically ill vs general population), B2 (hospitalized vs general population) and C2 (infected vs general population) GWASs conducted on individuals of European ancestry from release 7 (January 27, 2023).^92^ Same annotations as for GWAS catalog were kept for downstream analyses. Finally, we requested access to the summary statistics of all 23 infectious GWASs conducted by 23andMe.^139^ Coordinates of 4,433,684 variants were lifted over to hg38 reference human genome to harmonize analyses with the rest of accessed studies. To minimize errors and facilitate evolutionary analyses, only GWAS studies based on unrelated individuals, including more than 100,000 variants and for which at least 90% of participants were of European ancestry were kept for downstream analyses.

For all studies, only autosomal variants were used for downstream analyses, since in many cases, summary statistics on the sex chromosomes were not available. We applied Gaussian summary statistics imputation (ImpG) as implemented by the FIZI v0.7.2 python package (https://github.com/bogdanlab/fizi).^140^ *Z*-scores of unobserved variants were imputed using the 1,000 Genomes phase 3 reference panel.^141^ We performed imputation only when at least 30% of SNPs were observed for imputation at a given genomic region.

### Single cell disease risk score (scDRS) analysis

To compute disease relevance scores, we used scDRS v1.0.4,^85^ a method that links transcriptomic profiles of individual cells in single-cell RNA-seq data to diseases and complex traits based on GWAS summary statistics. In scDRS, disease relevance scores quantify the extent to which a cellular state expresses genes associated with a given disease or trait beyond expression expected from matched control gene sets. scDRS requires two inputs: (i) transcriptomic profiles of each cellular state, and (ii) gene sets derived from the GWAS summary statistics. Pseudobulk transcriptomic profiles obtained from the decoupleR Python package^130^ were used to characterize donor-specific cellular states as described above. For gene sets, we used a collection of 100 gene associated with disease (n=69) or biomarker traits (n=31) kindly shared by Henry *et al*.,^142^ which we complemented with gene sets obtained by applying MAGMA v1.10^143^ to the 99 infectious, inflammatory and autoimmune GWAS described above.

We first ran MAGMA with the `--annotate` command to map SNPs to genes and performed gene-level analysis on the SNP *P*-values with `--pval`, standardizing gene names and converting the output to TSV format. Resulting files served as input for the scDRS `munge-gs` command (using default parameters) to produce gene set files. We then ran the scDRS `compute-score` command for each transcriptomic profile and per-trait gene set to calculate individual-level disease scores for each cell type and condition, followed by `compute-downstream` to obtain per cell type-condition level statistics, yielding a scDRS *Z*-score and Monte Carlo *P*-value per cell type and condition for each trait.

For each cell type and condition, the impact of age and sex on scDRS scores was then assessed across all traits with a marginal enrichment (Monte Carlo *P* < 0.05) by applying an inverse normal rank transform to scDRS scores and running linear models of the form:

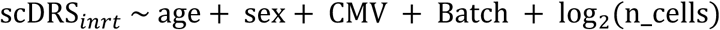

age×sex interactions were further tested with linear models of the form:

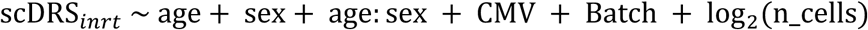

For each analysis, cell type, and condition, multiple testing correction was performed across all traits on *Z*-scores-derived *P*-values.

### X chromosome genotyping

To account for specificities of X chromosome, ploidy-aware variant calling was performed from WGS data. After initial variant calling as described in ref.^14^, X chromosome variants were extracted separately for male and female individuals and processed independently.

Pseudo autosomal regions (PAR) and complex regions were excluded from the male and female files based on the genomic feature coordinates of the SexChrLab/SexChrCoordinates resource (hg19; https://github.com/SexChrLab/SexChrCoordinates/tree/main/hg19). Non-PAR X chromosome genotypes were set to missing for FORMAT/DP < 8 or FORMAT/GQ < 20 in females and for FORMAT/DP < 4 or FORMAT/GQ < 20 in males using BCFtools v1.11. Deviation from Hardy-Weinberg equilibrium was assessed with VCFtools v0.1.16, and variants with P < 1 × 10⁻⁷ were excluded, as were variants with missingness above 5%, multiallelic variants and indels. After merging the female and male files, non-PAR variants were phased with SHAPEIT5 v5.1.1 (ref.^144^), with males specified as haploid, and using the Haplotype Reference Consortium panel (64,976 haplotypes)^145^ as the reference (--mcmc-iterations 10b,1p,1b,1p,1b,1p,1b,1p,10m --pbwt-depth 8 --sequencing). PAR1 and PAR2 were processed separately, following the same steps in females only (diploid). Phased genotypes were finally lifted over from hg19 to hg38 with the liftover plugin of BCFtools v1.22.1.

### X chromosome inactivation analyses

X chromosome inactivation (XCI) skewing was quantified for all female donors using a custom scLinaX (v0.1.1)^48^ pipeline adapted for the present study. BAM files were pre-filtered to retain reads mapping exclusively to chromosome X, and technical replicates from the same donor and stimulation condition were merged after coordinate sorting with samtools (v1.21)^146^ to increase coverage. Allele-specific read counts were then generated at the single-cell resolution using cellsnp-lite (v1.2.3, htslib 1.21). For each donor, heterozygous sites were extracted from the WGS data VCF file using bcftools (v1.21)^146^ and cellsnp-lite was run in mode 1a, piling up reads from each cell at heterozygous sites identified from the WGS data with parameters `--chrom=X --minMAPQ 20`, `--UMItag UB`, `--minMAF 0.00001` and `--minCOUNT 1` (i.e., no minimum allele frequency or read-count thresholds were imposed), using the hg38 reference genome (Cell Ranger v7; genome.fa). Per-sample allele counts were processed using a custom R script (RCODE_process_cellsnp.r, R v4.4.0) to produce long-format tables of reference, alternative, and other allele counts per SNP per cell. Allele frequency and functional annotation were assigned using ANNOVAR (2025-03-02 build)^147^ with the hg38 build, querying the refGene, ensGene, avsnp150, 1000 Genomes Phase 3 population-specific sites (EAS, SAS, EUR), and gnomAD v3.1.2 databases.^148^ Only variants overlapping genic regions were retained, including intronic, UTR5, UTR3, exonic, ncRNA_exonic, ncRNA_intronic, and splicing regions.

Cell metadata (cell type, condition, and donor) were integrated with the allele-specific expression (ASE) profiles as input to scLinaX (v0.1.1).^48^ The `run_scLinaX` function was applied to phase X chromosome SNPs and predict active X chromosome status from each cell. Parameters `SNP_DETECTION_DP, SNP_DETECTION_MAF,` and `QC_total_allele_THR` were set to 0 to disable filtering of SNP based on MAF or coverage, and improve the number of informative SNPs for downstream analyses. For each donor, cells with ambiguous active X chromosome (`Xa` field from `raw_exp_result` object, ∼0.1% of cells) were discarded, and allele-specific expression (ASE) was quantified among pools of cells sharing the same active X chromosome to infer the active and inactive X haplotypes sequences, assuming that in each pool the allele located on the active X chromosome (Xa) is always the most expressed, except at the *XIST* and *TSIX* loci where the allele on the inactive X chromosome (Xi) is the most expressed. Quality of X chromosome phasing was ensured by counting the total number of reads per cell coming from Xi and Xa, and cells expressing more reads from Xi than Xa were excluded (n=4570, ∼1.2% of all cells), leaving 362,302 cells across 187 donors for downstream analysis.

For each donor and gene, allele counts associated with Xi and Xa were aggregated either across lineages and conditions, or across all cells from the same condition to yield per-gene allelic ratios, defined as the percentage of reads transcribed from Xi. Allelic ratios estimated from less than <30 informative reads per donor, or quantifiable in less than 3 individuals were discarded. Genes were classified as PAR or non-PAR based on their genomic location, and non-PAR genes were subclassified as inactive, if their mean Xi expression ratio was <0.1 across individuals and conditions, or escaping otherwise.

Differences in baseline XCI escape levels between lineages were assessed for each escape status (PAR, non-PAR inactive, non-PAR escapees) using linear mixed models of the form:

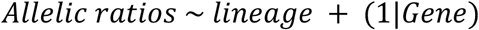

where *Allelic ratios* represent per-line expression ratios of each gene, and lineage is an indicator contrasting the target lineage to all other lineages and (1|Gene) is a random effect on gene. Per-donor XCI escape levels were evaluated by computing mean Xi expression ratio per donor and lineage across genes from each escape status, and correlation with age was evaluated using a standard linear model.

For each lineage and donor, XCI skewing was first estimated by selecting an arbitrary reference haplotype A and computing *XCI_skew_* = (*p_A_* – 0.5)^2^, where *p_A_* is the percentage of cells where the A haplotype is inactivated. To account for the finite number of cells N in which XCI is observed, we reasoned that if the A haplotype is inactivated with probability *p_A_*, the number of cells where A is inactive will follow a binomial distribution (N, *p*_A_), and the expected value of the naive estimator 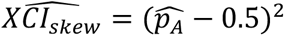 will be inflated by a binomial variance 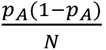. We thus corrected for each lineage (or cell type) the naïve estimator of *XCI_skew_* to an unbiased estimator of XCI skewing as follows:

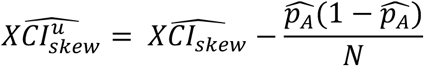

The resulting estimator 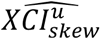 was then correlated with age using standard linear models. The impact of stimulation on Xi expression ratio was assessed using a binomial generalized linear mixed-effects model (GLMM) with a logit link of the form:

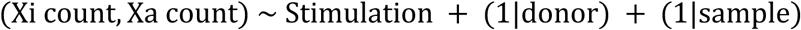

In this model, fitted with `glmer` from the lme4 R package setting `family=binomial`, the response is specified as the number of reads assigned to the inactive (Xi) versus active (Xa) X allele in each sample, so that the modeled quantity is the proportion of allele-specific reads mapping to the inactive X. Stimulation [stimulated vs. unstimulated] is included as a fixed effect, and random intercepts per donor and sample are included to account for the non-independence of observations from the same donor and accommodate overdispersion beyond the nominal binomial variance. Benjamini-Hochberg adjustment was applied across all genes and lineages. In addition, donor-wise comparisons of Xi expression ratio between non-stimulated and stimulated conditions were performed using Fisher’s exact test, correcting for multiple testing (Benjamini-Hochberg-adjustment) across all genes, lineages and donors.

Finally, Xi expression ratios from each escapee gene, lineage, and condition were rank-transformed to a Gaussian distribution (inverse-normal rank-transform) and correlated with rank-transformed lineage-level pathway scores for expression of Hallmark interferon-alpha response (MSigDB M5911) and Hallmark inflammatory response (MSigDB M5932), computed as described above. Correlation was assessed using standard linear models adjusting for age:

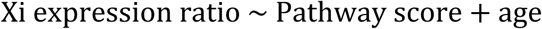

Benjamini-Hochberg adjustment was applied across XCI escape genes, lineages, and conditions.

### Mosaic loss of the Y chromosome

Mosaic loss of the Y chromosome (LoY) was assessed in male donors using both whole-genome sequencing (WGS) and single-cell RNA-sequencing data. For the WGS-based analysis, mean sequencing depth was calculated separately across callable regions of the autosomes (chromosomes 1-22), X-chromosome, and Y-chromosome using BEDtools and Picard CollectWgsMetrics.^149,150^ Specific regions of the X-chromosome were excluded from coverage calculations (chrX:1-2,699,520; chrX:87,015,838-93,805,574; and chrX:154,931,044-155,270,560). The estimated proportion of cells with LoY was derived from the mean Y-chromosome sequencing depth divided by one-half of the mean autosomal sequencing depth.

For the scRNA-seq analysis, LoY was assessed at the single-cell level using an approach adapted from previous studies.^52,53,151^ LoY status was based on the absence of expression of genes located within the male-specific region of the Y chromosome (MSY). To reduce false-positive LoY calls resulting from low transcript abundance or technical dropout, an additional quality-control step was applied using batch- and lineage-stratified thresholds for total UMI counts. Cells below the 5th percentile of total UMI counts within each lineage were excluded prior to LoY classification. Female cells were used as an internal negative control, with the 99^th^ percentile of MSY expression among female cells defining the empirical background-noise threshold. Male cells with no detectable MSY expression were classified as LoY. Male cells with residual MSY expression at or below the female-derived threshold were additionally classified as LoY only for donors in whom at least 3% of total cells showed complete absence of MSY expression. This criterion was motivated by the strong donor-level correlation between absolute zero-count cells and trace-expression MSY cells and was used to minimize false-positive LoY classification resulting from technical dropout. The same QC and LoY-classification procedures were applied to external scRNA-seq datasets, while retaining the cell-type annotations provided by the original studies.

Differential gene expression between LoY and non-LoY cells was assessed separately within cell types with sufficient numbers of LoY cells (Tregs, CD14^+^ and CD16^+^ monocytes, CD56^dim^ NK cells, and B naive cells) using MAST (v1.18.0, R 4.1.0).^152^ Pseudo-autosomal region (PAR) and non-PAR Y-chromosome genes were excluded prior to computing the scaled and centered cellular detection rate (CDR, corresponding to the percentage of genes detected in each cell), which was included as a covariate in the model. Genes detected in <20% of cells were excluded, and donors with fewer than a pre-defined, cell-type-specific minimum number of LoY cells (range 0-10) were also excluded to ensure sufficient within-donor representation of LoY cells.

For each retained gene, differential expression was modeled per cell type using zlm()to fit a two-part hurdle mixed model, which simultaneously tests effects on gene detection (logistic component) and gene expression levels (gaussian component):

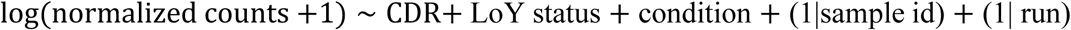

The model therefore estimated the association between LoY status and gene expression while accounting for cellular detection rate and stimulation condition, with donor and experimental run included as random effects. Significance of the LoY term was assessed using a likelihood-ratio test on the hurdle components (discrete + continuous). Effect sizes (log_2_FC), Wald *z*-statistics, and 95% confidence intervals were obtained from the continuous (log_2_FC) component, with standard errors calculated as log_2_FC/*z*. *P*-values were adjusted separately within each cell type using the Benjamini-Hochberg procedure, and genes with an adjusted *P*-value < 0.05 and |log_2_FC| > 0.1 were considered differentially expressed.

### MolQTL mapping and fine-mapping

For eQTL mapping, we used WGS data, where we considered genetic variants with MAF > 5% and tested variants located within 200 kb of each gene using MatrixEQTL (v.2.3),^153^ obtaining estimates of allelic effect sizes and their standard errors. Analyses were performed separately for each immune lineage, cell type and stimulation condition, using rank-transformed logCPM gene expression values. Models were adjusted for age, sex, cell composition within each lineage, sequencing batch, percentage of reads mapping to intronic regions, and a data-driven number of PCs to account for additional sources of unwanted variation. For each lineage, cell type and condition, PCs were estimated using the PCAForQTL R package (v.0.1.0)^154^ with `method=‛two-steps’`, specifying the other model covariates as known confounders through the `mod` argument. The number of PCs included in each analysis was determined using the `runElbow()` function.

For each gene, lineage, cell type, and stimulation condition, *Z*-scores were calculated for each tested variant as the estimated allelic effect divided by its standard error. Fine-mapping of eQTLs was then performed using SuSiE (v.0.11.42),^155^ using the `susie_rss()` function from the susieR R package and allowing up to 10 independent association signals per gene. For each eQTL identified by SuSiE, the index SNP was defined as the variant with the highest posterior inclusion probability (PIP). For each eQTL, the 95% credible set was defined as the smallest set of SNPs *S* that contains the causal variant with a probability > 0.95. Only signals where the credible set had a purity >0.8 were retained for downstream analyses. For each cell type and stimulation condition, SuSiE signals were ranked by decreasing log bayes factor (LBF) and an empirical permutation-based procedure was used to define the genome-wide number of significant eQTLs (eQTL × gene combinations) expected under the null hypothesis for different LBF thresholds. Specifically, genotype labels were randomly permuted among individuals, and the complete eQTL-mapping procedure was repeated. For each candidate LBF threshold *T*, the numbers of eQTLs identified in the observed and permuted data were compared. The significance threshold was defined as the lowest LBF threshold for which the number of eQTLs detected in the permuted data (false positives) was < 5% of that observed in the unpermuted data (false positives + true positives).

Response eQTLs (reQTLs) and isoform QTLs (isoQTLs) were mapped using the same procedure as for the mapping of eQTLs, replacing gene expression with either rank-transformed log_2_-fold changes between stimulated and non-stimulated condition (for reQTLs), or weighted UTR index per gene (WUI, for isoQTLs). PCs of gene expression included in the model were computed directly from the log_2_-fold change matrix for reQTL and from the WUI matrix for isoQTLs.

### Aggregation of molQTLs across cell types and stimulation conditions

Fine-mapped credible sets (CSs) for the same gene may represent the same underlying association signal while containing different index variants across cellular contexts (cell type × stimulation condition) or molecular phenotypes (gene expression, transcriptional response, and isoform usage). We therefore aggregated CSs across contexts and molecular phenotypes to identify a minimal set of independent signals per gene and assign a representative variant to each signal. For each gene *g*, we collected all significant CSs across cellular contexts and molecular phenotypes. Each CS was defined by its context, molecular phenotype, constituent variants, and variant-specific posterior inclusion probabilities (PIPs). We constructed an undirected graph *G_g_* = (*V_g_*, *E_g_*) in which each node represented one CS. Two nodes were connected by an edge if and only if they originated from different contexts (cell type, stimulation condition and molecular phenotypes) and their CS SNP sets shared at least 50% of the variants in the smaller CS. Thus, two CSs *C_i_* and *C_j_* were considered overlapping when:

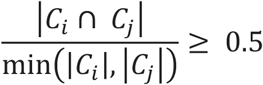

where *C_i_* and *C_j_* denote the sets of SNPs contained in credible sets *i* and *j*, respectively.

Connected components of *G_g_* were then treated as independent fine-mapped signals, defining a set of K signals per gene *g*

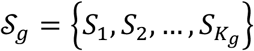

where each *S_k_* represents a group of overlapping CSs that are considered to correspond to the same underlying signal. For each signal *S_k_*, we selected a representative index SNP based on the PIP values across the constituent CSs and SNPs assigned to that signal. For every candidate SNP *s* present in at least one CS in *S_k_*, an aggregated PIP score was calculated as:

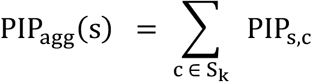

where PIP_s,c_ is the posterior inclusion probability of SNP *s* in credible set *c*. The SNP with the largest aggregated PIP was selected as the representative index SNP 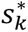 for signal *S_k_*:

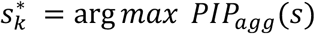

To ensure robustness, when the top-PIP SNP 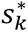 was absent from more than half of CSs (context × molecular phenotype) associated with a target signal, we selected the index SNP based on context sharing. Because the causal variant is expected to be represented consistently across at least 95% of CSs within a signal, we defined the minimum required sharing number *k*^∗^ using a binomial criterion:

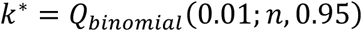

where *n* is the number of CSs in *S*_k_, and *Q_binomial_* (0.01; *n*, 0.95) is the 1^st^ percentile of a Binomial(*n*, 0.95) distribution. If the fraction of CSs containing 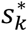 fell below 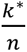, the SNP present in the greatest number of CSs was selected as the index SNP instead, with ties broken by PIP_agg_. For signals comprising fewer than three CSs (*n* < 3), 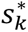 was retained directly without applying the binomial criterion.

### Overlap of molQTLs with regulatory features

To characterize the genomic architecture of molQTLs, we first extracted gene coordinates from Gencode (v44)^156^ and computed for each SNP-gene pair a normalized position relative to the gene boundaries as:

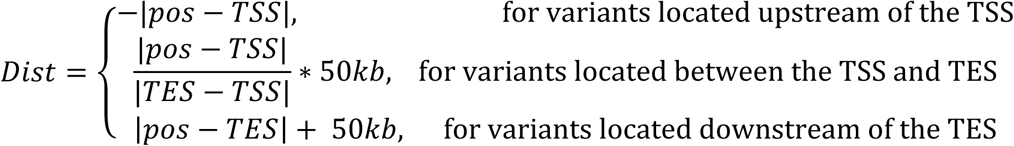

where *pos* is the SNP position, and TSS and TES denote the positions of the transcription start and end sites of the gene, respectively. By construction, this distance is negative for upstream variants, ranges from 0 to 50 kb for variants within the gene body, and exceeds 50 kb for downstream variants.

To distinguish alternative promoter and terminator usage, we extracted transcript-level annotations from the same GTF file. SNPs were classified as proximal to the reference TSS/TES if located within 1 kb of the TSS or TES of the first registered transcript for that gene (ENST…-201); as near a secondary TSS/TES if located >1 kb from the reference TSS/TES but within 1 kb of an alternative TSS or TES of the same gene; and as outside TSS/TES regions otherwise.

To annotate molQTLs with chromatin states, we downloaded full-stack ChromHMM annotations^157^ from https://github.com/ernstlab/full_stack_ChromHMM_annotations and intersected SNP coordinates with state calls using findOverlaps from the GenomicRanges R package.^158^

Enrichment of molQTLs in specific genomic regions was assessed using a Fisher exact test, comparing the proportion of molQTL index SNP overlapping each feature against the proportion of SNPs that overlap the same genomic feature among all genome-wide SNPs with MAF>5% and located <200kb from an expressed gene. To identify specific features of reQTLs and isoQTLs, enrichment analyses were repeated using index SNPs of baseline eQTLs as background.

### Enrichment of molQTLs in GWAS loci

To assess the enrichment of molQTLs in GWAS loci, we downloaded fine-mapped GWAS credible sets from the Open Targets Platform^159^ (release 25.03, URL:https://ftp.ebi.ac.uk/pub/databases/opentargets/platform/25.03/output/credible_set/). CSs were extracted using the `read_parquet` function of the arrow R package, and only CSs derived from GWAS studies were retained for further analysis. The GWAS Catalog study list (v1.0.3.1; release r2025-04-01) and trait-to-EFO mappings (release [2026-01-26]) were downloaded from the GWAS Catalog^138^ [URL: https://www.ebi.ac.uk/gwas/docs/file-downloads] and used to annotate CSs with their mapped trait and to group them by locus. For each molQTL group — all molQTLs, molQTLs stratified by quintile of s_het_ (representing gene constraint^160^, obtained from ref.^161^), or molQTLs stratified by the number of cell types in which the molQTL was detected — enrichment was tested either across all GWAS studies combined or separately within each EFO category. For each test, the number of molQTL index SNPs overlapping a GWAS CS was compared against a null distribution generated by resampling the same number of SNPs 10,000 times, with each sampled SNP matched for MAF (1% bins) and distance to nearest gene (10-kb bins; distance as defined above).

Empirical *P-*values were computed as the fraction of permutations in which the number of credible-set overlaps met or exceeded the observed value, and Benjamini–Hochberg correction was applied across all (molQTL group × GWAS category) tests.

### Colocalization analyses

We tested colocalization between molQTLs and GWAS signals for the 99 immune traits described above. MolQTLs with –log₁₀(*P*-value) ≥ 5 in at least one trait were first retained and colocalization was then tested for each retained locus, separately by cell type and stimulation condition, using the `coloc.abf` function of the R package coloc (v2.1)^162^ with default parameters, considering variants within a ±200-kb cis-window around the corresponding gene. Each test yielded a posterior probability that both signals are associated and share a single causal variant (PP_H4_); molQTL–GWAS pairs with PP_H4_ > 0.8 were considered colocalized. An analogous colocalization analysis was performed using positive-selection statistics from the AGES database,^163^ using the same discovery threshold, cis-window and PP_H4_ threshold. When considering colocalization of G×age and G×sex with disease loci, the discovery threshold was reduced to –log₁₀(*P*-value) ≥ 4 to account for the lower number of molQTLs considered.

### molQTL genotype × age and genotype × sex interaction testing

To assess whether the transcriptional effects of molQTL index SNPs (including eQTLs, reQTLs, and isoQTLs) were modified by age or sex, we performed interaction analyses for each index SNP within the cellular context in which the molQTL was identified (cell type × stimulation condition). Genotype dosage was encoded as the number of alternative alleles (0, 1, 2). For each SNP and context, genotype-by-age and genotype-by-sex interactions were tested separately using pyDESeq2^133^ with the following designs:

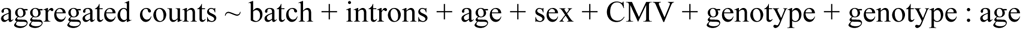

and

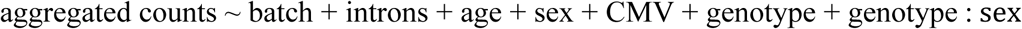

The interaction coefficients `genotype:age` and `genotype:sex` were used as the contrasts of interest, respectively. For the SARS-CoV-2 condition, log_2_-transformed anti-NP and anti-Spike (RBD Wuhan) antibody titers were additionally included as covariates, whereas log_2_-transformed anti-HA antibody titers were included for the IAV-stimulated samples, consistent with the differential-expression models described above. When interaction testing was performed at the immune lineage level, cellular composition within the corresponding lineage was additionally included as a covariate.

### Quantification of G × Age and G ×Sex interactions

To quantify the frequency of molQTLs that display G ×age and G × Sex interactions across cell types and conditions, we applied Storey’s π_1_ method,^164^ which leverages the distribution of *P*-values obtained from a large number of independent tests to estimate the percentage of tests where the alternative hypothesis (ℋ_1_) is true. Briefly, assuming that *P*-values are uniformly distributed under the null hypothesis, the proportion of alternative hypotheses *π*_1_ is estimated for a given threshold λ as:

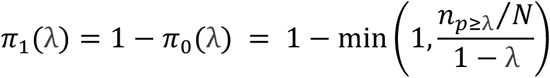

Where *N* is the total number of tests and *n*_p≥λ_ if the number of *P*-values above the selected threshold λ. *π*_1_ can be estimated either using a fixed-threshold method or a natural cubic spline method that fits π₀(λ) across a range of λ values (0.05–0.90) and evaluates the limit for λ = 1. In practice, we applied this approach separately for each cell type, condition, and molQTL category (excluding isoQTLs due to their limited numbers), using λ = 0.5, following Storey’s original recommendation.^164^ Applying natural cubic spline method yielded consistent results, with a tendency toward higher *π*_1_ estimates, at the cost of higher uncertainty. *π*_1_ estimates were computed separately for each cell types and condition with >30 molQTLs, and median estimates across cell types were reported for each condition and molQTL type.

To estimate the proportion of molQTLs for which effect sizes increased 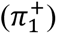 or decreased 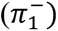 with age, we further extend this framework to estimate *π*_1_ separately for molQTLs where absolute effect size increases with age, i.e. sign(*β*_G×Age_) = *sign*(*β*_molQTL_) or decreases with age sign(*β*_G×Age_) ≠ *sign*(*β*_molQTL_), using:

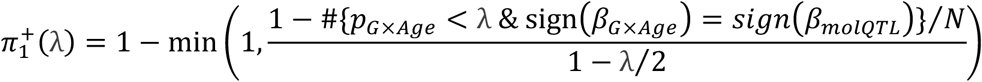

and

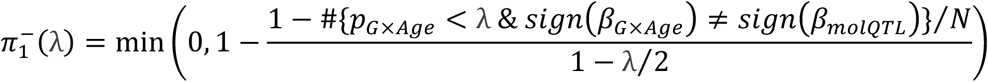

A similar approach was used to distinguish molQTLs with increased 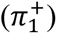 or decreased 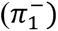 effect sizes in females, replacing (*p*_G×Age_, *β*_G×Age_) with (*p*_G×Sex_, *β*_G×Sex_) in the formula. For each condition and molQTL type, the frequency of age-increasing and age-decreasing molQTLs (and, respectively, male-biased and female-biased molQTLs) was compared across cell types using Wilcoxon Rank Sum tests.

### Enrichment of G×age interactions among selectively constrained genes

To investigate whether genes under strong purifying selection exhibit differential age-dependent genetic regulatory effects, we analyzed cell-type-level eQTL data, where each observation represents a gene-SNP-cell-type combination with an associated G × age interaction *P*-value. Genes were classified as ‘constrained’ or ‘non-constrained’ based on *s*_het_ estimates^160^ obtained from ref.^161^ To account for non-independence and ensure each gene contributed a single representative observation, we selected a single index SNP per gene—defined as the SNP with the highest mean absolute effect size (|β|) averaged across all cell types and conditions, or by selecting a SNP at random. We then estimated Storey’s π_1_separately for constrained and non-constrained genes, with 95% confidence intervals calculated using the Clopper-Pearson binomial formula. To evaluate whether the observed difference in *π*_1_ between groups (Δ*π*_1_) exceeded chance expectation, we performed a two-sided permutation test (5,000 iterations with shuffled constraint labels). This was complemented by a two-sided Mann-Whitney U test on the raw *P*-values, directly testing for an enrichment of low interaction *P*-values in constrained or unconstrained genes.

### Evolutionary constraint and positive selection analyses

To assess the relationship between evolutionary constraint, positive selection, and age- or sex-associated regulatory effects, we used two complementary metrics: *s*_het_, quantifying the strength of selection against heterozygous loss-of-function variants,^161^ and the mean proportion of sites under episodic diversifying selection estimated by BS-REL,^165^ which captures lineage- and site-specific variation in dN/dS ratios as a measure of episodic positive selection, and obtained from ref.^166^ Analyses were restricted to the 12,420 genes tested in our molQTL and differential expression analyses. Genes without an available *s*_het_ estimate were excluded, leaving 9,694 genes, which were partitioned into five equally sized bins (quintiles) of increasing *s*_het_. For the BS-REL analysis, genes without an available estimate were further excluded and the remaining genes were likewise partitioned into five equally sized bins. For each analysis, we compared the proportion of genes carrying the feature of interest (age, sex, eQTLs, reQTLs, isoQTLs) across bins and quantified enrichment as the odds ratio between the highest (Q5) and lowest (Q1) bins, with significance assessed by Fisher’s exact test.

Statistical significance was defined as an FDR < 0.05 for age and sex, with an additional LFC threshold of 0.2 applied for sex. All analyses were performed both including and excluding X- and Y-chromosome genes to avoid confounding by sex-chromosome dosage when comparing constraint and selection to sex-associated effects, with concordant results. Results shown include sex-chromosome genes. To ensure robustness, the analysis was repeated requiring a minimum threshold of two cell types or two conditions for a gene to exhibit an age or sex effect, which yielded concordant results.

## SUPPLEMENTARY INFORMATION

Supplementary Data include 15 Notes, 32 Figures and 6 Tables, and can be found with this article online at http://dx.doi.org/XXX.

## AUTHOR CONTRIBUTIONS

M.S., M.R. and L.Q.-M. conceived and developed the study, with advice from D.D. and E.P.; M.S. and M.R. performed all analyses, with contributions from L.C.-M., Y.A, O.P., M.K., C.R., and T.B.; A.B. and J.M. performed all experiments and generated single-cell data, with contributions from Z.L.; A.B. and Z.L. assisted with figure preparation, with contributions from J.M.; V.B. performed SIMOA experiments; F.D., F.R., T.D, S.C prepared and isolated PBMCs; F.D, F.R., T.D, S.C., B.J. and M.H. generated and analyzed spectral flow cytometry data; M.S., M.R. and L.Q.-M. wrote the manuscript. All authors discussed the results and contributed to the final manuscript.

## ACKNOWLEDGMENTS

The authors thank Marc Monot, Florence Jagorel, and Elodie Turc (Biomics Platform, Institut Pasteur) for their contributions to next-generation sequencing of scRNA-seq libraries, Mervin M. Fansler (University of Copenhagen) for assistance with the implementation of the scUTRQuant pipeline, Albert Henry (University of New South Wales) for sharing MAGMA GWAS files, and Molly A. Ingersoll (Institut Pasteur/Institut Cochin) for fruitful discussions. This study was sponsored by the Institut Pasteur (Pasteur ID-RCB number: 2012-A00238-35) and funded by the French Government’s Investissements d’Avenir program through the Laboratoires d’Excellence ‘Milieu Intérieur’ (ANR-10-LABX-69-01) and ‘Integrative Biology of Emerging Infectious Diseases’ (ANR-10-LABX-62-IBEID), the ANR projects POPCELL-REG (ANR-22-CE12-0030-01) and COVIFERON (ANR-21-RHUS-0008), and the EU Horizon Europe grant UNDINE (101057100; HORIZON-HLTH-2021-DISEASE-04-07). The Biomics Platform (C2RT, Institut Pasteur) is supported by France Génomique (ANR-10-INBS-09) and IBISA.

## DATA AND CODE AVAILABILITY

The scRNA-seq data generated and analyzed in this study have been deposited in the Institut Pasteur data repository, OWEY, which is available online with the following link (https://doi.org/10.48802/owey.bYcWQckT). The genome-wide genotyping data generated or used in this study have been deposited in OWEY and can be accessed online (https://doi.org/XXX). In accordance with the General Data Protection Regulation (GDPR) in force in the European Union, the aforementioned data can be accessed only from the institutional data repository after authorization by the relevant Data Access Committee (DAC). The DAC ensures that data access and use is authorized for academic research relating to the variability of the human immune response, as defined in the informed consent signed by research participants. All custom computer code and algorithms used in this study are available on GitHub (https://github.com/Marwansha/sharawy-et-al-2026.git). Additional raw format tables are uploaded to Zenodo under accession code 10.5281/zenodo.24591920

## Milieu Intérieur Consortium

Laurent Abel^1,2^, Andres Alcover^3^, Hugues Aschard^4^, Philippe Bousso^5^, Nollaig Bourke^6^, Petter Brodin^7,8^, Pierre Bruhns^9^, Nadine Cerf-Bensussan^10^, Ana Cumano^11^, Christophe D’Enfert^12^, Caroline Demangel^13^, Ludovic Deriano^14^, Marie-Agnès Dillies^15^, James Di Santo^16^, Gérard Eberl^17^, Jost Enninga^18^, Jacques Fellay^19,20^, Ivo Gomperts-Boneca^21^, Milena Hasan^22^, Gunilla Karlsson Hedestam^23^, Serge Hercberg^24,25^, Molly A Ingersoll^26^, Olivier Lantz^27,28^, Rose Anne Kenny^6,29^, Mickaël Ménager^30^, Frédérique Michel^31^, Hugo Mouquet^32^, Cliona O’Farrelly^33,34^, Etienne Patin^35^, Antonio Rausell^36,37^, Frédéric Rieux-Laucat^38^, Lars Rogge^39^, Magnus Fontes^40^, Anavaj Sakuntabhai^41,42^, Olivier Schwartz^43^, Benno Schwikowski^44^, Spencer Shorte^45^, Frédéric Tangy^46^, Antoine Toubert^47^, Mathilde Touvier^24,25^, Marie-Noëlle Ungeheuer^48^, Christophe Zimmer^49,50,51^, Matthew L. Albert^52^, Darragh Duffy^22,53^, Lluis Quintana-Murci^35,54^

^1^Laboratory of Human Genetics of Infectious Diseases, Necker Branch, Inserm U1163, Necker Hospital for Sick Children, Paris, France

^2^St. Giles Laboratory of Human Genetics of Infectious Diseases, Rockefeller Branch, Rockefeller University, New York City, NY, USA

^3^Unité Biologie Cellulaire des Lymphocytes, Institut Pasteur, Université Paris Cité, INSERM U1224, Ligue Nationale Contre le Cancer, Équipe Labellisée Ligue-2018, Paris, France

^4^Statistical Genetics Unit, Institut Pasteur, Université Paris Cité, CNRS, Paris, France

^5^Dynamics of Immune Responses Unit, Institut Pasteur, Université de Paris Cité, INSERM U1223, Paris, France

^6^Discipline of Medical Gerontology, School of Medicine, Trinity Translational Medicine Institute, Trinity College Dublin, Dublin, Ireland

^7^Department of Women’s and Children’s Health, Karolinska Institutet, 17165 Solna, Sweden

^8^Department of Immunology and Inflammation, Imperial College London, SW7 2AZ London, UK

^9^Antibodies in Therapy and Pathology, Institut Pasteur, Université Paris Cité, INSERM UMR1222, Paris, France

^10^Laboratory of Intestinal Immunity, Imagine Institute, Université Paris Cité, INSERM UMR1163, Paris, France

^11^Unit of Lymphocytes and Immunity, Institut Pasteur, Université Paris Cité, INSERM U1223, Paris, France

^12^Unité Biologie et Pathogénicité Fongiques, Institut Pasteur, Université Paris Cité, INRAE USC2019, Paris, France

^13^Immunobiology and Therapy Unit, Institut Pasteur, Université Paris Cité, INSERM U1224, Paris, France

^14^Genome Integrity, Immunity and Cancer Unit, Institut Pasteur, Université Paris Cité, INSERM U1223, Équipe Labellisée Ligue Contre Le Cancer, Paris

^15^Bioinformatics and Biostatistics Hub, Institut Pasteur, Université Paris Cité, 75015 Paris, France

^16^Innate Immunity Unit, Institut Pasteur, Université Paris Cité, Inserm U1223, Paris, France

^17^Microenvironment and Immunity Unit, Institut Pasteur, Université de Paris Cité, INSERM U1224, Paris, France

^18^Dynamics of Host-Pathogen Interactions Unit, Institut Pasteur, Université Paris Cité, CNRS UMR3691, Paris, France

^19^School of Life Sciences, Ecole Polytechnique Fédérale de Lausanne, Lausanne, Switzerland

^20^Precision Medicine Unit, Lausanne University Hospital and University of Lausanne, Lausanne, Switzerland

^21^Unité biologie et génétique de la paroi bactérienne, Institut Pasteur, Université Paris Cité, CNRS UMR6047, INSERM U1306, Paris, France

^22^Single Cell Biomarkers UTechS, Institut Pasteur, Université Paris Cité, 75015 Paris, France

^23^Department of Microbiology, Tumor, and Cell Biology, Karolinska Institutet, Stockholm, Sweden

^24^Université Sorbonne Paris Nord and Université Paris Cité, INSERM, INRAE, CNAM, Centre for Research in Epidemiology and StatisticS (CRESS), Nutritional Epidemiology Research Team (EREN), Bobigny, France

^25^Nutrition And Cancer Research Network (NACRe network), Jouy-en-Josas, France

^26^Mucosal Inflammation and Immunity Team, Université Paris Cité, CNRS, INSERM, Institut Cochin, Institut Pasteur, Université Paris Cité, Paris, France

^27^Laboratoire d’immunologie clinique, Institut Curie, INSERM U932, Paris, France

^28^Centre d’investigation Clinique en Biothérapie Gustave-Roussy Institut Curie (CIC-BT1428), Paris, France

^29^Mercer’s Institute for Successful Ageing, St. James’s Hospital, Trinity College, The University of Dublin, Dublin, Ireland

^30^Laboratory Single-Cell Inflammatory Responses and multi-OMICs Networks, Imagine Institute, Université de Paris Cité, INSERM UMR1163, Paris, France; Labtech Single-Cell@Imagine, Imagine Institute, Paris, France

^31^Unit of Cytokine Signaling, Institut Pasteur, INSERM U1224, Université Paris Cité, Paris, France

^32^Humoral Immunology Unit, Institut Pasteur, Université Paris Cité, Paris, France ^33^School of Biochemistry and Immunology, Trinity College Dublin, Dublin, Ireland ^34^School of Medicine, Trinity College Dublin, Dublin, Ireland

^35^Human Evolutionary Genetics Unit, Institut Pasteur, Université Paris Cité, CNRS UMR2000, 75015 Paris, France

^36^Clinical Bioinformatics Laboratory, Imagine Institute, Université Paris Cité, INSERM UMR1163, Paris, France

^37^Fédération de Génétique et Médecine Génomique, Service de Médecine Génomique des Maladies Rares, AP-HP, Necker Hospital for Sick Children, Paris, 75015, France

^38^Laboratory of Immunogenetics of Pediatric Autoimmune Diseases, Imagine Institute, Université de Paris, INSERM UMR1163, Paris, France

^39^Immunoregulation Unit, Institut Pasteur, Université Paris Cité, Paris, France

^40^Institut Roche, Boulogne-Billancourt, France

^41^Ecology and Emergence of Arthropod-borne Pathogens Unit, Institut Pasteur, Université Paris Cité, CNRS UMR2000, Paris, France

^42^International Vaccine Design Center (vDesC), The Institute of Medical Science, The University of Tokyo (IMSUT), Tokyo, Japan

^43^Virus and Immunity Unit, Institut Pasteur, Université Paris Cité, CNRS UMR3569, Paris, France

^44^Computational Systems Biomedicine Lab, Institut Pasteur, Université Paris Cité, Paris, France

^45^Deceased

^46^Institut Pasteur - Oncovita joint laboratory, Université de Paris Cité, Paris, France

^47^Institut de Recherche Saint Louis, Université Paris Cité, INSERM UMR1342, 75010 Paris, France

^48^ICAReB-Biobank, Centre de Ressources Biologiques, Institut Pasteur, Paris, France

^49^Imaging and Modeling Unit, Institut Pasteur, Université Paris Cité, Paris, France

^50^University of Würzburg, Rudolf Virchow Center for Integrative and Translational Bioimaging, Würzburg, Germany

^51^University of Würzburg, Center for Artificial Intelligence and Data Science, Würzburg, Germany

^52^Octant, Inc., Emeryville, CA, USA

^53^Translational Immunology Unit, Department of Immunology, Institut Pasteur, Université Paris Cité, 75015 Paris, France

^54^Chair Human Genomics and Evolution, Collège de France, 75005 Paris, France

