## Supplementary material for "Age and sex shape the cellular and molecular architecture of human antiviral immunity": Supp-Notes

### Supplementary Notes

#### Note S1: Limited effects of viral stimulation and hormone levels on immune cell composition

Immune cell-type proportions were highly consistent following exposure to IAV or SARS-CoV-2 compared with the unstimulated condition (**Figure S5A; Methods**). Nevertheless, several modest but significant compositional shifts were detected following viral exposure. The most pronounced changes were observed within the myeloid lineage, where the proportion of $CD14^{+}$ monocytes decreased upon stimulation, together with increases in $MIR155HG^{+}$ activated T cells and Th1/17 $CD4^{+}$ cells (**Figure S5B**). We next examined the magnitude of the compositional differences associated with age, sex, smoking status and CMV serostatus. Specifically, we used linear models to estimate and visualize effect sizes for cell types identified as significant by scCODA[1] (**Figures S3A-S3D**). Among the factors examined, CMV serostatus was associated with a higher proportion of adaptive NK, NKT and cytotoxic-like CD4 T cells, as well as a reduction in MAIT and effector γδ T cells (**Figure S3E**). Smoking status was similarly associated with a lower proportion of MAIT cells and higher proportions of switched memory B cells, among other subsets (**Figure S3F**). These associations indicate that selected environmental exposures are accompanied by detectable shifts in the relative abundance of specific circulating immune populations.

Given the potential contribution of circulating sex hormones to sex-associated immune variation, we next tested whether circulating hormone concentrations were associated with immune cell composition. We assessed 17 steroid hormones, including androsterone, androstenedione, corticosterone, cortisol, cortisone, dehydroepiandrosterone (DHEA), DHEA-sulfate (DHEA-S), dihydrotestosterone (DHT), estrone ($E_1$), estradiol ($E_2$), etiocholanolone, progesterone, testosterone, 11-deoxycorticosterone (DOC), 11-deoxycortisol, 17-hydroxyprogesterone (17-OHP), and aldosterone.[2] For each hormone, we fitted linear models with cell type abundances as the response, and estimated the effect of each target hormone separately, adjusting for age, sex, CMV, smoking and hormone-quantification batch. After correction for multiple testing ($FDR < 0.05$; **Methods**), we detected no significant associations between measured hormone concentrations and the abundance of individual immune cell populations. Although these analyses provide no evidence for detectable associations in this cohort, we cannot exclude more subtle hormonal effects on cell composition that this study may have been underpowered to detect.

#### Note S2: Strain-specific effects on the transcriptional response to viral stimulation

Previous work using the early SARS-CoV-2 D614G strain reported a pronounced pro-inflammatory transcriptional response in myeloid cells, characterized by enrichment of inflammatory-response genes and strong induction of cytokines and chemokines including *IL1A*, *IL1B* and *CXCL8*.[3] This inflammatory program was specific to SARS-CoV-2 and was not observed following stimulation with the influenza A virus (IAV) PR8 strain. In contrast, stimulation with the SARS-CoV-2 Omicron strain in the present study, using the Milieu Intérieur (MI) cohort, did not elicit a comparable inflammatory response. To assess whether this difference reflected a strain-specific response to SARS-CoV-2, rather than differences between cohorts or experimental settings, we performed targeted stimulation experiments using PBMCs from eight donors from the Milieu Intérieur cohort,[4,5] which were stimulated with either the SARS-CoV-2 D614G strain or the IAV PR8 strain, enabling direct comparison with the Omicron and IAV pdm09 stimulations performed in the same cohort.

Consistent with previous findings,[3] exposure to the SARS-CoV-2 D614G strain induced marked inflammatory transcriptional programs in both $CD14^{+}$ and $CD16^{+}$ monocytes (MSigDB M5932, Hallmark Inflammatory Response; FDR $< 0.01$), whereas this response was absent following SARS-CoV-2 Omicron stimulation (**Figure S8; Table S2C**). By contrast, gene-level transcriptional responses to the two IAV strains were highly concordant, with strongly correlated $\log_2$ fold changes (LFCs) between PR8 and pdm09 (Spearman's $\rho = 0.838$ in $CD14^{+}$ monocytes and $\rho = 0.869$ in $CD16^{+}$ monocytes), and were characterized by the induction of type I interferon-stimulated genes (ISGs) (MSigDB M5911, Hallmark Interferon Alpha Response). Together, these results support the interpretation that the absence of a strong inflammatory response following Omicron stimulation reflects differences between SARS-CoV-2 strains rather than a general difference in the responsiveness of cells from the MI cohort or in the experimental setting.

#### Note S3: Prior pathogen exposures are associated with persistent transcriptional profiles

To assess the impact of previous pathogen exposures on immune cell transcriptional profiles, we tested for associations between gene expression with serological profiles comprising 80 antibody measurements against 30 viral and 7 microbial pathogens (**Figure S10; Table S2E**).

Overall, 8,310 of 12,425 tested genes were associated with at least one past exposure in at least one cell type or stimulation condition, indicating widespread relationships between infectious history and immune transcriptional variation. As expected, previous exposure to SARS-CoV-2 and IAV was a major determinant of the transcriptional response to the corresponding virus, accounting for 96% and 36% of exposure-associated genes following SARS-CoV-2 and IAV stimulation, respectively (**Figure S10A**).

Importantly, associations with previous pathogen exposure were not restricted to responses following viral stimulation but were also widespread at baseline. CMV was the strongest contributor to these associations, with the largest effects observed in cytotoxic lymphocyte populations, including EM $CD8^+$ T, EMRA $CD8^+$ T, and cytotoxic-like $CD4^+$ T cells (**Figure S10A**). Within each of these populations, CMV-associated transcriptomic effects were remarkably stable across conditions: effect sizes at baseline were highly correlated with those observed following viral stimulation (Spearman’s $\rho$ = 0.67-0.89, **Figure S11A**). Furthermore, CMV-associated effects were also directionally concordant across cytotoxic lymphocyte populations, particularly between EM $CD8^+$ T and cytotoxic-like $CD4^+$ T cells (Spearman’s $\rho$ = 0.78-0.89).

Despite this overall concordance, the individual genes significantly associated with CMV differed substantially between cell types. Pairwise overlap between CMV-associated gene sets was limited (Jaccard similarity <= 0.23, **Figure S11B**), with 707-3,486 genes identified per cell type (FDR < 0.05, $|LFC| > 0.2$). We therefore asked whether these distinct gene-level signatures nevertheless converged on common biological functions. Gene-set enrichment analysis identified 59 pathways positively enriched across all three cytotoxic populations (FDR < 0.05, normalized enrichment score (NES) > 0, **Table S2G**), including leukocyte-mediated cytotoxicity (GO:0001909, mean NES = 2.36), type II IFN production (GO:0032609, mean NES = 2.06), and cell killing (GO:0001906, mean NES = 2.26). These pathways shared a common leading-edge signature comprising *KLRD1*, *KLRK1*, *CD226*, *GZMB*, *PRF1*, *NKG7*, *GNLY*, *LAG3* and *SLAMF7*, consistent with a cytotoxic effect program associated with CMV seropositivity[6] (**Figure S11C**). Alongside this shared program, each population displayed additional cell-type-specific functional associations: EM $CD8^+$ T cells were preferentially enriched for granule degranulation pathways (GO:0043299, leukocyte degranulation; NES = 2.19), EMRA $CD8^+$ T cells for Hallmark IL2-STAT5 signaling (MSigDB M5947; NES = 2.11), and cytotoxic-like $CD4^+$ T cells for T helper lineage commitment programs (GO:0042093; NES = 2.26). Together, these findings indicate that

CMV seropositivity is associated with a broad, persistent transcriptional program across cytotoxic lymphocyte populations that is preserved during acute viral challenge.

Beyond CMV, we identified 1,770 significant pathogen-gene associations, 66% of which were detected in the non-stimulated condition, including 818 associations in $CD4^{+}$ T-cell populations (**Figure S10B**). These included decreased expression of >40 distinct ribosomal protein genes in naive $CD4^{+}$ T cells among individuals previously exposed to HKU1 coronavirus, and increased expression of canonical type I IFN-response genes (e.g. *IRF7*, *ISG15/20*, *IFITM1*, *IFIT1-3*, *IFI6/16/35/44*, and *STAT1/2*) across naive and memory T cells associated among individuals with serological evidence of previously exposure to human papillomavirus, respiratory syncytial virus A, rhinovirus type 1A, or *Toxoplasma gondii*.

#### Note S4: Effects of previous viral exposure on transcriptional responses are highly virus-specific

Previous exposure to IAV and SARS-CoV-2 is associated with transcriptional responses that emerge predominantly upon ex vivo stimulation with the corresponding virus (**Figure S13**). To determine whether the transcriptional signatures associated with previous exposure are conserved across viruses or depend on the specific virus encountered, we focused on $CD14^{+}$ monocytes, which displayed the strongest associations with previous exposure following stimulation with both viruses. We compared effects associated with antibody titers against full-length IAV H1N1 hemagglutinin (HA) with those associated with antibody titers against SARS-CoV-2 nucleocapsid (NP) and Spike proteins. IAV and SARS-CoV-2 antibody titers were associated with largely distinct monocyte transcriptional programs. Previous exposure to SARS-CoV-2 was associated with a substantially broader gene set, only ~9% of which (n=137) overlapped with HA-associated genes, corresponding to 23% of genes associated with previous IAV exposure (**Figure S13A**). Notably, 88% of the genes shared between IAV- and SARS-CoV-2-associated signatures were associated with NP rather than Spike antibody titers, suggesting that the shared component reflects a common antiviral response to active infection. Despite the limited gene-level overlap, the effects of previous IAV and SARS-CoV-2 exposure were predominantly concordant among shared genes, rather than antagonistic, with 76-78% showing effects in the same direction (**Figures S13B-S13E**).

We next asked whether these largely virus-specific gene-level signatures nevertheless converged on common biological functions (**Tables S2H-S2I**). Genes associated in $CD14^{+}$ monocytes with previous exposure to both IAV and SARS-CoV-2 were significantly enriched for Hallmark Interferon Gamma Response (MSigDB M5913, $\text{NES}_{\text{HA}} = 3.73$, $\text{NES}_{\text{Spike}} = 3.31$, $\text{NES}_{\text{NP}} = 2.25$, $p_{\text{adj}} < 5.1 \times 10^{-11}$), Hallmark TNFa Signaling via NF-kB (MSigDB M5890, $\text{NES}_{\text{HA}} = 3.31$, $\text{NES}_{\text{Spike}} = 1.69$, $\text{NES}_{\text{NP}} = 2.59$, $p_{\text{adj}} < 5.1 \times 10^{-3}$), and antigen processing and cross-presentation pathways (Reactome R-HSA-1236975, $\text{NES}_{\text{HA}} = 3.00$, $\text{NES}_{\text{Spike}} = 2.57$, $\text{NES}_{\text{NP}} = 1.76$, $p_{\text{adj}} < 1.8 \times 10^{-2}$), identifying a shared transcriptional program involving IFN-g signaling, inflammatory activation and antigen processing in monocytes. Focusing on virus-specific pathway enrichments, we found that pathways uniquely enriched in associations with IAV included DDX58/IFIH1-mediated induction of IFN a/b (Reactome R-HSA-168928, $\text{NES}_{\text{HA}} = 2.41, p_{\text{adj}} = 3.31 \times 10^{-6}$; Spike $p > 0.05$, NP $p > 0.05$) and negative regulation of viral genome replication (GO:0050792; $\text{NES}_{\text{HA}} = 2.42, p_{\text{adj}} = 3.88 \times 10^{-5}$). Conversely, SARS-CoV-2-associated signatures revealed distinct regulatory features. Associations with Spike antibody titers were enriched for decreased expression of genes involved in CD28 co-stimulatory signaling in monocytes (Reactome R-HSA-389356, $\text{NES}_{\text{Spike}} = -1.96$, $p_{\text{adj}} = 0.015$, NP $p > 0.05$, HA $p > 0.05$). Downregulated genes included protein phosphatase 2 subunits (*PPP2R5A/D/E, PPP2R1A/B* and *PPP2CA*), phosphatidylinositol 3-kinase components (*PIK3R1/2* and *PIK3CB*), as well as *AKT1, MTOR* and *RICTOR*. These results identify reduced expression of components of the PI3K-AKT-mTOR axis as a distinctive transcriptional feature associated with higher Spike antibody titers. Given the strong association between Spike antibodies and vaccination status in our cohort, this signature may reflect a vaccination-associated program that contributes to reduced monocyte-driven inflammation upon subsequent SARS-CoV-2 encounter.[7]

#### Note S5: Natural infection and vaccination exert overlapping yet distinct effects on transcriptional responses to SARS-CoV-2

To disentangle the effects of previous natural infection by SARS-CoV-2 and COVID-19 vaccination on subsequent transcriptional responses to SARS-CoV-2 challenge, we used a two-pronged approach combining (i) associations with quantitative antibody titers against the Spike (S) and nucleocapsid (NP) proteins and (ii) pairwise comparisons between exposure groups defined by combining self-reported vaccination and infection histories with serological evidence of SARS-CoV-2 exposure (**Figures 1G, S12A** and **S12B**). The two approaches yielded highly consistent results: Spike antibody titers closely recapitulated differences between vaccinated-only and unexposed individuals (median Spearman's $\rho = 0.93$ between $\log_2$ fold-change estimates), whereas associations with NP antibody titers more closely reflected differences associated with previous infection among vaccinated individuals (median Spearman's $\rho=0.96$) than differences between infected and unexposed individuals (median Spearman's $\rho=0.77$).

Transcriptional responses in vaccinated-only individuals closely resembled those observed in individuals with previous natural infection (median Spearman's $\rho=0.92$; **Figures 1I, S14A** and **S14B**). In contrast, joint modeling of Spike and NP antibody titers revealed substantially more divergent effects on expression (median Spearman's $\rho=0.47$), suggesting partially distinct effects of vaccination and infection on the transcriptional response to SARS-CoV-2. Despite these gene-level differences, pathway enrichment analyses revealed significant functional convergence between NP and Spike antibody titer analyses and pairwise comparisons of exposure groups (**Tables S2H-S2J**). Pathway enrichment of transcriptional signatures associated with both antigen-specific antibody titers and binary exposures identified a shared antiviral program across $CD14^{+}$ and $CD16^{+}$ monocytes, $CD56^{dim}$ NK cells, and multiple $CD4^{+}$ T cells, characterized by IFN-γ signaling (**Figure S12F**), cytokine production and innate immune response regulation (MSigDb:M5913, GO:0001819 and GO:0045088), potentially reflecting increased IFN-γ production by adaptive cells following recognition of SARS-CoV-2 antigens. Beyond this shared response, NP-associated genes and infection-associated signatures were preferentially enriched for inflammatory pathways, including TNFα signaling via NF-κB, inflammatory response, acute inflammatory response, cellular response to interleukin-1, and activation of innate immune response, predominantly in $CD14^{+}$ and $CD16^{+}$ monocytes (mSigDB M5890, GO:0006954, GO:0002526, GO:0070555, GO:0002218) **Figures S14C** and **S14D**; **Table S2I**). Conversely, Spike-associated genes and vaccination-associated signatures were preferentially enriched for IFN-α response, defense response to virus, and antigen processing and presentation, including MHC class I and cross-presentation pathways (mSigDB M5911, GO:0002474, GO:0051607). These associations were strongest in $CD14^{+}$ monocytes, with additional enrichment of antigen-processing and translational programs in $CD56^{dim}$ NK cells (**Table S2I**).

Together, these analyses indicate that previous vaccination and natural SARS-CoV-2 infection are associated with highly concordant transcriptional responses upon subsequent viral challenge, while retaining distinct functional features. Both exposure histories are associated with a shared type II IFN response, whereas previous infection is preferentially associated with inflammatory innate immune activation and vaccination with antiviral defense and antigen-processing pathways.

#### Note S6: Properties of age-associated transcriptional variation

To assess whether gene expression may follow non-linear dynamics across the lifespan, we evaluated, across cell types and conditions, models incorporating quadratic ($\text{age}^2$) and natural cubic spline models ($\text{df} = 3$), in addition to linear age effects. Comparing either the quadratic or full spline model against a reduced linear model via a likelihood ratio test (LRT) revealed virtually no significant non-linear trajectories at $\text{FDR} < 0.05$ (median $< 5$ genes per cell type per condition). These results indicate that, within the 30-80 age range, immune transcriptional aging is predominantly linear, with little evidence of systematic acceleration or saturation. We avoided LOESS and sliding-window approaches such as DE-SWAN, as these methods have been shown to introduce artifactual signatures of nonlinear aging.[8]

To further assess the cell type and stimulation specificity of detected age effects, we used multivariate adaptive shrinkage (mash) to jointly model effect sizes and their standard errors across cell types and conditions, borrowing information across contexts to improve power and stability relative to separate significance testing. We found that 33.93% of age effects were restricted to a single cell type, with only 1.77% shared across more than 50% of tested cell types. We further confirmed the strong stimulation specificity of age effects, with mash identifying 55.81% of age effects as stimulation-specific across all cell types ($\text{lfsr} < 0.05$) and 63.7% in monocytes ($\text{lfsr} < 0.05$ in stimulated conditions, $\text{lfsr} > 0.05$ at baseline), consistent with our deterministic inference. Altogether, these analyses show that age-associated transcriptional variation is predominantly linear across the sampled age range, while remaining strongly dependent on cell type and stimulation context.

#### Note S7: Measured lifestyle, environmental, and hormonal factors show limited association with transcriptional variation.

To investigate the contribution of non-infectious environmental exposures to interindividual variation in immune responses, we first examined 15 variables capturing major aspects of participants’ lifestyle, social environment, and reproductive status. These included smoking status; household and social environment (living alone, living with children, number of children, and living with pets); socioeconomic indicators (net salary, educational attainment, home ownership, and a composite ELO score)[9]; physical activity and sleep duration; reproductive factors in women including menopausal status and contraceptive use (pills, intrauterine device, or other); and dietary habits (summarized using the first two principal components derived from ordinal-encoded dietary variables; **Figures S16A** and **S16B**).

Across cell types and stimulation conditions, we identified 799 genes whose expression was associated with at least one of these variables. Active smoking showed the strongest effects, accounting for 54% of all detected associations: at baseline, these were particularly pronounced in memory $CD4^{+}$ helper T cells (n=59 gene-cell type associations; corresponding to 60% of all baseline associations), whereas following IAV stimulation, they were most prominent in switched memory B cells (n=204 gene-cell type associations; 49% of all associations in the IAV condition). In $CD4^{+}$ T cells, active smoking was associated with decreased basal expression of genes involved in T-cell activation across multiple naive and memory subsets (GO:0042110, $NES < -1.46$, $FDR < 0.046$). Following IAV stimulation, switched memory B cells in active smokers showed increased expression of genes involved in defense response to virus (GO:0051607, $NES = 2.26$, $FDR = 3.3 \times 10^{-10}$), together with decreased expression of genes involved in ribosome biogenesis (GO:0042254, $NES = -2.70$, $FDR = 1.1 \times 10^{-27}$).

Beyond smoking, dietary habits were also associated with immune transcriptional variation. The first principal component (PC1) captured a dietary axis contrasting greater consumption of raw or cooked vegetables and organic nuts with greater consumption of salty or fried foods, pastries, and cured or red meat, whereas the second component (PC2) captured snacking behavior and the consumption of additional meals throughout the day. Higher PC1 scores, reflecting greater consumption of vegetables and organic nuts, were associated with basal gene expression in effector γδ T cells (n=56 genes), $CD56^{dim}$ NK cells (n=43 genes) and Th17 $CD4^{+}$ memory cells (n=34 genes). Across all three cell populations, higher PC1 scores were associated with increased expression of genes involved in type I IFN signaling (R-HSA-909733, $NES > 3.1$, $FDR < 0.001$).

We further examined whether circulating levels of steroid hormones[2] were associated with immune transcriptional variation. Across cell types and conditions, we identified 2,613 significant associations involving 17 steroid hormones in 1561 unique genes. These associations were predominantly attributable to two highly-correlated steroid precursors, 11-deoxycortisol and 11-deoxycorticosterone, intermediates in glucocorticoid and mineralocorticoid biosynthesis, respectively. Together, they accounted for 72% of all associations (966 and 926, respectively), whereas the remaining 15 hormones yielded between 6 and 88 associations each across cell types and conditions (e.g., 17-OHP, 88; androstenedione, 82; testosterone, 80; cortisol, 24; aldosterone, 6). Hormone-associated transcriptional variation was most apparent following IAV stimulation (1,742; 67%), compared with SARS-CoV-2 stimulation (463; 18%) and baseline (408; 16%). These associations were concentrated in $CD14^+$ monocytes (714; 27%), MAIT cells (444; 17%), and Th1/Th17 $CD4^+$ T cells (250; 10%), which together accounted for 54% of all associations.

Overall, transcriptional associations with measured lifestyle and environmental factors were predominantly driven by smoking and dietary habits, whereas those with circulating steroid hormones were largely attributable to two steroid precursors. The restricted extent and cellular distribution of these associations, relative to the widespread age- and sex-associated transcriptional variation, suggest that measured lifestyle and environmental factors, together with circulating steroid hormone levels at the time of sampling, are unlikely to fully explain this variation in our controlled experimental system.

#### Note S8: Coordinated age and sex effects across cell types.

To assess whether older individuals and males consistently showed lower expression of genes induced upon viral stimulation and higher expression of repressed genes across the immune compartment, we defined, for each cell type, a fixed set of age and sex-associated genes as the union of genes significant for both factors (adjusted $P < 0.05$ for each) in at least one of the three conditions (NS, COV, IAV). We then evaluated the concordance of age and sex effect directions across this fixed gene set separately within each condition, thereby testing whether the same genes followed the expected directional pattern across stimulation states. Restricting the analysis to cell types with at least 20 age- and sex-associated genes retained 10 cell types spanning monocytes, NK cells, and multiple $CD4^+$ and $CD8^+$ T cell subsets for subsequent analyses (**Figures S19A** and **S19B-H**).

Concordance with the expected directional pattern (i.e., induced genes higher in younger/female donors, repressed genes higher in older/male donors) was strong and highly consistent across conditions in $CD14^+$ and $CD16^+$ monocytes, $CD56^{dim}$ NK cells, and $CD4^+$ Tfh cells (>75% concordance for both induced and repressed genes in nearly every condition, **Figures S19D** and **G**). $CD4^+$ Th2 and effector memory $CD8^+$ T cells showed a similar, albeit more moderate, pattern. Naive $CD4^+$ T cells, despite containing the largest number of genes associated with both age and sex (n=1,497), showed comparatively weaker though still majority-concordant behavior (68-81% across conditions and gene classes, **Figures S19E** and **F**). In contrast, naive $CD8^+$ T cells and $CD4^+$ Th1/17 cells showed low concordance or clear discordance specifically among virus-induced genes (21-45%), while concordance among repressed genes remained comparatively higher (**Figures S19F** and **H)**. Thus, the coordinated directional effects of age and sex extend across multiple cell types but are not universal, with greater heterogeneity among virus-induced genes across T cell subsets.

#### Note S9: Contribution of IFN signaling to age- and sex-associated transcriptional variation

Among the genes not classified as interferon-stimulated genes (ISGs) showing significant associations with age (n = 8,860 gene-cell type-condition triplets) or sex (n = 16,951 gene-cell type-condition triplets), 33.6% and 35.4%, respectively, were no longer significant after adjustment for ISG activity scores, with 82.3% and 81.9%, respectively, showing a >10% reduction in age or sex effect sizes after adjustment. The contribution of ISG activity to age- and sex-associated variation, however, differed markedly across stimulation conditions. Only 19.4% of the 1,408 baseline age effects were no longer significant after adjustment for ISG activity scores, with 60.1% of these showing a >10% reduction in effect size. By contrast, 36.3% of the 7,452 associations with age identified after stimulation were no longer significant after ISG adjustment, with 84.6% of these showing a >10% reduction in effect size. The opposite pattern was observed for sex: 42.2% of the 6,630 baseline sex associations were no longer significant after ISG adjustment, with 80.4% of these displaying a >10% reduction in effect size, whereas 31.0% of the 10,321 sex associations detected following stimulation lost significance upon ISG adjustment, with 83.1% of them showing a >10% reduction in effect size. Collectively, these analyses indicate that ISG activity captures a substantial but partial component of age- and sex-associated transcriptional variation, with its contribution to age-associated variation being greater after stimulation, whereas its contribution to sex-associated variation is greater at baseline. Nevertheless, approximately two-thirds of age- and sex-associated signals remained significant after ISG score adjustment, indicating that most detected demographic associations cannot be accounted for by variation in ISG activity alone.

#### Note S10: Context-dependent enrichment of disease-associated transcriptional programs across immune cell types

To identify the specific immune cell types and stimulation contexts in which transcriptional programs associated with polygenic disease risk are enriched, we computed pseudobulk single-cell disease relevance score (scDRS)[10] enrichment scores across 40 immune cell types under basal, IAV-stimulated, and SARS-CoV-2-stimulated conditions for186 immune and infectious disease traits (**Table S3G**). We identified 950 putative cell-type-trait enrichments (Monte Carlo $P < 0.05$), of which 251 survived multiple testing correction (FDR < 0.05) in at least one condition (**Figure S23A**). For instance, genes associated with IgG response to COVID-19 vaccination were strongly enriched in B (including plasma cells, switched, non-switched and atypical memory B cells as well as naive and $CD5^{+}$ B cells) and dendritic cells (including cDC, and pDC but not ASDC) across all stimulation conditions, with the strongest enrichment observed in switched memory B cells (**Figure S22A**). Notably, 12 of these enrichments emerged exclusively upon viral stimulation (FDR<0.05, Monte Carlo $P_{NS}>0.05$), indicating that viral challenge can unmask polygenic risk signals that are not detectable at baseline. An example of this context dependence was observed for COVID-19 hospitalization risk: plasmacytoid dendritic cells (pDCs) showed significant polygenic enrichment for COVID-19 hospitalization following SARS-CoV-2 and IAV stimulation, with no significant enrichment detected at baseline (**Figure S22B**). These results are consistent with the specialized role of pDCs as major producers of type I IFNs during antiviral responses[11] and suggest that polygenic risk associated with severe COVID-19 may converge on pDC-associated transcriptional programs that become detectable following viral challenge. Together, these findings indicate that viral challenge can reveal context-dependent cellular manifestations of polygenic disease risk otherwise undetected in the unstimulated state.

#### Note S11: Clinical follow-up of males with severe mosaic loss of the Y chromosome

Given the substantial mosaic loss of the Y chromosome (LoY) detected by whole-genome sequencing in blood samples from nine male participants at the first visit — approximately 10 years before the current sampling — we performed a descriptive analysis of their subsequent clinical histories. These nine individuals with severe LoY (defined as coverage of Chr Y<0.45 $\times$ coverage of autosomes) were compared with of 185 individuals without detectable LoY in the same WGS dataset. Notably, one individual in the LoY group showed particularly extensive LoY (relative coverage of Chr Y/ autosome $= 0.124$) and had a clinical history of dysplastic bladder polyp resection and persistent unexplained appetite loss.

Disease frequencies were compared between LoY cases and age-matched non-LoY controls across ten clinical categories using Fisher's exact tests. No comparison reached nominal significance (all $P > 0.05$), and none would remain significant after correction for multiple testing across the ten categories. The lowest $P$-values were observed for hypercholesterolemia (3/9 vs. 21/185, $P = 0.085$), cardiovascular disease (4/9 vs. 39/185, $P = 0.112$), and hypertension (3/9 vs. 24/185, $P = 0.114$). Documented cardiovascular events among LoY cases included myocardial infarction (MIC0729) and multiple vascular conditions, including femoral artery thrombosis, phlebitis, and Raynaud's syndrome, in a single individual. Malignancies in the LoY subgroup comprised an individual with lung cancer managed with chemotherapy and immunotherapy and another with a biopsy-confirmed prostate carcinoma. Given the small number of individuals with severe WGS-detectable LoY (n = 9), these observations are merely descriptive and are reported here for completeness.

#### Note S12: Transcriptional consequences of mosaic LoY across stimulation conditions and in Tregs

To assess the consistency of pathway-level transcriptional effects associated with mosaic LoY across stimulation conditions, we repeated fast gene set enrichment analysis (FGSEA) separately within each cell type and condition. In these analyses, positive normalized enrichment score (NES) values indicate increased expression of pathway genes in LoY cells, whereas negative NES values indicate decreased expression in LoY cells. Across all cell types and conditions, the strongest and most consistent LoY-associated transcriptional signal was increased expression of genes involved in translation and ribosome biogenesis, including cytoplasmic translation (GO:0002181) and ribosome biogenesis (GO:0042254). These enrichments were observed in more than half of the cell type-condition combinations (NES = 2.0 to 3.3, BH-adjusted $P < 0.04$, with values as low as $1 \times 10^{-28}$) and were most pronounced in both monocyte subsets and NK cells. In $CD14^{+}$ monocytes, cytoplasmic translation was among the most strongly enriched pathways across all three conditions (GO:0002181; $NES_{NS} = 3.10$, $NES_{COV} = 3.02$, $NES_{IAV} = 3.30$; FDR $< 10^{-19}$). Another consistent LoY-associated signature involved type I IFN responses: Hallmark interferon alpha response genes (MsigDB M5911) were positively enriched in LoY cells across all non-Treg cell types, reaching significance (BH adjusted $P < 0.05$) in at least one condition per cell type and showing a consistent direction of effect across baseline and stimulated conditions.

Beyond these broadly shared transcriptional signatures, condition-resolved analyses identified pathway enrichments that reached significance only under specific stimulation conditions. For example, Hallmark interferon gamma response genes showed decreased expression in LoY naive Tregs following IAV stimulation only (MSigDB M5913, BH-Adjusted $P_{IAV} = 0.015$, $P_{NS} = 0.16$, $P_{COV} = 0.78$, NES = -1.2, -1.7 and -0.8 for NS, IAV and COV respectively). Similarly, Hallmark oxidative phosphorylation genes showed increased expression in LoY $CD16^+$ monocytes following IAV stimulation only (MSigDB M5936, BH-Adjusted $P_{IAV} = 3.5×10^{-7}$, $P_{NS} = 0.81$, $P_{COV} = 0.17$, NES = -0.8, 2.2 and 1.2 for NS, IAV and COV respectively). Thus, condition-resolved analyses corroborate the major LoY-associated transcriptional signatures identified in the pooled analyses while revealing additional associations that become apparent upon viral stimulation.

Given the distinctive patterns of LoY in Tregs, we further examined its association with the expression of genes involved in Treg identity and suppressive function. Previous studies reported increased expression of immune checkpoint and Treg-associated genes in LoY T cells, including *IKZF2*, *TIGIT*, and *PDCD1* in Tregs and *IL2RA*, *HAVCR2*, *ICOS*, *TNFRSF9*, *TNFRSF4*, *CTLA4*, and *TIGIT* in $CD4^+$ T cells.[12,13] To maximize power, we used the pooled model across conditions to test canonical Treg identity, checkpoint, and suppressive effector genes, eight of which were sufficiently expressed to be assessed (*TIGIT*, *IL2RA*, *ICOS*, *CTLA4*, *ENTPD1*, *TGFB1*, *FOXP3*, and *IKZF2*). In naive Tregs, *TIGIT* expression was higher in LoY cells (log2FC = 0.52, $P$ = 1.1×10-5, FDR = 0.003). Nominal associations were also observed for *IKZF2* and *CTLA4* (higher expression; $P$ = 0.003 and 0.006, respectively) and *TGFB1* (lower expression; $P$ = 0.03), although none of these associations survived multiple-testing correction. In memory Tregs, *TIGIT* and *IL2RA* expression was nominally higher ($P$ = 0.003 and 0.04, respectively). No significant or nominal associations were detected for *ICOS*, *ENTPD1*, or *FOXP3*. Although the direction of the associations observed for *TIGIT*, *IKZF2*, *CTLA4*, and *IL2RA* was consistent with previous reports,[12,13] these findings should be interpreted with caution given the limited statistical power, and whether these transcriptional changes alter Treg suppressive function remains to be established.

#### Note S13: Genomic architecture of molecular QTLs and disease relevance

To characterize the sharing of molecular QTLs across cell types and conditions, we first aggregated credible sets (CSs) of molecular QTLs detected by SuSiE across molecular traits (expression, response and 3’UTR usage), cell types and conditions in order to identify clusters of highly overlapping CSs reflecting shared genetic control across contexts and molecular traits. Each identified cluster was then treated as a unique molQTL, and the SNP overlapping the largest number of CSs and showing the strongest cumulative posterior inclusion probability (PIP) was selected as the lead SNP for subsequent characterization of effect sizes and interaction testing. After aggregation, we identified 11,886 molQTLs in total, with 57% of genes harboring a single molQTL, and 2.6% harboring more than 5 independent molQTLs (**Figure S30A**). Among the detected molQTLs, 93% had an effect on expression either at baseline (n=7,179) or after stimulation (n=8,787), and 13% (n=2,045 reQTLs) altered the response to stimulation. Notably, 20% of reQTLs were not detected as eQTLs in either resting or stimulated conditions, likely reflecting limited power for detection in unpaired analyses. Finally, ~6% of molQTLs altered isoform usage in at least one cell type or condition, (n=734 isoQTLs), with 48% of isoQTLs also altering gene expression levels or response to stimulation (**Figure S30B**).

Regulatory effects were highly cell type-specific, with 55.3% of eQTLs, 74.8% of reQTLs, and 77.7% of isoQTLs being detected in a single cell type, with $CD14^{+}$ monocytes contributing the largest fraction (Student test, FDR < 0.05, **Figures S30C** and **S30D**). Cell type specificity remained high at less stringent *P*-value thresholds (26.1% of eQTLs, 65.4% of reQTLs, and 68% of isoQTLs at $P<0.001$), suggesting that this observation is not driven by limited power. Irrespective of the *P*-value threshold used, the largest number of cell type-specific molQTLs was observed in $CD14^{+}$ monocytes, which accounted for 37.7% of cell type-specific eQTLs, 42.7% of reQTLs, and 44.7% of isoQTLs (**Figure S30D**). In each cell type, molQTLs were mostly shared across conditions, with ~7% of eQTLs, 20% of reQTLs, and 19% of isoQTLs being condition-specific. Among reQTLs, ~66% displayed stronger effects after stimulation with either IAV (11%), SARS-CoV-2 (13%), or both viruses (41%), and 33% showed weaker effects after stimulation with IAV (6%), SARS-CoV-2 (5%), or both viruses (22%). Despite this marked cellular specificity, reQTLs effect sizes were highly correlated across viral stimulations, (Spearman’s $\rho = 0.95$; **Figure S30E**), consistent with a shared core of antiviral regulatory programs.[3]

Characterizing the genomic architecture of molQTLs, we found that eQTLs and reQTLs were enriched near promoters and transcriptional start sites (TSS), whereas isoQTLs preferentially localized near transcription end sites (TES; **Figure 5A**). Furthermore, reQTLs were enriched in ChromHMM enhancers (OR = 1.24, 95% CI [1.11–1.38], Fisher’s adjusted $P = 0.0015$; **Figure 5B**), and secondary TSS (OR = 1.20, 95% CI [1.04–1.38], Fisher’s adjusted $P = 0.04$; **Figure S31A**) highlighting distal enhancers and alternative promoter usage as key features of the genetic regulation of immune activation.[14,15]

To assess how molecular QTLs contribute to complex trait variation, we first overlapped molQTLs with fine-mapped credible sets from > 8,279 GWAS traits (source: Open Targets Platform[16]). We found that ~43% of molQTLs overlapped at least one trait-associated credible set (OR = 1.3 relative to variants matched for minor allele frequency and distance to nearest gene, see **Methods**, resampling $P < 10^{-4}$), with trait-associated molQTLs being strongly enriched in highly pleiotropic molQTLs (shared across >10 cell types, OR = 1.6, resampling

$P < 10^{-4}$, **Figure S31B**) and molQTL of constrained genes (OR = 1.6, resampling $P < 10^{-4}$**,** **Figure 5D**). Molecular QTL-associated traits were generally enriched in immune disorders and hematological traits such as psoriasis (OR = 2.7 [1.7-6.0], adj. resampling $P < 0.002$), vitiligo (OR = 2.9 [1.6-7.6], adj. resampling $P < 0.002$), and monocyte counts (OR = 1.9 [1.6-2.2], adj. resampling $P < 0.002$). reQTLs showed further enrichments for autoimmune and infectious diseases, including systemic lupus erythematosus (OR = 2.27, adjusted Fisher’s $P < 0.002$), inflammatory bowel disease (OR = 2.25, adjusted Fisher’s $P < 0.007$), and oral ulcer (OR = 3.9, adjusted Fisher’s $P < 0.003$.

We next focused on a curated set of 99 immune and infectious traits (**Table S6B**) and systematically assessed colocalization between molQTL signals and disease risk loci of 320 molQTLs where the lead SNP reached a GWAS association significance of $P < 10^{-5}$ (**Figure S31C**). We identified 193 molQTLs where the lead SNP showed significant colocalization ($PP_{H4} > 0.8$) in at least one cell type and condition, with 29% of these showing pleiotropic effects on three or more disease traits. For instance, we found that increased expression of *IKZF3* by the rs883770 locus in $CD56^{dim}$ NK cells is associated with both decreased risk of type 1 diabetes ($PP_{H4} = 0.97$) and increased risk of allergic rhinitis ($PP_{H4} = 0.95$), supporting a case of antagonistic pleiotropy at this locus (**Figure S31D**).

Finally, to assess how identified molQTL may have altered human health in the past, we overlapped them with signals of recent positive selection obtained from ancient DNA.[17] Of the 11,886 molQTLs, 304 displayed evidence of rapid change in frequency across the last 10,000 years that could not be explained by genetic drift alone ($P_{select} < 10^{-5}$). To assess whether these frequency changes may result from direct selection on the molQTL or by selection on nearby alleles through genetic hitchhiking, we tested for colocalization of selection signals with molQTLs. In total, we identified 148 molQTLs colocalizing with signatures of positive selection, of which 19 were also associated with immune phenotypes, underscoring the role of genetic adaptation in shaping immune disease risk. For example, the rs13427590-T allele regulating response of the *ENSG00000222017* lncRNA in multiple $CD8^{+}$ and $CD4^{+}$ cells lineages was associated with increased risk of critical COVID-19[18] (A2, max $PP_{H4} = 0.98$; IAV stimulated $CD8^{+}$ EMRA T cells) and reduced risk of autoimmune diseases such as allergic rhinitis and Crohn's disease (max $PP_{H4}=0.98$ and 97, respectively; SARS-CoV-2 stimulated $CD4^{+}$ helper 1/17 T cells for both traits, **Figure S31E**). The same allele showed evidence of positive selection in European populations, doubling its allele frequency over the last 10,000 years to reach ~48% today ($s = 0.42 \pm 0.08$, $P_{sel} = 7.7 \times 10^{-7}$, max $PP_{H4} = 0.96$; non-stimulated CD4+ follicular helper T cells, **Figure S31F**).

### Note S14: Evolutionary constraint and adaptation differentially shape age- and sex-associated transcriptional variation

To investigate the evolutionary properties of genes showing age- and sex-associated expression profiles, we tested their relationships with gene-level evolutionary constraint and signatures of positive selection (**Figures 5E** and **S32; Methods**). The prevalence of eQTLs across gene constraint and positive selection bins was further used as a reference (**Figure 5C**). Gene-level constraint was quantified using $s_{het}$, which estimates the strength of selection against heterozygous loss of gene function, with higher values indicating stronger evolutionary constraint.[19] Positive selection was assessed using branch-site random effects likelihood (BS-REL[20]), which models variation in the ratio of nonsynonymous to synonymous substitution rates (dN/dS) across sites and branches of a phylogeny to identify signatures of adaptive protein evolution.

Highly constrained genes were both depleted in eQTLs (OR between Q5 and Q1 of $s_{het} = 0.63$, Fisher’s exact $P = 9.3 \times 10^{-13}$) and sex-associated genes (OR = 0.55, Fisher’s exact $P = 1.6 \times 10^{-18}$) and enriched among age-associated genes (OR=1.72, Fisher’s exact $P = 4.3 \times 10^{-17}$) (**Figures 5C,** and **5E**), suggesting that the expression of essential genes is particularly susceptible to age-associated changes, likely due to the declining efficacy of purifying selection on regulatory alleles manifesting later in life.[21-23] Furthermore age-associated genes showed weak relationship with positive selection (**Figure S32A**), consistent with transcriptional ageing being unrelated to adaptive protein evolution.[23] In contrast, sex associated genes were enriched among rapidly evolving genes (OR between Q5 and Q1 of BS-REL = 1.93, Fisher’s exact $P = 1.6 \times 10^{-13}$, **Figure S32A**), suggesting that sex differences in immune gene expression may have been shaped by distinct evolutionary pressures in males and females. Together, these results reveal distinct evolutionary properties of age- and sex-associated transcriptional variation: age-associated changes preferentially occur in essential, evolutionary constrained genes, whereas sex-biased expression is predominantly found at less constrained, more rapidly evolving loci where sex-specific selective optima could drive divergence.

To assess whether the associations with constraint and positive selection depend on the directionality of age and sex effects, we repeated our analyses, splitting age- and sex-associated genes by direction (e.g., higher expression in younger versus older individuals). While we observed no difference between age-increasing and age-decreasing genes, both showing a consistent enrichment among more constrained genes and little relationship with positive selection (**Figures S32B** and **C**), the relationship of sex-biased genes with constraint displayed a pronounced directionality bias. Male-biased genes were markedly enriched among the least constrained loci (OR between Q1 and Q5 of $s_{\text{het}} = 1.93$, $P = 5.7 \times 10^{-17}$), whereas female-biased genes showed a weaker, non-monotonic relationship with constraint (**Figure S32D**). In contrast, rapidly evolving genes were enriched in both male- and female-biased genes (OR between Q5 and Q1 of BS-REL = 1.52 and 2.05, respectively, Fisher’s exact $P = 2.2 \times 10^{-5}$ and $5.2 \times 10^{-10}$, **Figure S32E**). This suggests that male-biased regulation is more prevalent but less tolerated than female-biased regulation at highly constrained genes. We therefore asked whether androgen signaling might contribute to this pattern. Hallmark androgen-response genes (MSigDB M5908) were not enriched among unconstrained loci but were instead significantly depleted from the least constrained genes (OR = 0.33, Fisher’s exact $P = 0.009$, **Figure S32F**). Hallmark androgen-response genes were also not enriched among male-biased genes (Fisher’s exact $P = 0.225$). Thus, the canonical androgen-response transcriptional program does not appear to account for the preferential depletion of male-biased genes at highly constrained loci. This depletion may instead reflect a broader constraint on male-biased regulation at dosage-sensitive genes, although the underlying mechanism remains to be determined.

#### Note S15: Testing Medawar’s hypothesis from age-dependent regulatory effects

Age-dependent molQTLs offer an opportunity to test a prediction of Medawar's hypothesis of aging,[24] which posits that selection is less efficient at purging deleterious variants whose effects arise later in life, allowing such variants to accumulate. We therefore asked whether this principle extends to age-depending regulatory variation at genes otherwise subject to strong evolutionary constraint, by examining the relationship between gene constraint ($s_{\text{het}}$)[25] and molQTLs (**Methods**). Gene constraint was negatively correlated with both the probability of harboring at least one molQTL and the number of molQTLs per gene (**Figure 5C**), indicating that highly constrained genes are generally depleted of common regulatory variation.[26,27]

To directly test whether age-dependent genetic effects are enriched in constrained genes, we estimated the proportion of true non-null G×age associations ($\pi_1$) across all cell-type, condition, and molQTL groups, either using a fixed-threshold method ($\lambda = 0.5$, following Storey's original recommendation[28]) or a natural cubic spline method that fits $\pi_0(\lambda)$ across a range of $\lambda$ values (0.05–0.90) and evaluates at the stable tail, with confidence intervals derived from 500 bootstrap iterations. Across all analytical configurations — aggregating globally across all cell types and conditions, stratifying by condition, or grouping cell types by lineage — we found no consistent enrichment of G×age associations among constrained relative to non-constrained genes, regardless of whether the fixed ($\lambda = 0.5$) or spline $\pi_1$ estimator was used. To avoid inflation of $\pi_1$ estimates due to genes harboring multiple independent signals — which we confirmed to be more frequent in non-constrained genes, consistent with the action of natural selection depleting regulatory variation at essential genes[26,27] — we repeated the analyses based on a single representative lead SNP per gene for each molQTL type, either by selecting the SNP with the highest mean absolute effect size ($|\beta|$) averaged across all cell types and conditions, or by selecting a SNP at random. Both strategies yielded concordant results and supported similar proportions of G×age interactions in constrained and non-constrained genes, indicating that our conclusions were unaffected by the lower number of molecular QTL among constrained genes, nor the specific molecular QTL used to assess the occurrence of G×age interactions at each gene.

These results indicate that genes under strong purifying selection do not exhibit a detectable enrichment of age-dependent modulation of their cis-regulatory genetic effects, providing limited support for the extension of Medawar’s hypothesis to late-acting regulatory variation at highly constrained genes. However, our results do not preclude the possibility that such a pattern may emerge from trans-regulatory genetic effects or weaker G×age interactions that we are underpowered to detect.

### Supplementary Figures

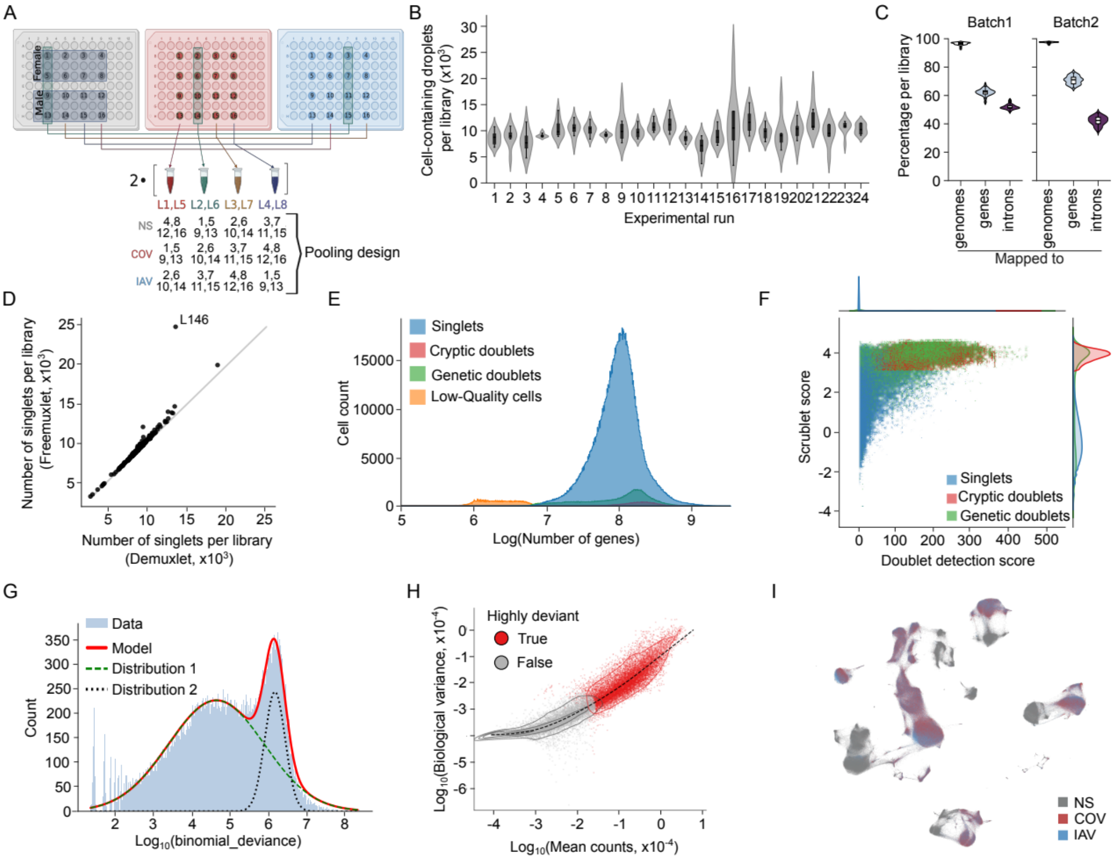



**Figure S1. Quality control and processing of scRNA-seq data**

(A) Overview of experimental design. During each run, PBMCs from 16 donors (numbered 1 to 16) were processed in three different sets of experimental conditions (colored plates), and the resulting samples were split into four pools of 12 samples (four non-stimulated, NS; four influenza A virus-stimulated, IAV; and four SARS-CoV-2-stimulated, COV). Each pool was then processed in two independent libraries to increase the number of cells per sample (eight libraries in total, each containing 12 samples). Created with Biorender.com

(B) Distribution of cell-containing droplets recovered per library ($\times\ 10^3$) across experimental runs. Violin plots are shown with embedded boxplots indicating medians and interquartile ranges.

(C) Percentage of sequencing reads per library mapping to genomic, genic, and intronic regions, split across experimental batches (Batch 1 and Batch 2).

(D) Concordance of singlet calls per library ($\times\ 10^3$) between genotype-based demultiplexing methods (Demuxlet versus Freemuxlet). The reference line indicates $1:1$ equivalence. Library L146 is highlighted and was removed from the analyses.

(E) Histogram of cell counts across total detected genes ($\log$-scaled) categorized by quality filtering status, highlighting singlets, cryptic doublets, genetic doublets, and filtered low-quality cells.

(F) Scatter plot and marginal density distributions comparing log-transformed Scrublet scores against Doublet detection scores to distinguish singlets, cryptic doublets and genetic doublets.

(G) Bimodal mixture model fit of binomial deviance scores ($\log_{10}$-transformed) used for highly variable gene selection (data histogram in light blue; fitted model shown by the red line; individual component distributions in green and black dashed lines).

(H) Relationship between $\log_{10}$ mean expression counts and $\log_{10}$ biological variance per gene, validating selection of highly deviant genes (red points, True) against non-deviant genes (grey points, False).

(I) UMAP visualization colored by stimulation condition: non-stimulated (NS) in grey; SARS-CoV-2-stimulated (COV) in red; Influenza A virus-stimulated (IAV) in blue.

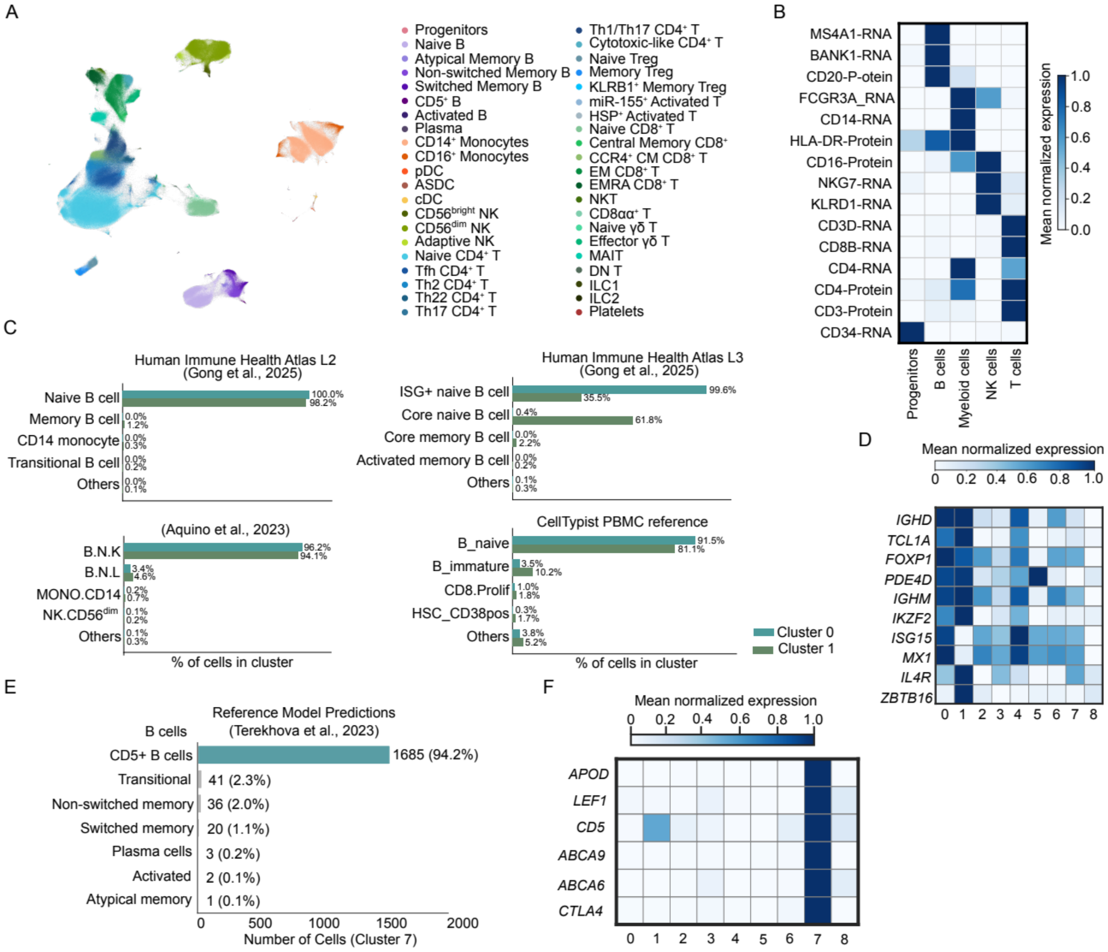


**Figure S2. Cell type annotation**

(A) UMAP visualization of the dataset after Harmony correction across experimental conditions colored by annotated cell types.

(B) Heatmap displaying expression levels of key lineage-defining genes and surface CITE-seq antibody markers across major cell lineages (progenitors, B cells, myeloid cells, NK cells and T cells) used for initial top-down meta-clustering.

(C) CellTypist model predictions for cells of clusters 0 and 1 (assigned as naive B cells) comparing automated label assignments across independent reference datasets, including Human Immune Health Atlas L2/L3 (ref.[6]), Aquino et al. (2023)[3], and CellTypist PBMC reference[29].

(D) Expression heatmap of marker genes of resting and stimulated naive B cells across subclusters (0–8) within the B cell lineage.

(E) Validation of the annotation of a specific B cell subset (Cluster 7) showing the proportion of predicted cell identities mapped using reference predictions from Terekhova et al. (2023)[30], supporting the annotation of this cluster as $CD5^+$ B cells.

(F) Heatmap showing mean normalized expression profiles of representative marker genes of $CD5^+$ B cells (*APOD, LEF1, CD5*, *ABCA9, ABCA6* and *CTLA4*) across B cell subclusters (0–8).

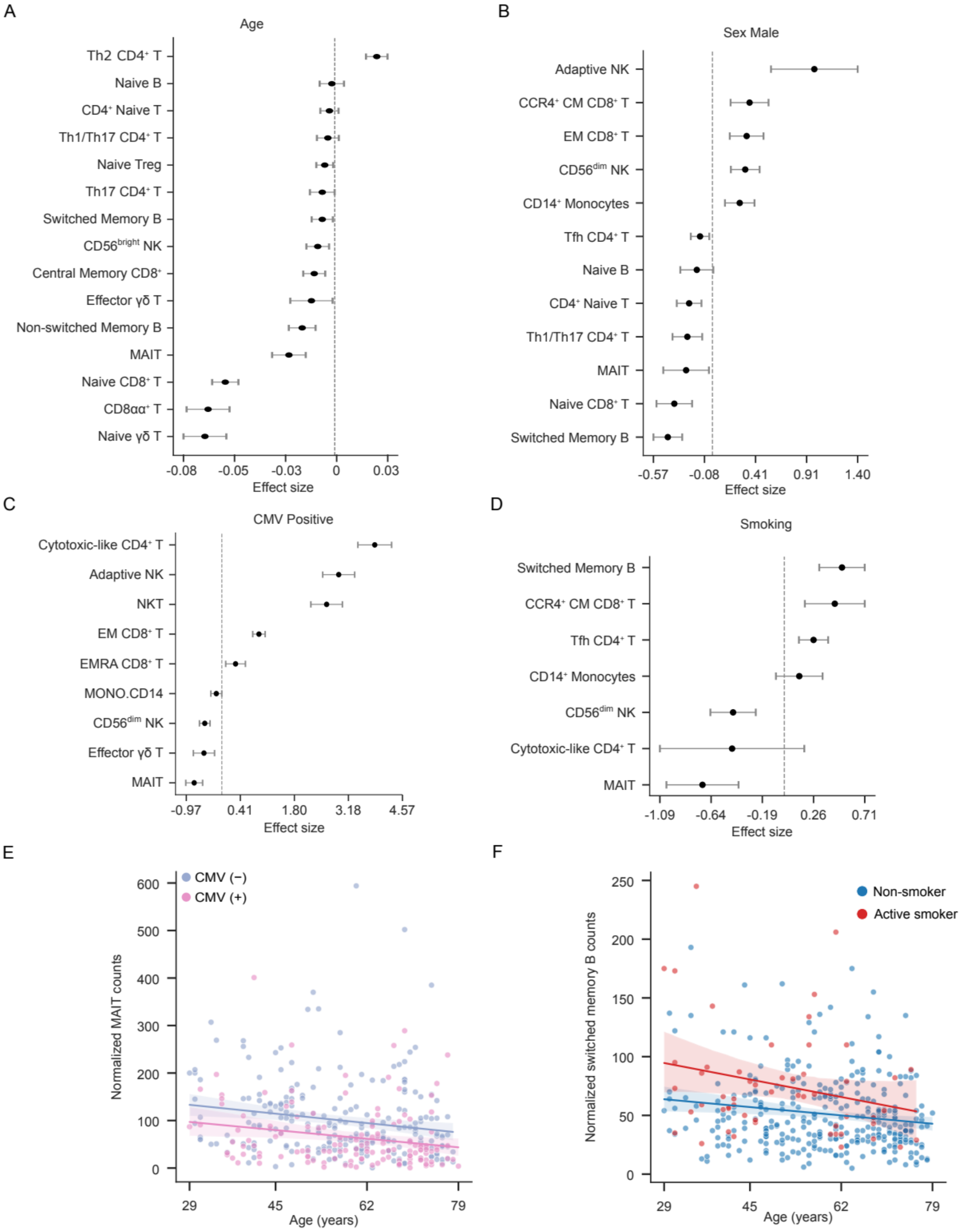


**Figure S3. Effect of age, sex, and environment on cell composition**
(A-D) Effect sizes from linear models fitted to log(normalized counts + 1) for each cell type, shown only for cell types with a significant effect in the scCODA compositional analysis. Points indicate estimated coefficients and horizontal lines show 95% CIs.
(A) Age effect sizes, interpreted as the change per 1-year increase in age.
(B) Sex effect sizes, representing the effect of male sex relative to female.
(C) CMV effect sizes, representing the effect of CMV-positive versus CMV-negative status.
(D) Smoking effect sizes, representing the effect of current active smokers versus nonsmokers.
(E,F) Examples for selected cell types, illustrating the impact of CMV serostatus (E) and smoking status (F) on normalized counts across age. Dots represent individual donors; solid

lines and shaded areas represent linear regression fits and their 95% confidence intervals, respectively.

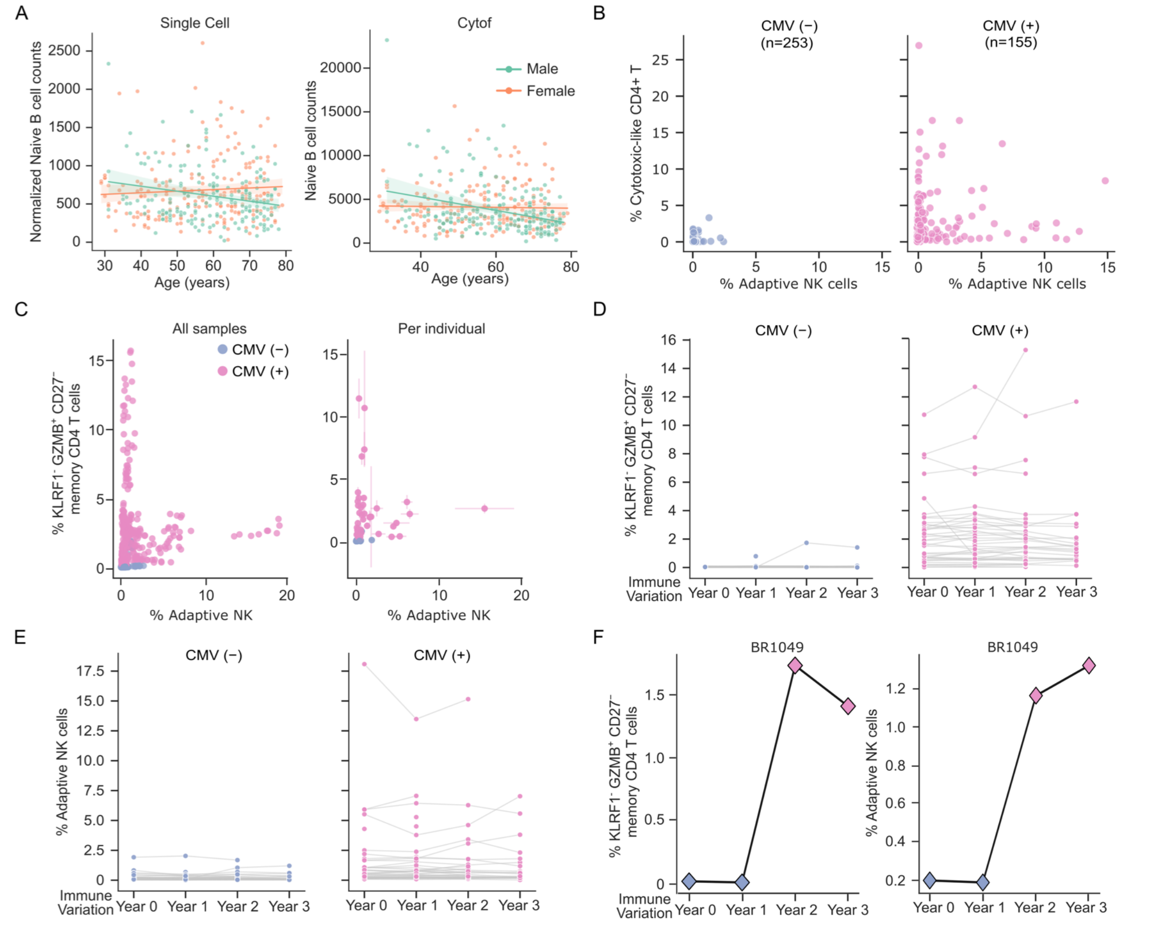


**Figure S4. Validation of Age × Sex interactions and CMV-associated effector remodeling**

(A) Age-by-sex interaction in naïve B cell abundance measured by single-cell RNA-seq (left) and flow cytometry (right). Counts are shown for each individual as a function of age, stratified by sex (male, green; female, orange), with sex-specific regression lines and 95% CIs.

(B) Scatter plot of the percentage of adaptive NK cells (relative to total NK cells) and $CD4^+$ cytotoxic-like T lymphocytes (relative to total $CD4^+$T cells) in the single-cell dataset, stratified by cytomegalovirus serostatus (CMV-negative, left blue; CMV-positive, right pink).

(C) Validation of CMV-associated effector remodeling in an independent cohort (Human Immune Health Atlas)[6]. Percentages of $KLRF1^-$ $GZMB^+$ $CD27^-$ memory $CD4^+$ T cells and adaptive NK cells (relative to total $CD4^+$ T cells and total NK cells, respectively) are shown per individual sample (one dot per individual and time point, left), or aggregated across all time points (showing the mean ± SD for each individual, right). Dots are colored by the CMV serostatus of the individual (purple: $CMV^-$, pink: $CMV^+$).

(D-E) Longitudinal variation in the percentage of CMV-associated effector cells in the Human Immune Health Atlas[6]. Percentages of $KLRF1^-$ $GZMB^+$ $CD27^-$ memory $CD4^+$ T cells (D) and adaptive NK cells (E) are shown per individual sample (one line per individual across time points), split by CMV serostatus.

(F) Longitudinal variation in the percentages of $KLRF1^-$ $GZMB^+$ $CD27^-$ memory $CD4^+$ T cells (left) and adaptive NK cells (right) in a CMV seroconverted individual in the Human Immune Health Atlas cohort[6].

(D-F) Dots are colored by the CMV serostatus of the individual (purple: $CMV^-$, pink: $CMV^+$).

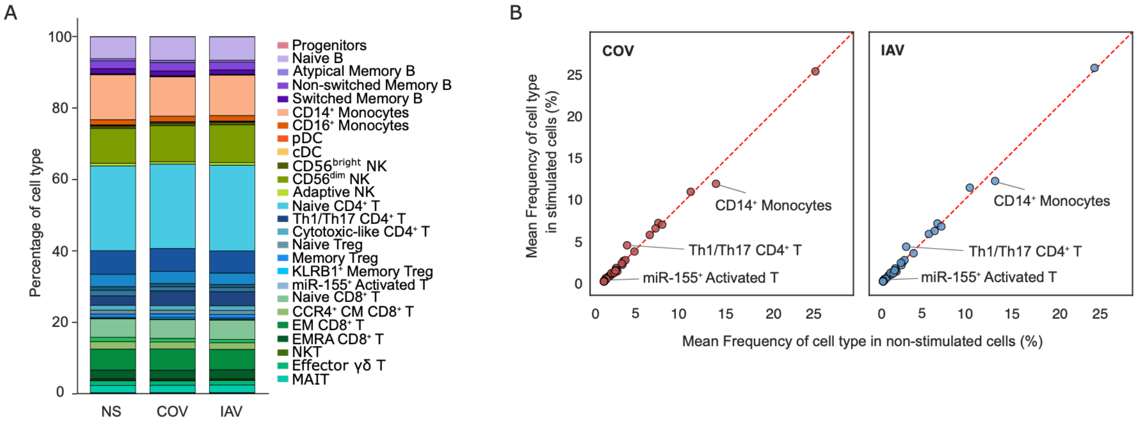


**Figure S5. Cell type composition remains largely stable upon viral stimulation**

(A) Mean cell-type composition across non-stimulated (NS), influenza A virus (IAV), and SARS-CoV-2 (COV) conditions. Stacked bars show the mean percentage of each annotated cell type across donors within each condition, with colors indicating cell type identity.

(B) Comparison of cell type proportions between the non-stimulated (NS) condition and either SARS-CoV-2 (COV, left) or influenza A virus (IAV, right) stimulation. Each point represents one cell type, with coordinates corresponding to its mean percentage across donors in the two conditions; the red dashed line indicates equal proportions. Selected cell types with marked change after stimulation are labeled.

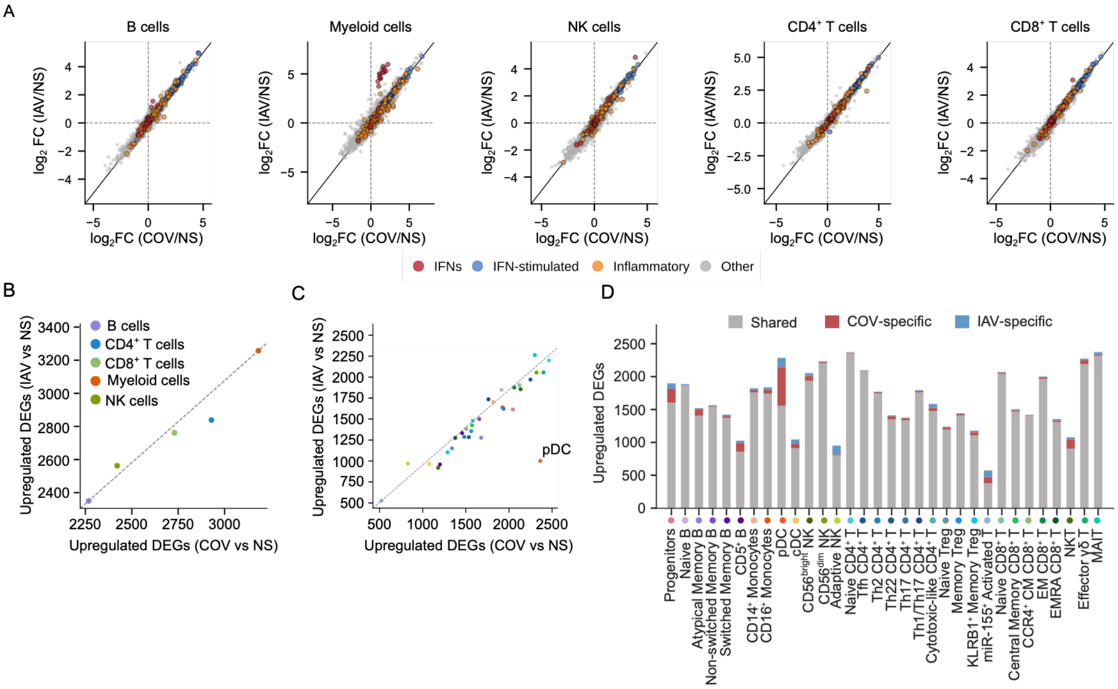


**Figure S6. Comparison of transcriptional responses to IAV and SARS-CoV-2 stimulation across immune lineages**

(A) Scatter plots of $\log_2$ fold changes in gene expression upon IAV and COV stimulation for five major immune lineages (B cells, myeloid cells, NK cells, $CD4^+$ T cells and $CD8^+$ T cells). Each point represents a gene, colored by functional category: Interferons (IFN) in red, IFN-stimulated genes in blue, inflammatory genes in yellow, and others in grey.

(B,C) Scatter plots of the number of upregulated genes per immune lineage (B; FDR $< 0.05$, $\log_2$FC $> 0.5$) or cell type (C; FDR $< 0.05$, $\log_2$FC $> 0.3$) in response to COV or IAV stimulation. Each point represents one lineage (B) or cell type (C), and the dashed line indicates equal numbers of DE genes in both conditions.

(D) Number of upregulated genes (FDR $< 0.05$, $\log_2$ FC $> 0.3$) per cell type in response to viral stimulation, partitioned by stimulus specificity. Genes are classified as shared (grey) if they are significantly upregulated in both conditions (FDR $< 0.05$ in at least one condition and $P < 0.05$ in the other). Genes are classified as COV-specific or IAV-specific if they are significantly upregulated in that condition (FDR $< 0.05$) and show no evidence of upregulation in the other ($P > 0.05$).

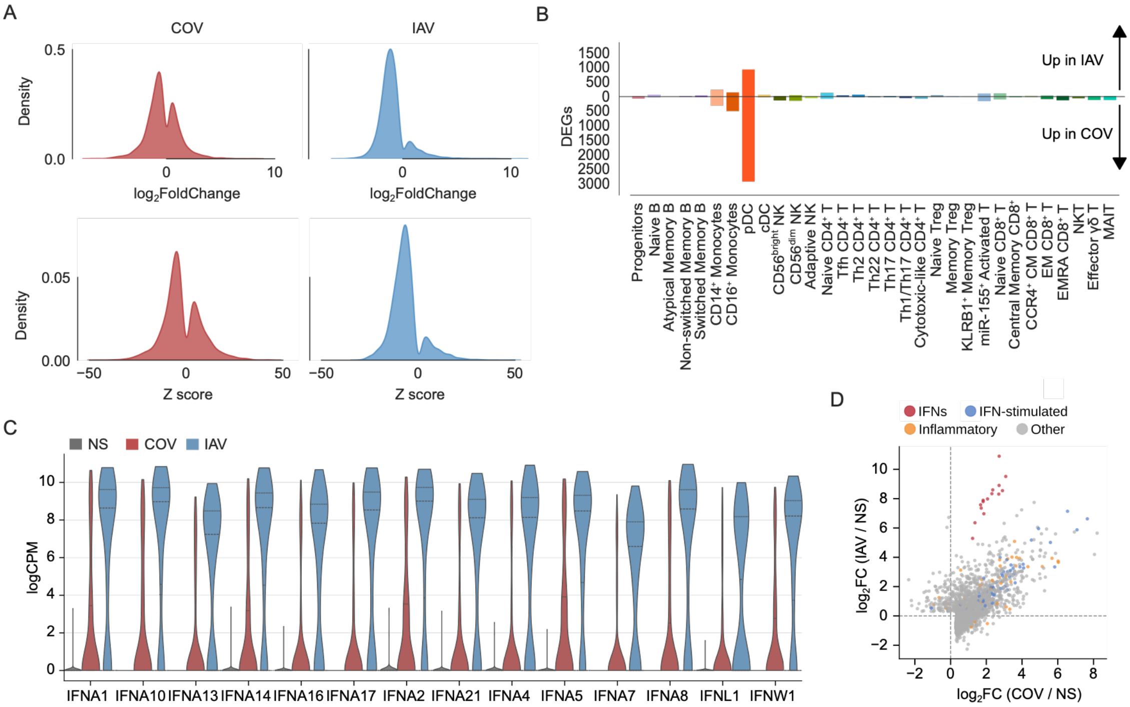


**Figure S7. Plasmacytoid dendritic cells display virus-specific responses to stimulation**

(A) Density distributions of $log_2$ FC(upper panels) and *Z*-scores (lower panels) associated with plasmacytoid dendritic cell (pDC) responses to COV (left, red) or IAV (right, blue) stimulation.

(B) Number of differentially expressed genes between COV and IAV stimulation across cell types. Bars show the number of genes with higher expression in IAV than COV (positive values) and the number of genes with higher expression in COV than IAV (negative values), restricted to genes with $|log_2FC| > 0.5$ and FDR $< 0.05$.

(C) Expression of type I IFNs in pDCs. For each IFN gene, violin plots show the distribution of logCPM in pDCs from the NS, COV and IAV conditions.

(D) Comparison of $log_2$FC in gene expression of pDCs upon stimulation with COV or IAV. Each point represents an upregulated response gene colored by functional category. Only genes with $log_2FC > 0.3$ and FDR $< 0.05$ in at least one condition are shown.

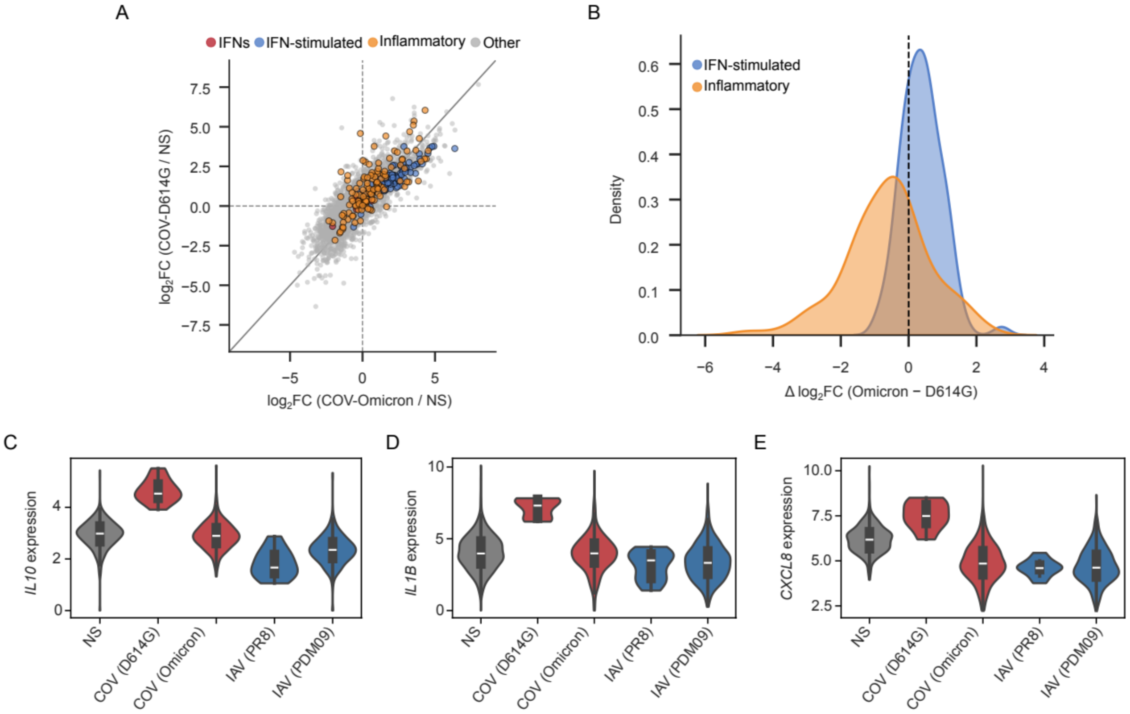


**Figure S8. Strain-specific transcriptional responses to SARS-CoV-2 in $CD14^+$ monocytes**

(A) Comparison of $log_2$ fold changes ($log_2$FC) in gene expression of $CD14^+$ monocytes upon stimulation with either the early D614G (GE1973) strain or Omicron (BA.5) strain of SARS-CoV-2. Each point represents a gene; the diagonal line indicates equal responses to both strains. Colors indicate functional categories: Interferons (IFN) in red, IFN-stimulated genes in blue, inflammatory genes in yellow, and others in grey.

(B) Distribution of differences in $log_2$FC between the response to D614G and Omicron strains associated with either inflammatory (yellow) or IFN-stimulated genes (blue)

(C-E) Examples of strain- and condition-specific gene expression. Violin plots show scran-normalized expression levels of selected inflammatory genes *IL10* (C), *IL1B* (D), and *CXCL8* (E) across non-stimulated (NS, merged from the two experiments), SARS-CoV-2 (GE1973 and Omicron strains), and IAV (PR8 and PDM09 strains) conditions in $CD14^+$ monocytes.

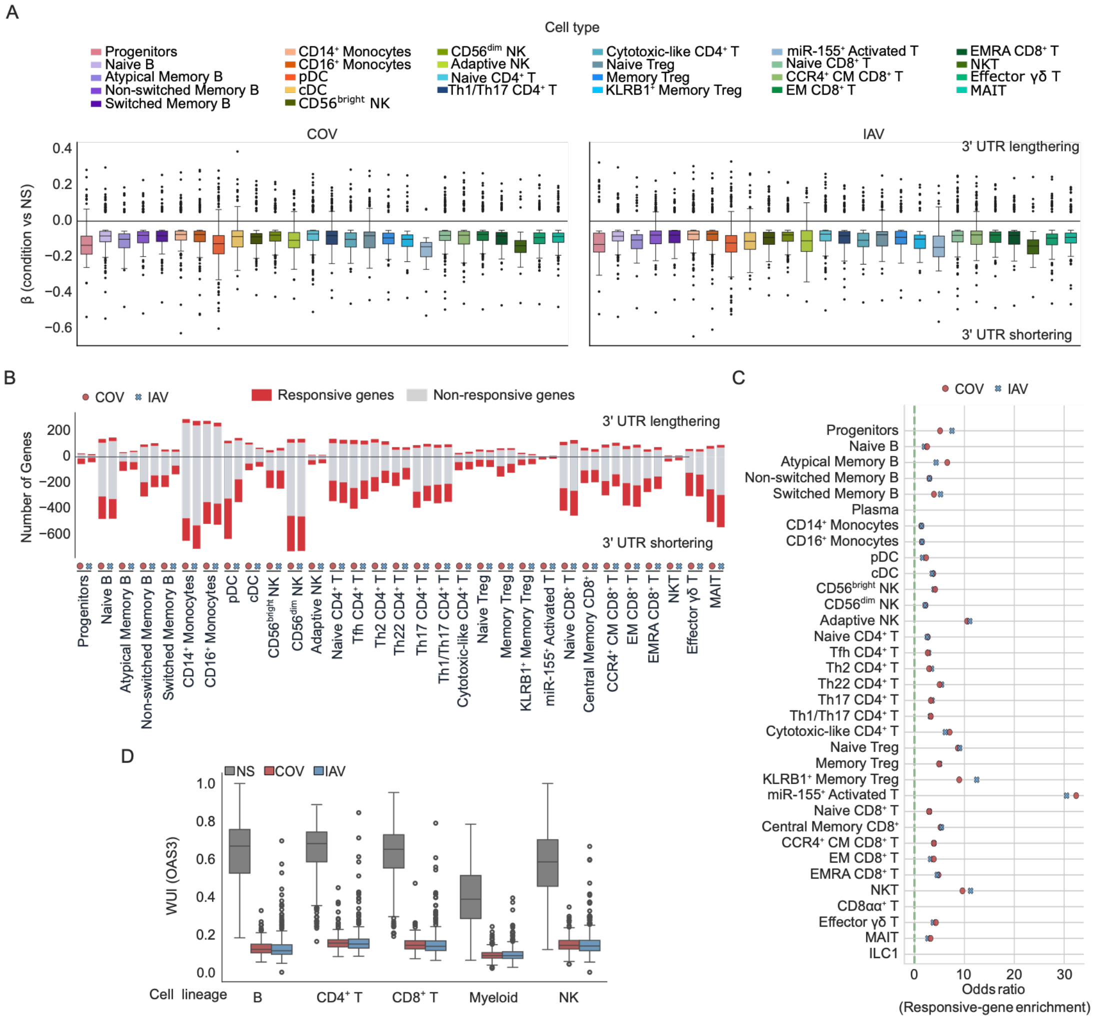


**Figure S9. Viral stimulation triggers shortening of 3’ UTRs at virus-induced genes**

(A) Boxplots showing the distribution of regression coefficients ($\beta$) comparing weighted 3′ UTR index (WUI) values per gene between stimulated conditions and non-stimulated (NS) controls (*left:* COV; *right:* IAV) (FDR $< 0.05$, $|\beta| > 0.05$). Negative $\beta$ values indicate 3′ UTR shortening upon viral stimulation across annotated cell types.

(B) Number of genes displaying significant 3′ UTR lengthening ($\beta > 0$, top) or shortening ($\beta < 0$, bottom) across cell types in response to COV and IAV stimulation. Bars are colored by response status: red indicates response genes (upregulated upon stimulation), and grey indicates non-response genes (FDR $< 0.05$, $|\beta| > 0.05$).

(C) Enrichment (odds ratios) of stimulation-responsive genes among genes displaying significant change in WUI (FDR $< 0.05$, $|\beta| > 0.05$), for each cell type and stimulation condition (red: COV, blue: IAV).

(D) Distribution across major immune cell lineages of *OAS3* WUI values in the non-stimulated (grey), COV (red) and IAV (blue) conditions. WUI values range from 0 (exclusive short isoform usage) to 1 (exclusive long isoform usage).

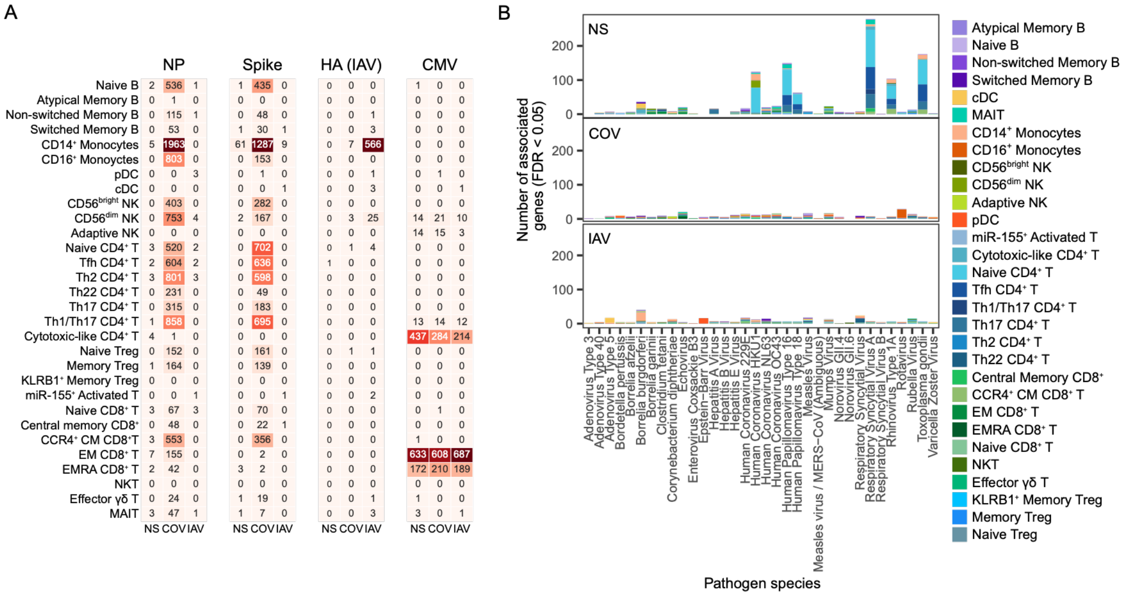


**Figure S10. Prior pathogen exposure shapes baseline expression and responses to viral stimulation**

(A) Heatmaps displaying the number, across cell types and stimulation conditions (NS, COV, IAV), of genes significantly associated (FDR < 0.05) with titers of four antibodies: SARS-CoV-2 Nucleocapsid (NP), SARS-CoV-2 Spike RBD (Spike), Influenza A H1N1 hemagglutinin (HA), and cytomegalovirus (CMV). Results are derived from separate single-covariate models for each antibody without cross-correction, adjusted for age, sex, and batch effects.

(B) Number of significant associations (gene-cell type pairs, FDR < 0.05) with antibody titers against 33 pathogen species, across the three stimulation conditions. Color coding reflects the cell type where each association was observed.

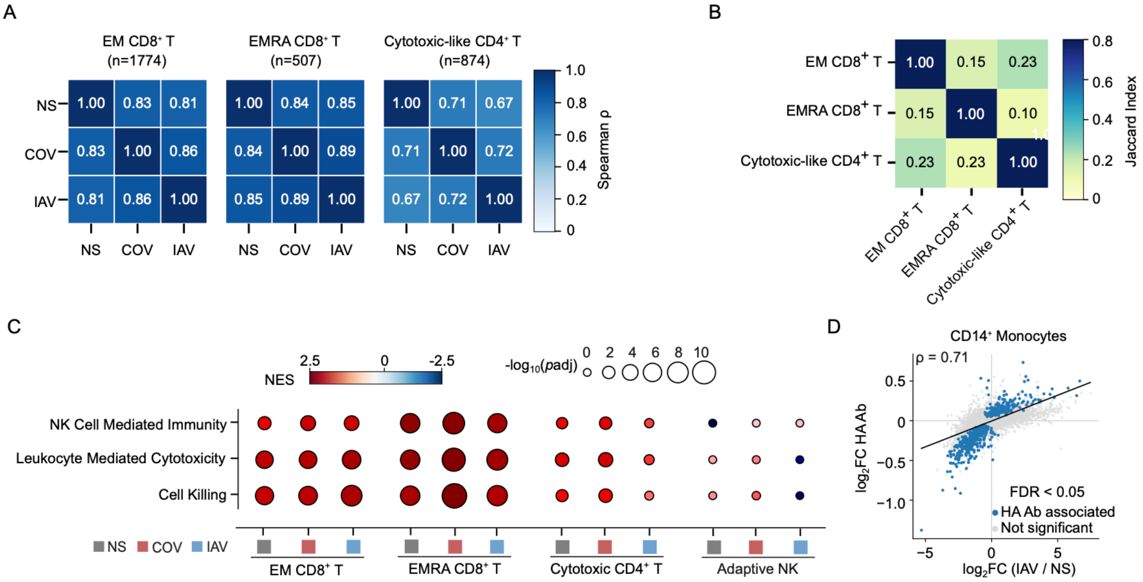


**Figure S11. Impact of prior CMV exposure on transcriptional profiles of cytotoxic cells**

(A) Correlation of CMV-associated effects on gene expression across conditions, shown for the three cell types most affected by CMV exposure.

(B) Overlap (Jaccard index) of CMV-associated genes across cell types.

(C) Enrichment of selected cytotoxic pathways among CMV-associated genes across cell types and conditions. For each pathway, cell type and condition, dot size reflects significance and color indicates the normalized enrichment score (NES)

(D) Scatter plot showing the correlation between gene-level $\log_2$ fold changes ($\log_2$FC) induced by IAV stimulation (x-axis) and associated with anti-HA antibody levels (y-axis) in IAV-stimulated $CD14^+$ monocytes. The black line indicates the linear regression fit, and Spearman’s correlation coefficient ($\rho$) is indicated. Blue points highlight genes significantly associated with anti-HA antibody levels ($FDR < 0.05$).

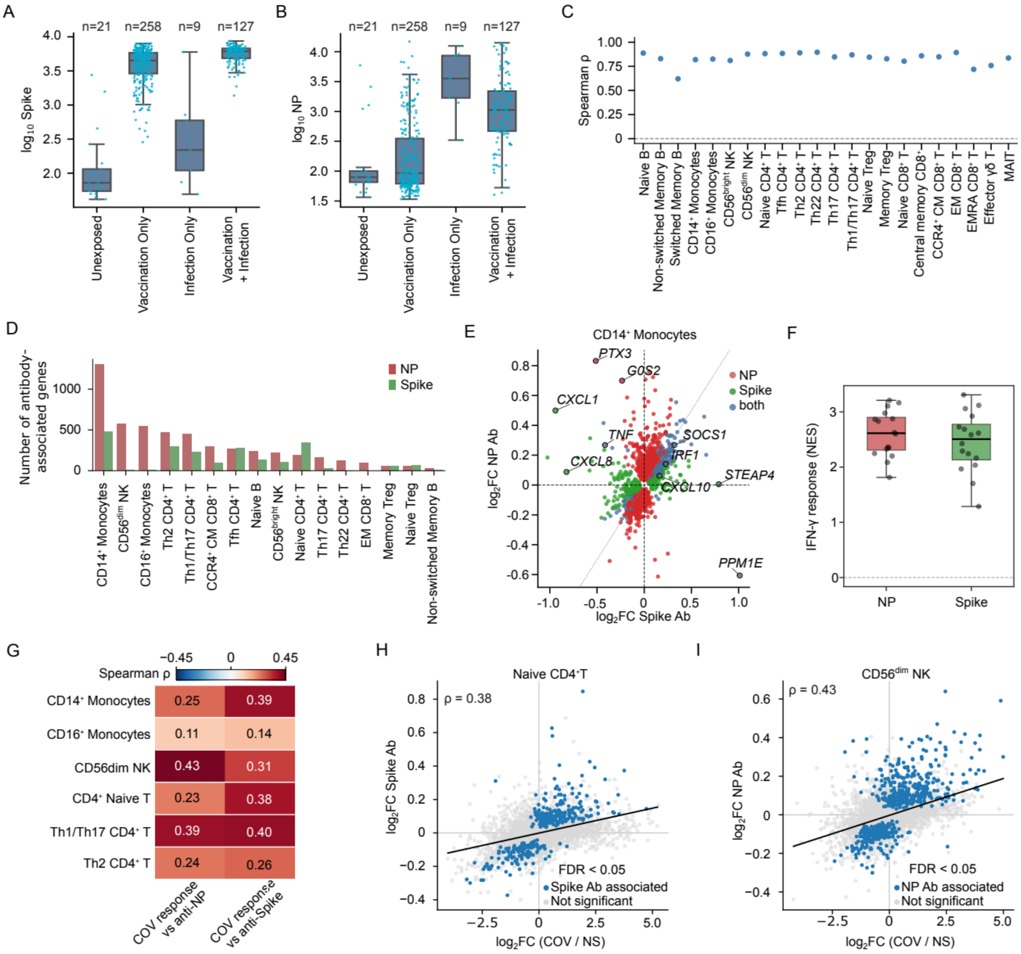


**Figure S12. Prior SARS-CoV-2 infection and vaccination are associated with shared immune transcriptional programs**

(A-B) Distributions of $\log_{10}$ antibody titers against the Spike receptor binding domain (Wuhan strain, A) and nucleocapsid protein (NP, Omicron strain, B), across groups of self-reported vaccination status and exposure (unexposed, vaccination only, infection only, vaccination + infection). Sample sizes ($n$) are indicated above each box plot.

(C) Spearman correlation coefficients ($\rho$) evaluating the relationship between $\log_2$ fold changes (LFC) in expression associated with NP or Spike antibodies across cell types. LFCs are derived from independent single-covariate models. Only cell types with >5 genes associated with either NP or Spike antibody titers are shown.

(D) Number of genes significantly associated (FDR < 0.05) with NP and Spike titers per cell type in the COV stimulation condition. Associations are derived from a joint statistical model incorporating both NP and Spike simultaneously as covariates, adjusted for age, sex, CMV status, and batch effects.

(E) Comparison of $\log_2$FC estimates associated with NP or Spike antibody titers, derived from the joint model including both antibody titers as predictors of gene expression in $CD14^+$ monocytes. Only genes showing a significant association (FDR < 0.05) with at least one antibody titer are included. Points are color-coded by significance status: Spike-only (red), NP-only (green), or both (blue).

(F) Box plot showing the distribution across cell types of normalized enriched scores (NES) from GSEA of Hallmark IFN-γ response pathway genes (MSigDB M5913) among genes associated with either NP or Spike-antibody titers (joint modeling of NP and Spike in the SARS-CoV-2-stimulated condition, one value per cell type).

(G) Spearman’s correlation coefficients ($\rho$) between gene-level $\log_2$ fold changes ($\log_2 FC$) induced by SARS-CoV-2 stimulation and those associated with antibody titers against NP or Spike, across the six cell types showing the strongest associations with antibody titers.

(H, I) Scatter plots showing the correlation between gene-level $\log_2 FC$ induced by SARS-CoV-2 stimulation (x-axis) and $\log_2 FC$ associated with antibody titers (y-axis) in the SARS-CoV-2-stimulated condition for (H) anti-Spike antibodies in naive $CD4^+$ T cells and (I) anti-NP antibodies in $CD56^{dim}$ NK cells. Black lines indicate linear regression fits, with Spearman’s correlation coefficients ($\rho$) indicated. Blue points highlight genes significantly associated with the corresponding antibody titers (FDR $< 0.05$).

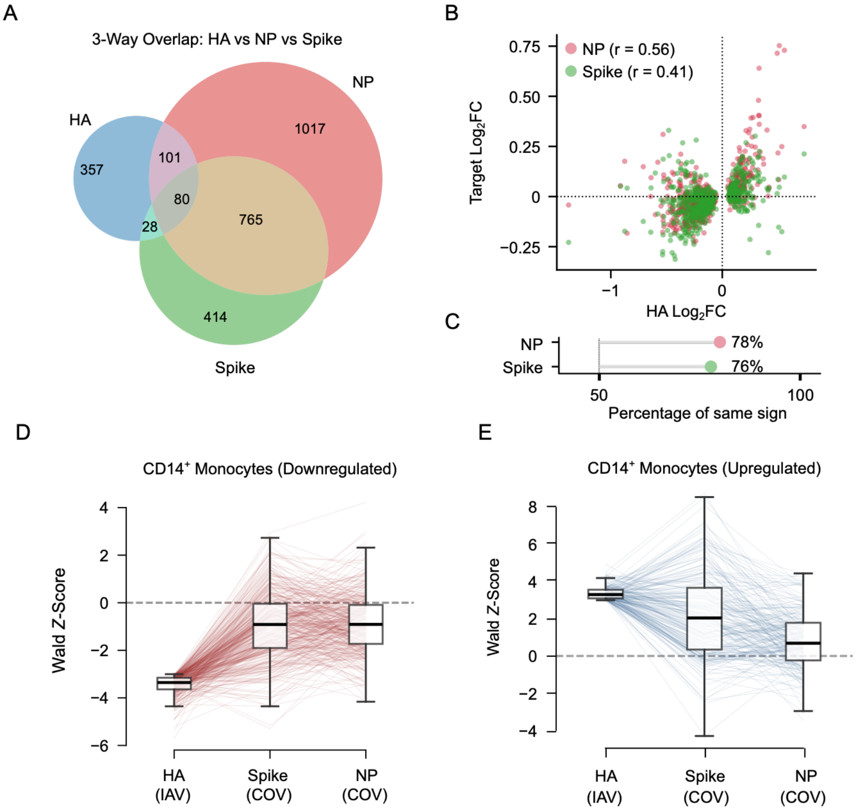


**Figure S13. Shared and virus-specific effects of IAV or SARS-CoV-2 exposure on homologous secondary responses**

(A) Overlap of genes significantly associated with prior exposure to IAV (HA) and SARS-CoV-2 (NP and Spike) in $CD14^+$ monocytes stimulated with each virus. Prior exposure to IAV is measured based on anti-HA antibody titers, while prior exposure to SARS-CoV-2 is measured separately for SARS-CoV-2 vaccination (anti-Spike antibody titers) or natural infection (anti-NP antibody titers).

(B) Comparison of effects ($\log_2$ fold changes) of prior exposure to IAV (measured by anti-HA antibodies, x-axis) and SARS-CoV-2 (anti-NP or anti-Spike antibodies, y-axis) on the $CD14^+$ monocyte response to homologous secondary stimulation, showing genes with FDR $< 0.05$ with HA (IAV).

(C) Directional concordance between the effect of prior exposure to IAV on the $CD14^+$ monocyte response to IAV and the effect of prior exposure to SARS-COV-2 (vaccination measured by spike antibodies, or natural infection measured by NP antibodies) on the response to SARS-CoV-2. Numbers indicate the percentage of IAV associated genes that show same direction of association in SARS-CoV-2 stimulated $CD14^+$ monocytes

(D, E) Distribution of *Z*-scores of genes associated with response to prior exposures in $CD14^+$ monocytes, showing all HA-associated genes upon IAV stimulation that are either downregulated (D) or upregulated (E), and showing the *Z*-scores of their association with Spike and NP in COV stimulation from the joint model. Lines trace the trajectory of individual genes.

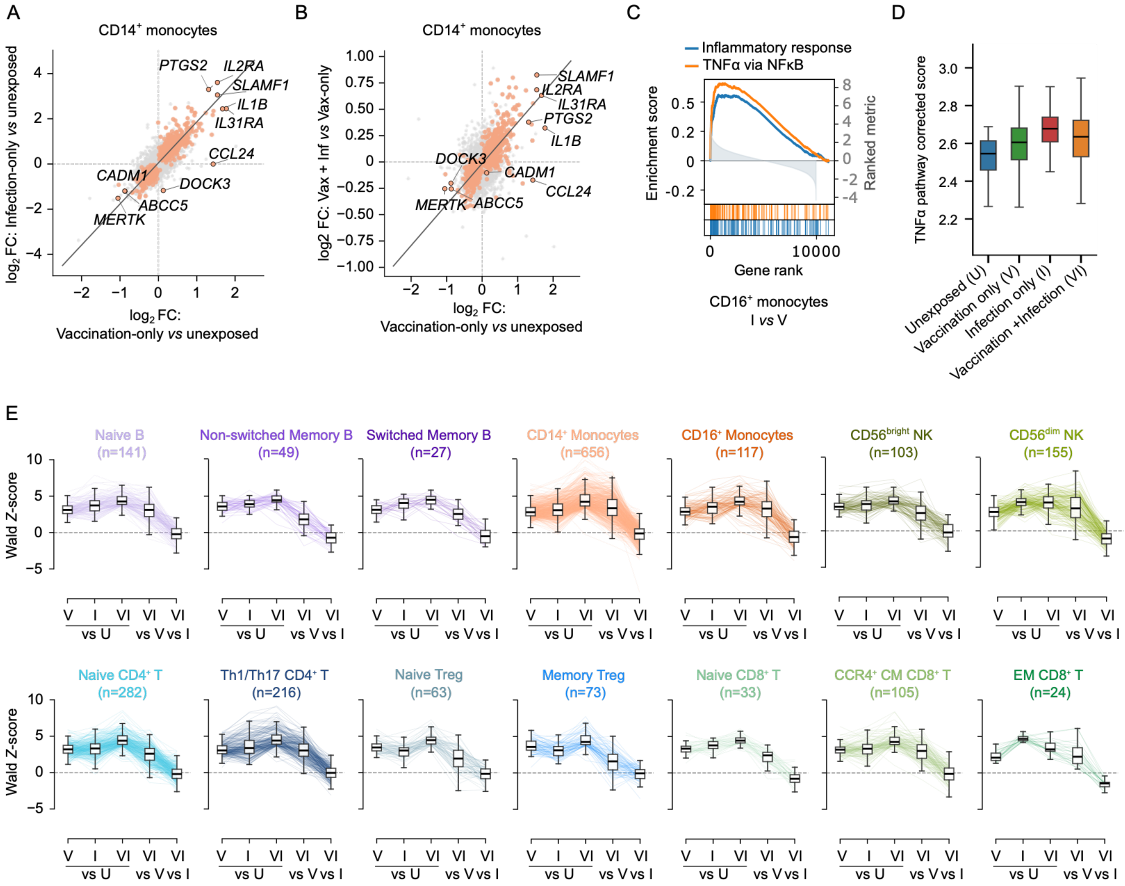


**Figure S14. Shared transcriptional associations with prior vaccination and infection across cell types**

(A) Comparison of $\log_2$ fold changes in $CD14^+$ monocyte gene expression associated with vaccination (vaccination-only versus unexposed) or natural infection (infection-only versus unexposed). The black line shows a linear regression fit with 95% confidence intervals.

(B) Same as (A), using vaccination-only versus vaccination + infection.

(C) Gene set enrichment plot comparing infection-only (I) versus vaccination-only (V) groups in $CD16^+$ monocytes for Hallmark Inflammatory Response (MSigDB M5932, blue) and MSigDB M5890 TNF$\alpha$ Signaling via NF$\kappa$B (orange) pathways. Vertical barcode lines at the bottom mark the position of pathway-member genes within the *Z*-score ranked gene list.

(D) Boxplots of per-donor batch-corrected expression scores for the TNF-$\alpha$ Signaling via NF-$\kappa$B pathway across unexposed (U), vaccinated-only (V), infected-only (I), and vaccinated and infected (VI) groups in $CD16^+$ monocytes. Boxes indicate the interquartile range (IQR; $25^{th}$ (Q1) to $75^{th}$ (Q3) percentiles, whiskers extend from Q1-1.5*IQR to Q3+1.5*IQR, outliers not shown).

(E) Comparison of the effects of vaccination and infection on cellular responses to SARS-CoV-2 across cell types. Shown are genes that respond significantly to either vaccination, infection (self-reported or asymptomatic) or both (FDR < 0.05). Boxplots show the distribution of *Z*-scores associated with five comparisons (vaccinated-only versus unexposed, infected-only versus unexposed, vaccinated and infected versus unexposed, vaccinated and infected versus vaccinated-only, vaccinated and infected versus infected-only). Lines trace the trajectory of individual genes across the five comparisons for genes upregulated by previous exposure to SARS-CoV-2. Each panel represents one cell type (numbers of upregulated genes are indicated).

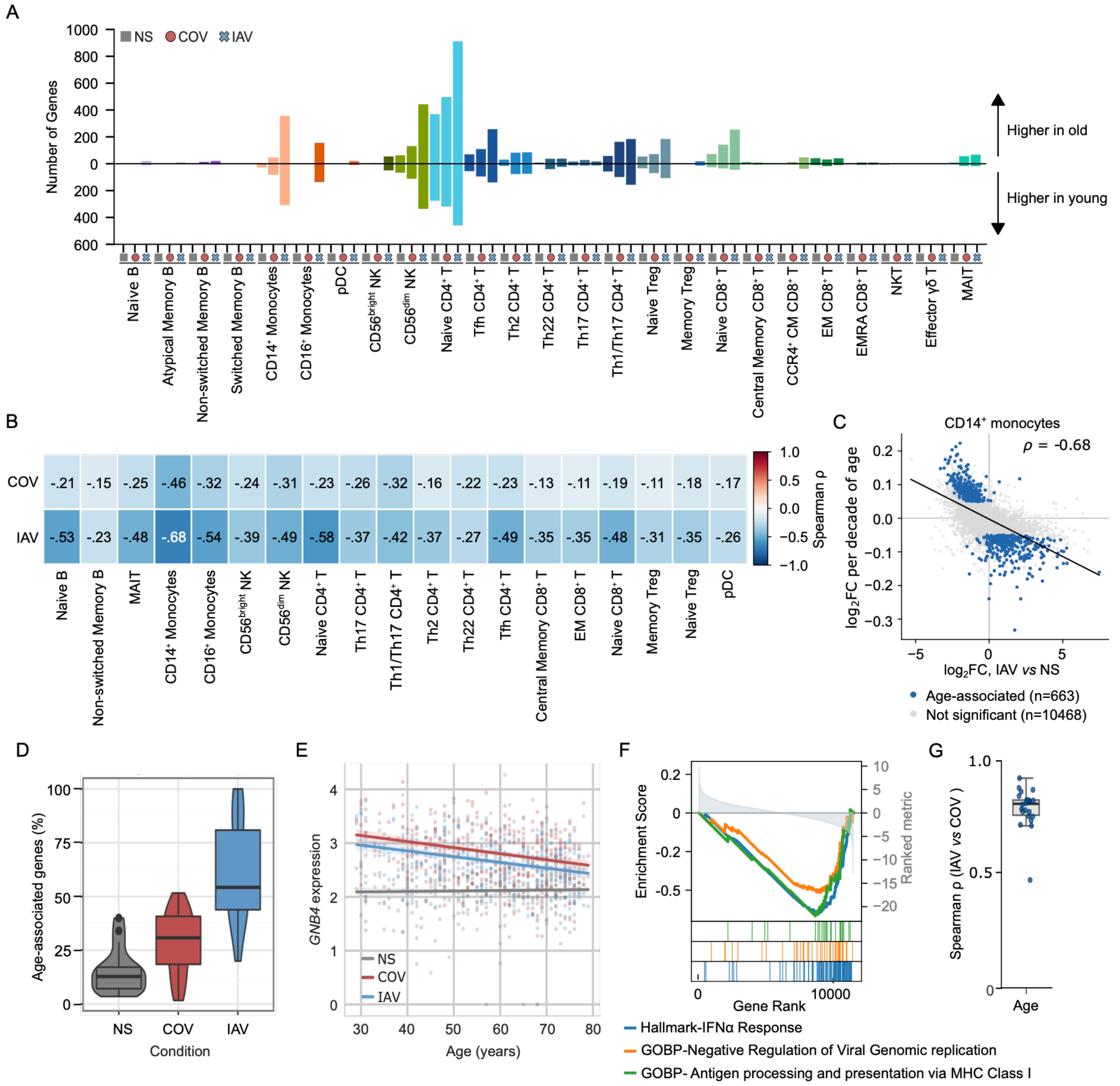


**Figure S15. Impact of age on the transcriptional landscape of PBMCs and antiviral responses**

(A) Number of age-associated genes per cell type and stimulation condition. Positive values denote genes with increased expression in older donors, whereas negative values reflect genes with increased expression in younger donors.

(B) Heatmap showing Spearman’s correlation coefficients ($\rho$) between gene-level transcriptional responses to SARS-CoV-2 or IAV stimulation (stimulated vs. non-stimulated $\log_2$FC) and age-associated $\log_2$FC in gene expression across cell types. Only cell types with at least 20 age-associated genes (FDR $< 0.05$ and $|\log_2\text{FC}| > 0.005$) in either condition are shown. Both conditions are displayed for each cell type. Numbers indicate Spearman’s $\rho$.

(C) Scatter plot showing the correlation between gene-level $\log_2$FC induced by IAV stimulation (x-axis) and age-associated $\log_2$FC in gene expression per decade (y-axis) in IAV-stimulated $CD14^+$ monocytes. The black line indicates the linear regression fit, with Spearman’s correlation coefficient ($\rho$) indicated. Blue points highlight genes significantly associated with age (FDR $< 0.05$ and $|\log_2\text{FC}| > 0.005$).

(D) Distribution across cell types of the proportion of age-associated genes detected in each stimulation condition.

(E) Expression of *GNB4* in naive $CD4^+$ T cells as a function of age and condition. Gene expression is shown as logCPM. Dots are colored by condition, with separate regression lines for each condition.

(F) Gene set enrichment plots for the Hallmark IFNα response (MSigDB M5911), Negative Regulation of Viral Genome Replication (GO:0045071), and MHC Class I Antigen Presentation (GO:0002474) among age-associated genes in naive $CD4^+$ T cells. Vertical barcode lines at the bottom mark the position of pathway-member genes within the *Z*-score ranked gene list. Negative enrichment scores indicate enrichment in younger individuals.

(G) Boxplot showing Spearman’s correlation coefficients of age effects ($\log_2$ fold-change) between influenza A virus (IAV) and SARS-CoV-2 (COV) stimulation across cell types for age-associated genes. Each point represents one cell type. Boxes bound the interquartile range (IQR; 25th to 75th percentiles, whiskers extend from Q1-1.5*IQR to Q3+1.5*IQR).

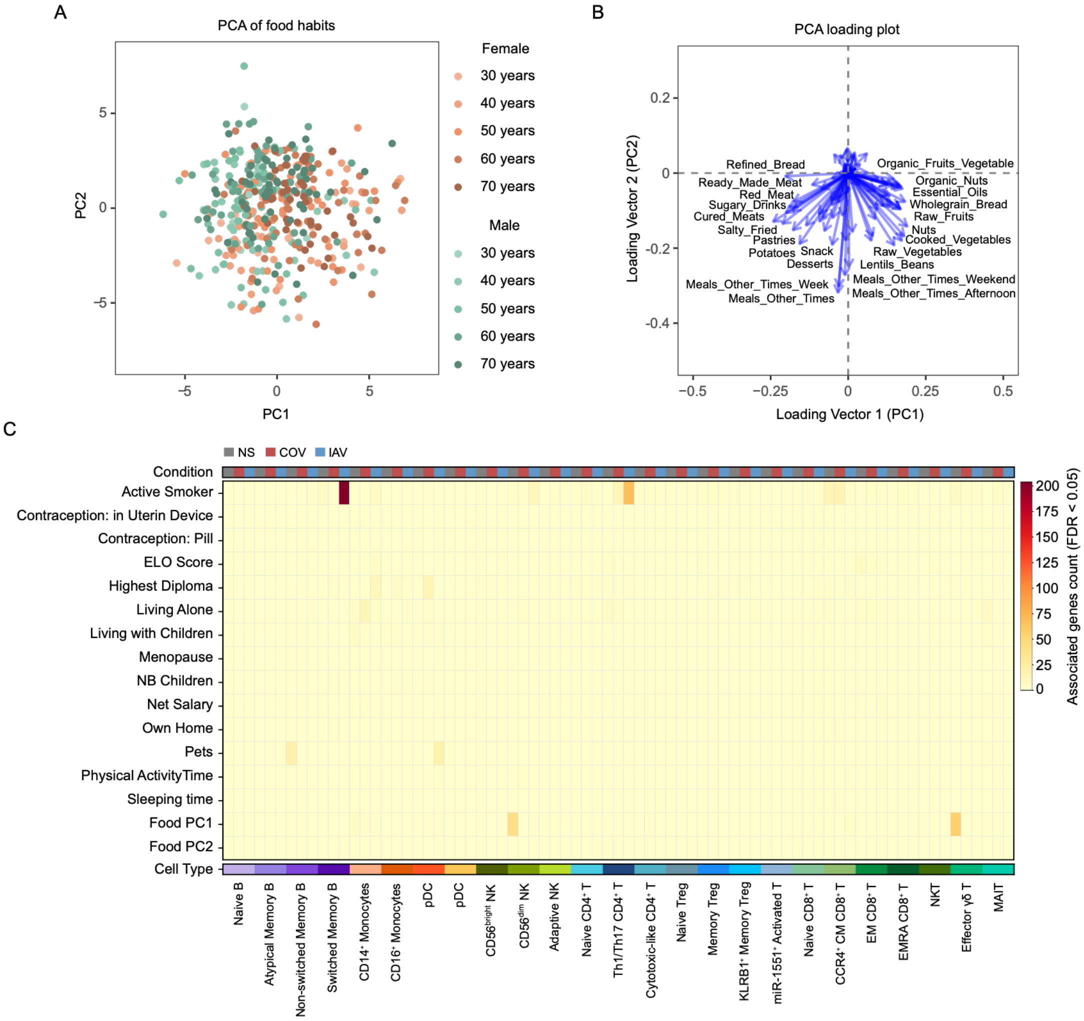


**Figure S16. Impact of lifestyle factors on the transcriptional landscape of PBMCs and antiviral responses**

(A) First two principal components (PCs) of ordinal-encoded dietary variables, colored by age and sex.

(B) Contribution of dietary habit variables to PC1 and PC2 (loadings). Each arrow represents a specific dietary variable. Names of dietary variables with high contributions are displayed.

(C) Heatmap displaying the number of genes significantly associated (FDR $< 0.05$) with various host demographic, lifestyle, and physiological variables (y axis) across distinct immune cell subsets and stimulation conditions (x axis). The bottom annotation bar denotes the cell type where associations are detected and the top annotations indicate the specific experimental condition (NS, COV, IAV). The color gradient indicates the total number of associated genes for each variable-cell type-condition combination, ranging from 0 (light yellow) to 200 (dark red).

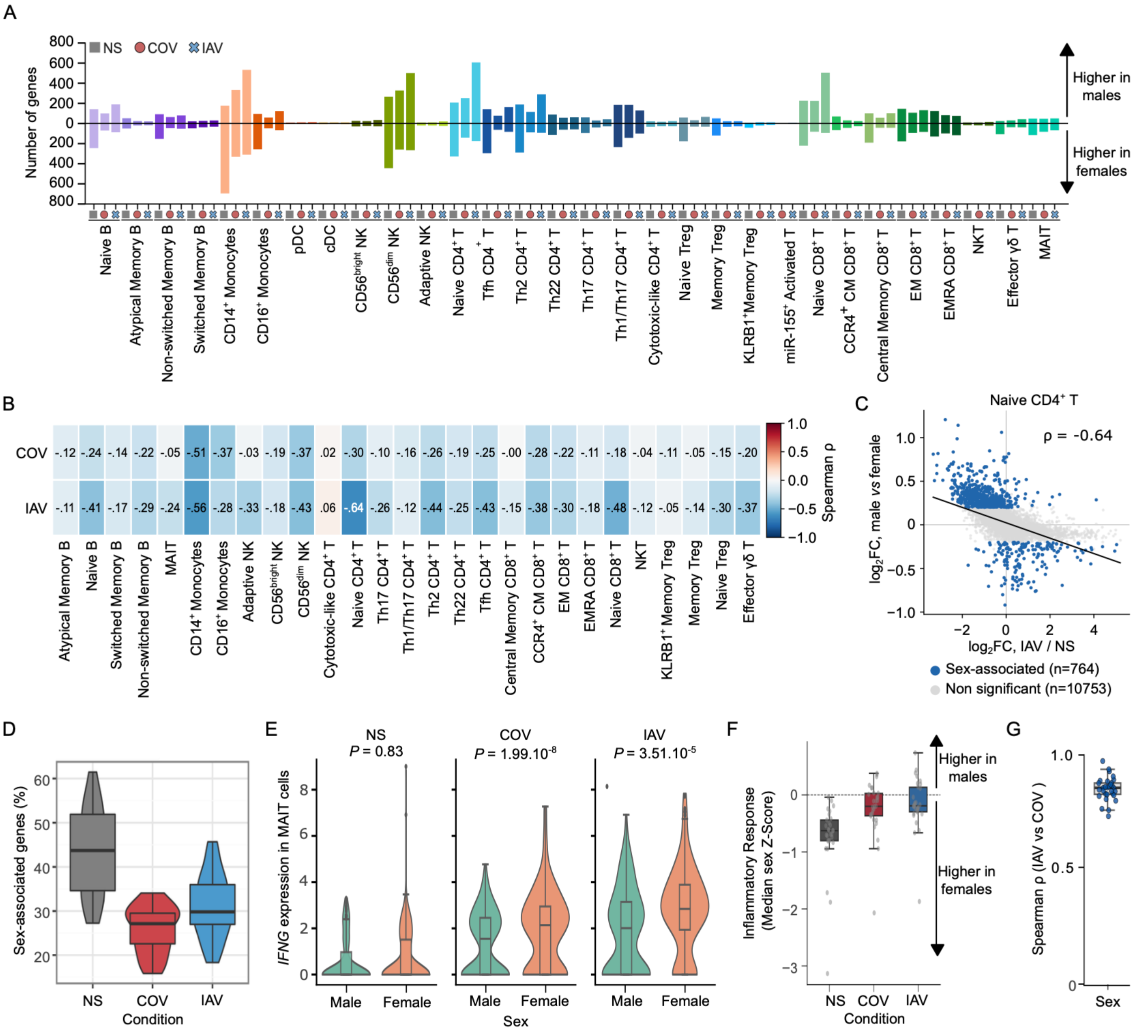


**Figure S17. Impact of sex on the transcriptional landscape of PBMCs and antiviral responses**

(A) Number of sex-associated genes per cell type and stimulation condition. Positive values denote genes with increased expression in males, whereas negative values reflect genes with increased expression in females.

(B) Heatmap showing Spearman’s correlation coefficient ($\rho$) between gene-level transcriptional responses to SARS-CoV-2 or IAV stimulation (stimulated vs. non-stimulated $log_2FC$) and sex-associated $log_2FC$ in gene expression across cell types. Only cell types with at least 20 sex-associated genes (adjusted $P < 0.05$ and $|log_2FC| > 0.2$) in either condition are shown. Both conditions are displayed for each cell type. Numbers indicate Spearman’s $\rho$.

(C) Scatter plot showing the correlation between gene-level $log_2FC$ induced by IAV stimulation (x-axis) and sex-associated $log_2FC$ in gene expression (y-axis) in IAV-stimulated naive $CD4^{+}$ T cells. The black line indicates the linear regression fit, with Spearman’s correlation coefficient ($\rho$) indicated. Blue points highlight genes significantly associated with sex (FDR $< 0.05$ and $|log_2FC| > 0.2$).

(D) Distribution across cell types of the percentage of all sex associations detected in each stimulation condition.

(E) Expression of *IFNG* in MAIT cells as a function of sex and stimulation condition. Gene expression is shown as logCPM. Violin plots are color-coded by sex and show the density of expression values in each group. DESeq2 *P*-values for sex-associated effects are displayed.

(F) Median sex-associated *Z*-score across genes belonging to the Hallmark inflammatory response (MSigDB M5932) gene set, across cell types and stimulation conditions. Each point represents one cell type within a single condition. Negative *Z*-scores indicate higher expression in females.

(G) Boxplot showing the distribution of Spearman’s correlation coefficients of sex effects ($\log_2$ fold changes) between influenza A virus (IAV) and SARS-CoV-2 (COV) stimulation across cell types for sex-associated genes. Each point represents one cell type.

(D-F) Boxes bound the interquartile range (IQR; 25th to 75th percentiles, whiskers extend from Q1-1.5*IQR to Q3+1.5*IQR).

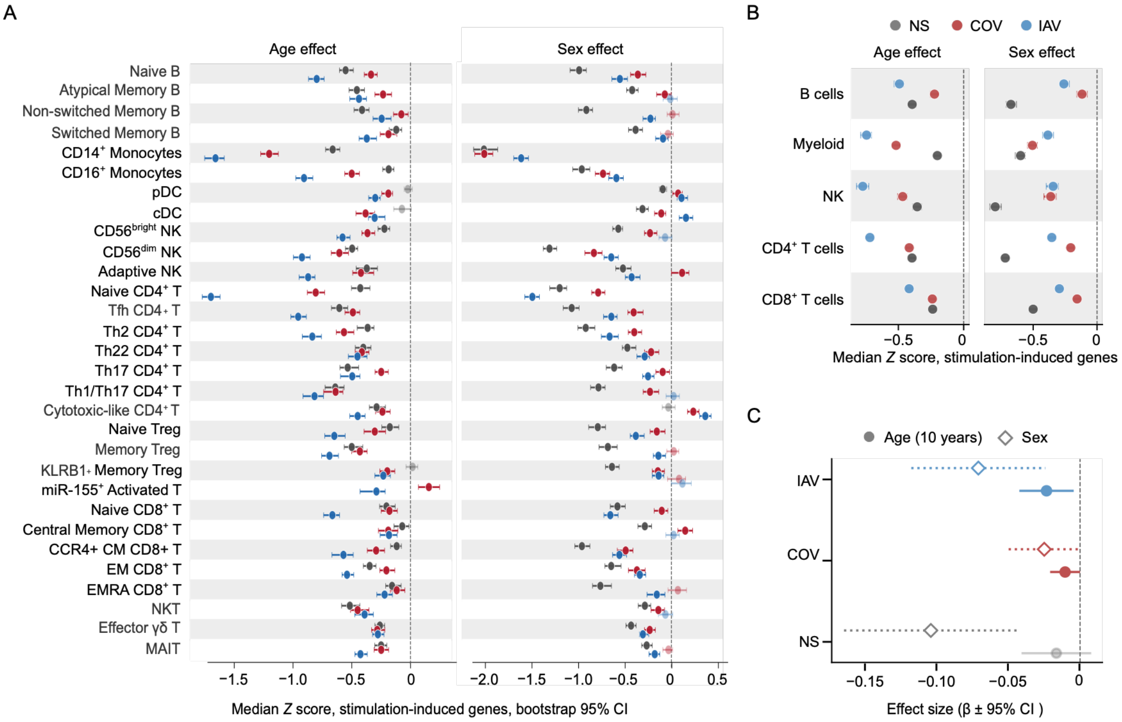


**Figure S18. Effects of age and sex on virus-induced transcriptional programs**

(A) Median Wald *Z*-score of the age effect (left) and sex effect (right) among genes upregulated upon stimulation (stimulation-induced genes, FDR $< 0.05$, log2FC $> 0.3$) for each cell type and stimulation condition. Points show the median *Z*-score across stimulation-induced genes, and horizontal lines indicate bootstrap 95% CIs (2,000 resamples). Points are shown at reduced opacity when the CI overlaps zero. Cell types with fewer than 15 stimulation-induced genes were excluded. Positive age-effect *Z*-scores indicate higher expression in older donors, and positive sex-effect *Z*-scores indicate higher expression in males.

(B) As in (A), but *Z*-scores of stimulation-induced genes were pooled across cell types within each major immune lineage (B cells, myeloid cells, NK cells, CD4$^{+}$ T cells, and CD8$^{+}$ T cells) before calculating the median *Z*-score and bootstrap 95% CIs. For each condition, Z-scores were pooled across all gene-cell type pairs, such that cell types with more stimulation-induced genes have a larger contribution to the resulting summary statistics.

(C) Effect sizes ($\beta$ ± 95% CI) of age (per 10-year increase) and sex on the Hallmark IFN-$\alpha$ response (MSigDB M5911) pathway expression score in naïve CD4$^{+}$ T cells, shown separately for influenza A virus (IAV), SARS-CoV-2 (COV) and non-stimulated (NS) conditions. Pathway scores were computed on batch-corrected logCPM (**Methods**).

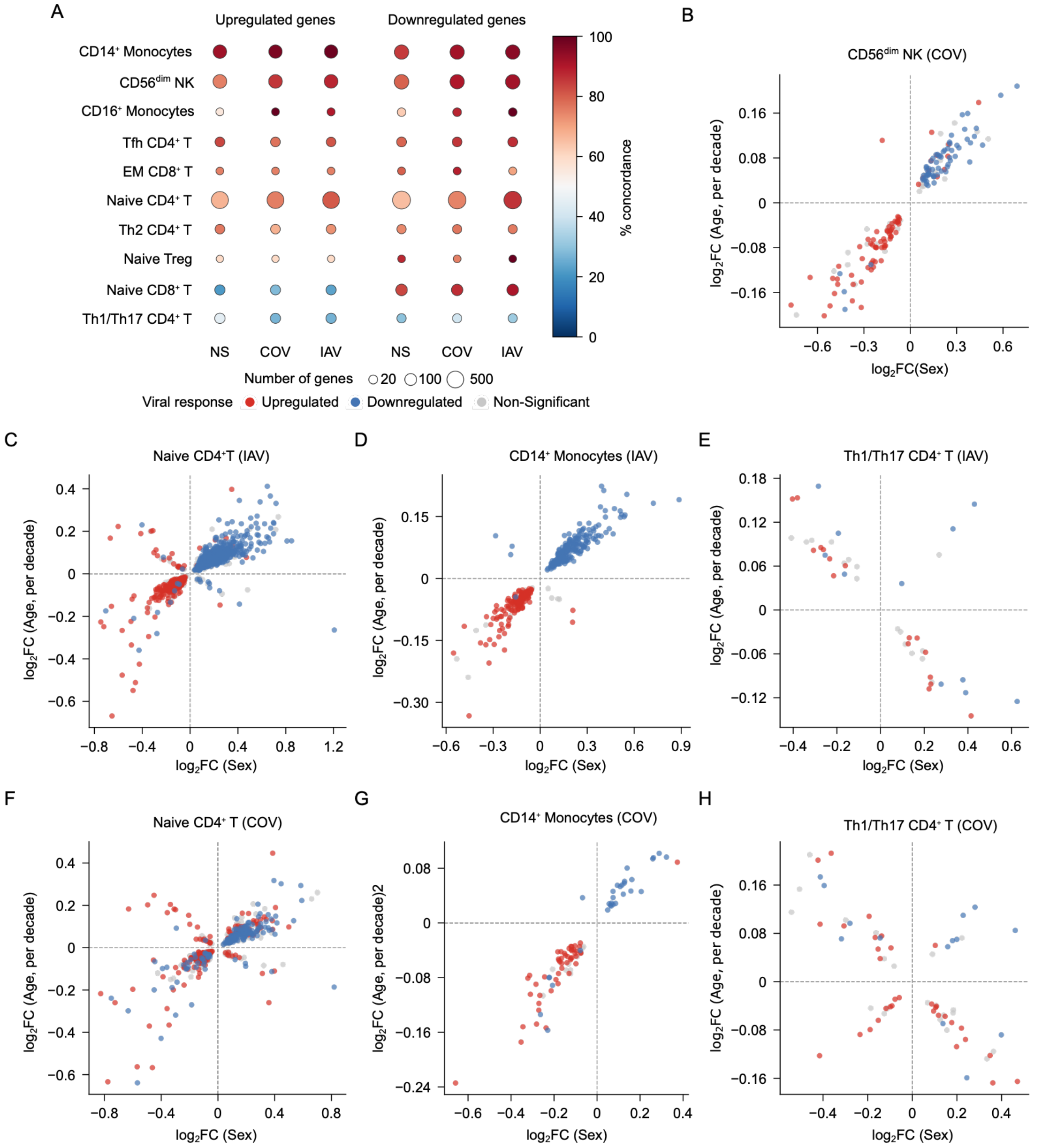



**Figure S19. Directional concordance of additive age and sex effects**

(A) For each cell type and condition with ≥20 additive genes (genes with a significant age effect and a significant sex effect in the same condition; FDR < 0.05 for both), genes were classified as upregulated or downregulated based on their responses to stimulation (FDR < 0.05, $|log_2FC| > 0.3$ for COV/IAV; union of COV and IAV gene sets for NS). Dot size reflects the number of upregulated or downregulated genes in each cell type and condition. Dot color indicates the percentage of genes showing the expected directional concordance — upregulated genes higher in younger female donors; downregulated genes higher in older male donors — on a blue (0%, fully discordant) to red (100%, fully concordant) scale. Cell types are ordered by mean concordance across all conditions and gene categories.

(B-H) Scatter plots comparing $log_2$ fold change associated with sex and age (change per decade) following IAV (C-E) or SARS-CoV-2 (COV; B and F-H) stimulation across representative cell types (B, $CD56^{dim}$ NK cells; C and F, naïve $CD4^+$ T cells; D and G, $CD14^+$ monocytes; and E and H, Th1/17 $CD4^+$ T cells). Each point represents a gene, colored by effect of stimulation: upregulated (red), downregulated (blue), or non-significant (grey). Dashed lines indicate zero effect size.

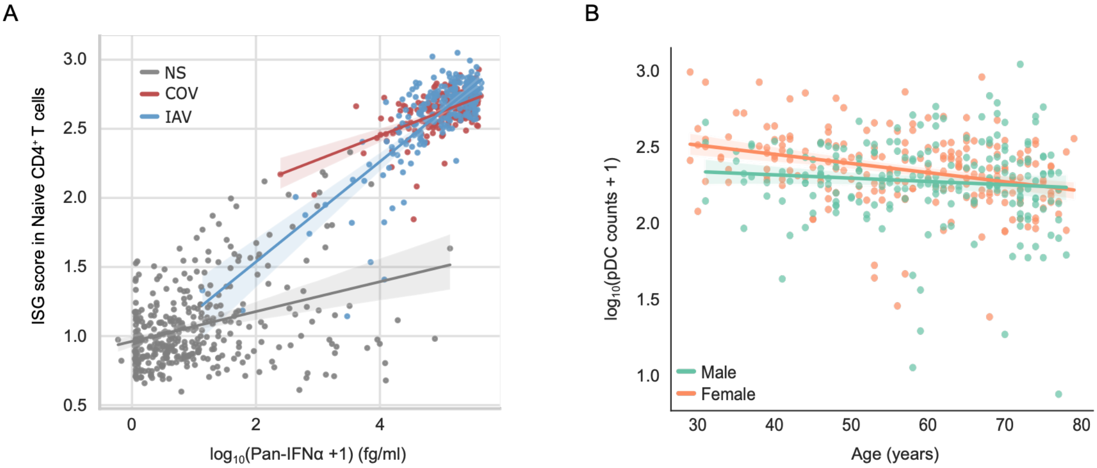


**Figure S20. IFNα expression affects age and sex differences in ISG response to viral stimulation**

(A) Scatter plot of Hallmark IFNα response (MSigDB M5911) pathway score (ISG score) in naïve $CD4^+$ T cells as a function of Pan-IFNα protein concentrations ($\log_{10}(\text{Pan-IFN}\alpha + 1)$ [fg/mL]) measured in culture supernatants. Points represent individual samples colored by experimental condition: non-stimulated (NS, grey), SARS-CoV-2-stimulated (COV, red) and Influenza A Virus-stimulated (IAV, blue). Linear regression trend lines are shown with 95% CI bands.

(B) Scatter plot of flow cytometry-derived plasmacytoid dendritic cell counts ($\log_{10}$(pDC count+1)) as a function of donor age (years) with donors stratified and colored by sex (female, orange; male, green). Solid lines represent linear regressions for each sex, with shaded regions indicating 95% CIs.

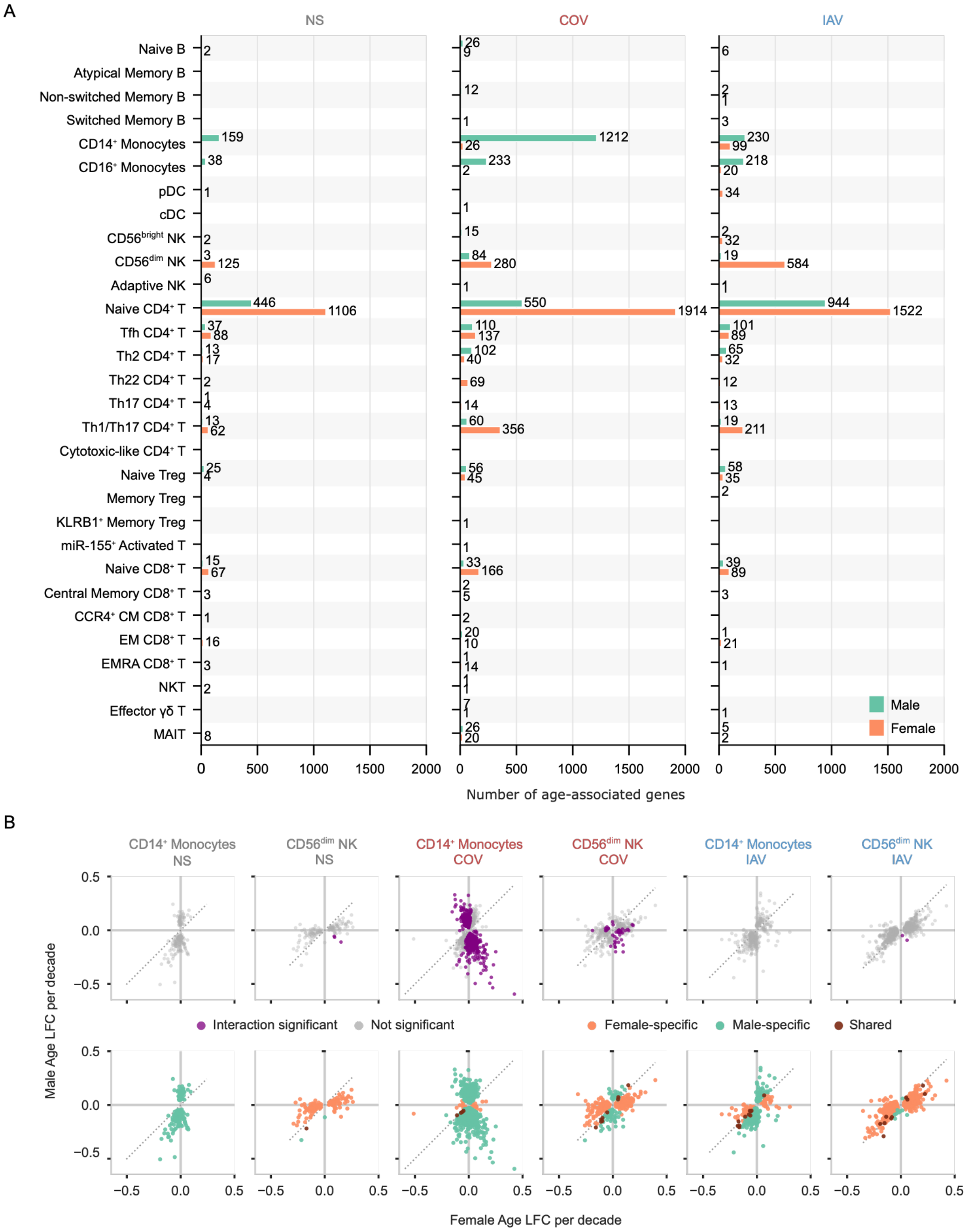


**Figure S21. Cell type-specific and stimulus-dependent divergence of age-associated transcriptional differences between sexes**

(A) Number of age-associated genes (FDR $< 0.05$) identified in females (orange) and males (green) for each cell type and condition (NS, COV, and IAV). For non-zero subsets, exact gene counts are annotated directly adjacent to each corresponding bar.

(B) Scatter plots comparing age-associated $\log_2$ fold changes in gene expression between females and males, shown separately for each cell type ($CD14^{+}$ monocytes and $CD56^{dim}$ NK cells) and condition (NS, COV, or IAV). Each point represents a gene identified as significant in males or females (FDR $< 0.05$) within the respective condition. Points are colored by age-by-sex interaction significance in the top row (purple, FDR $< 0.05$; gray, not significant) and colored by sex-stratified significance category within each condition in the bottom row (green, male-specific; orange, female-specific; brown, shared).

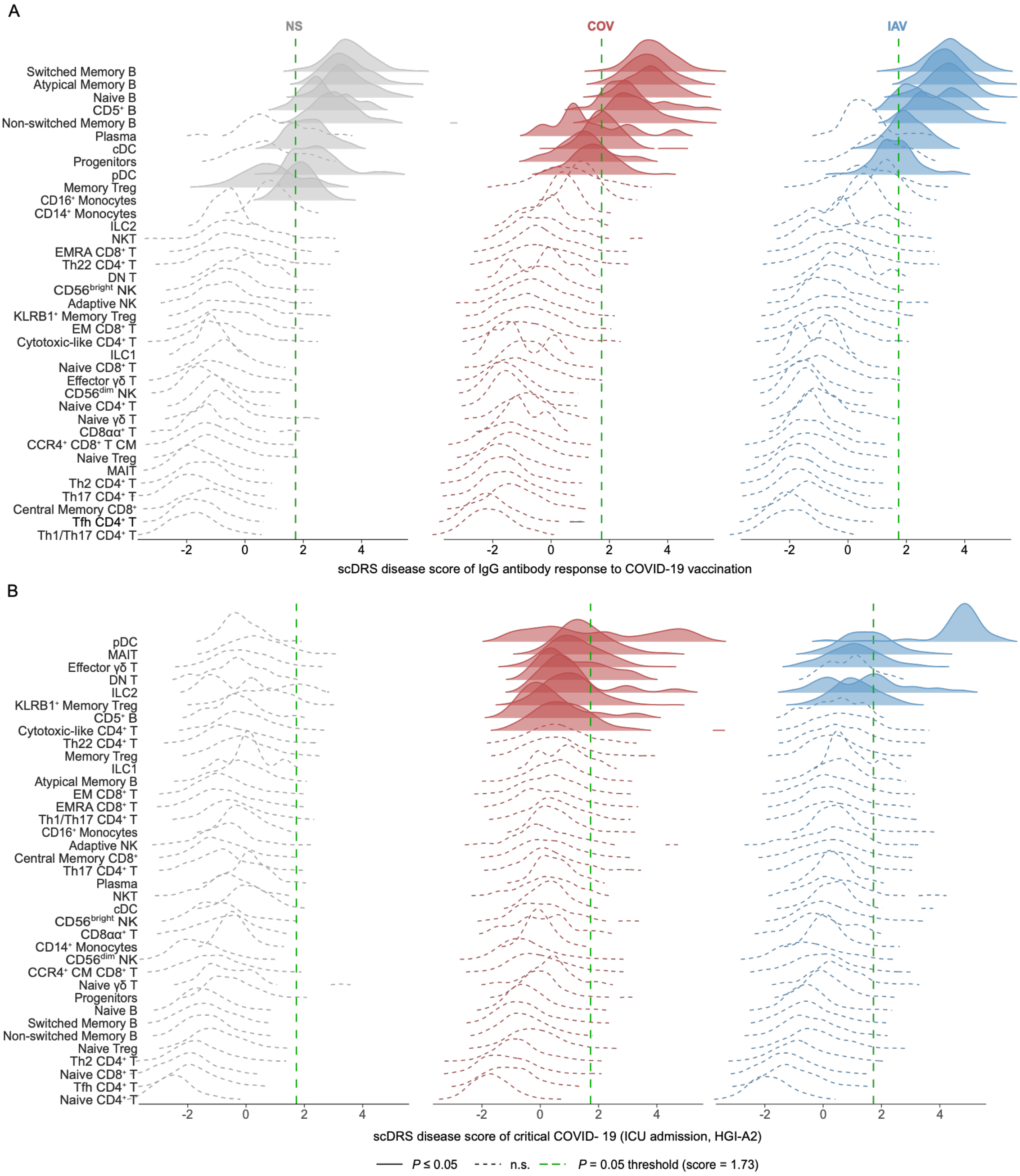


**Figure S22. scDRS identifies cellular states expressing disease-associated genes**
(A and B) Density plots of single-cell disease-relevance scores (scDRS) across cell types and conditions. Statistically significant cell-type associations (Monte Carlo $P < 0.05$) are displayed with filled density curves, while non-significant distributions are shown with dashed outlines. Vertical green dashed lines indicate the $P = 0.05$ significance threshold (scDRS = 1.73). Scores are shown for (A) IgG antibody response following the first dose of COVID-19 vaccination and (B) critical COVID-19 (ICU admission, HGI-A2).

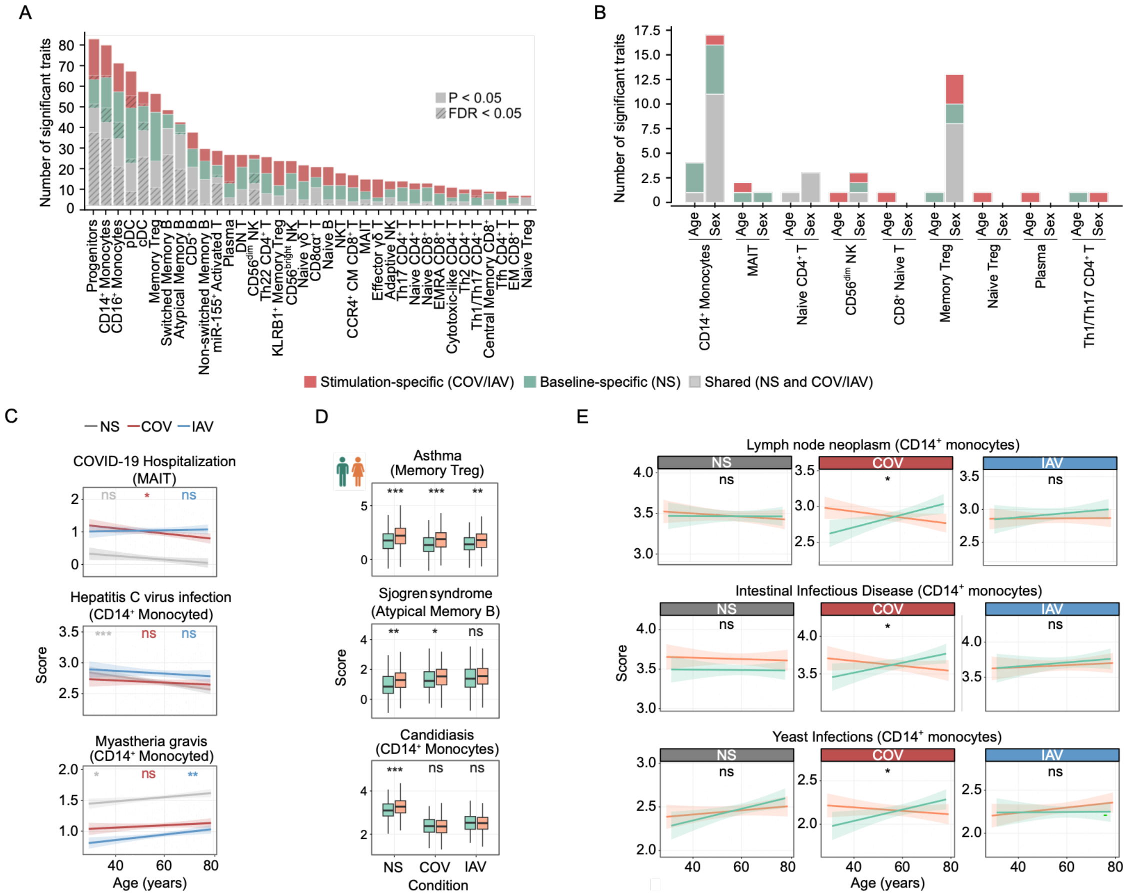


**Figure S23. Impact of age and sex on disease-associated transcriptional programs**

(A) Number of associated traits per cell type (scDRS Monte Carlo $P < 0.05$). Cell types are ordered by total number of associated traits. Bars are colored according to the condition-specific association pattern: stimulation-specific ($P > 0.05$ in NS; red), baseline-specific ($P > 0.05$ in both IAV and COV, green) or shared (grey). Solid-colored segments indicate associations that also reach FDR < 0.05 in at least one condition, whereas lighter, hatched segments indicate associations reaching nominal significance only.

(B) Number of traits displaying significant age- or sex-associated scDRS scores per cell type (FDR < 0.05), colored according to the condition-specific associated patterns defined in (A).

(C) Examples of traits with age-associated scDRS. For each trait and cell type, scDRS are plotted against donor age (years) for each condition (grey, NS; red, COV; blue, IAV). Lines show linear fits and shading shows 95% CIs. Asterisks above each plot indicate the significance of the age-association for each condition.

(D) Examples of traits with sex-associated scDRS. For each trait and cell type, boxplots show scDRS in males (green) and females (orange) across conditions. Boxes show the median and interquartile range, and whiskers show 1.5 × IQR. Asterisks indicate the significance of the sex association within each condition.

(E) Sex-dependent age trajectories across conditions in $CD14^{+}$ monocytes. For each trait, scDRS are plotted against age separately for males (green) and females (orange). Lines show linear fits and shading shows 95% CIs. Asterisks indicate the significance of the age × sex interaction in each condition. (C-E) Significance levels: ns, FDR ≥ 0.05; * FDR < 0.05; ** FDR < 0.01; *** FDR < 0.001).

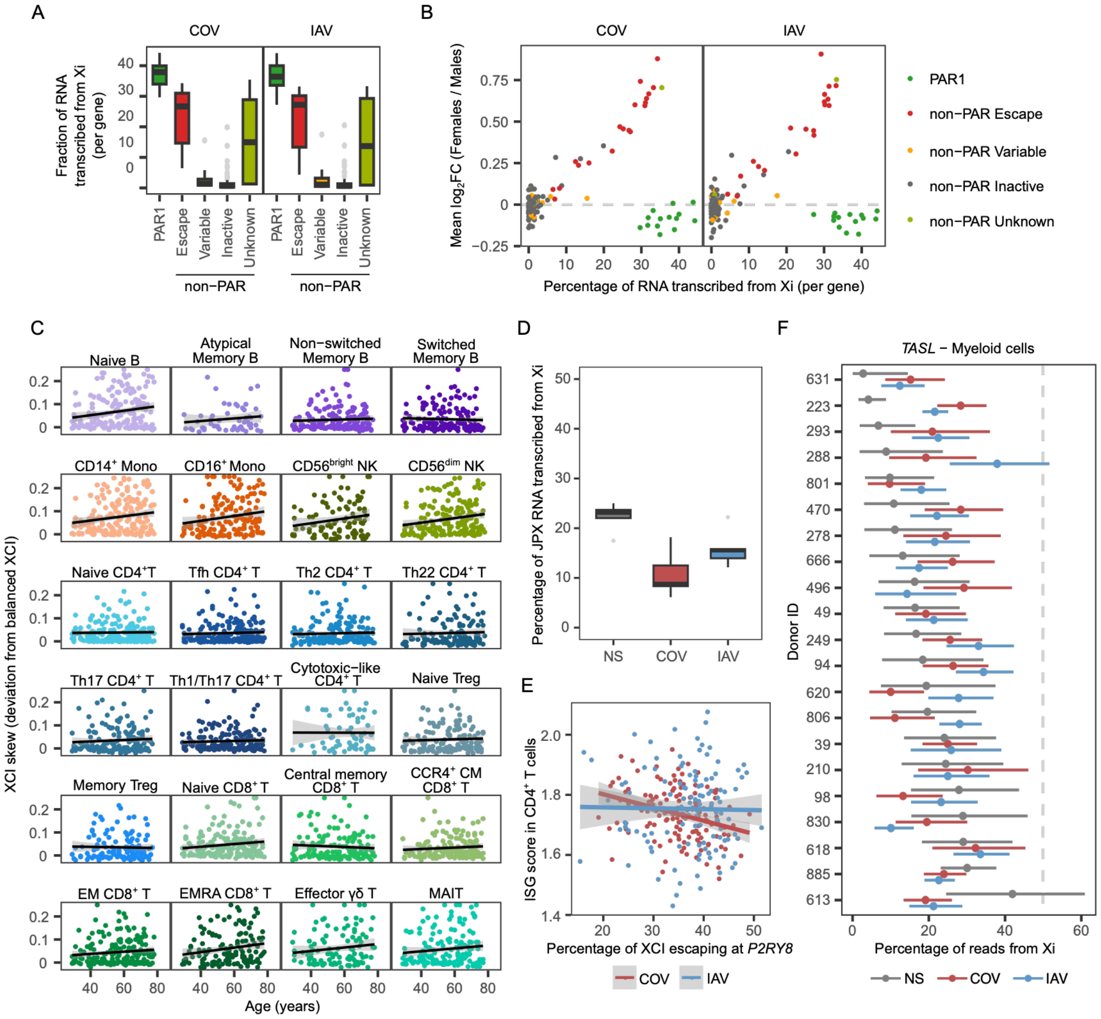


**Figure S24. Contribution of XCI to sex differences in immune responses**

(A) XCI escape levels (Xi expression ratio) under stimulated conditions (COV and IAV), stratified by PAR localization and annotated escape status.

(B) Sex differences in X-linked gene expression plotted against XCI escape levels under stimulated conditions. Each dot represents a gene, colored by PAR localization and annotated escape status as in (A).

(C) Age-associated increase in XCI skewing across cell types. For each donor, skewing is quantified as the squared deviation from balanced XCI (50%) in the proportion of cells inactivating the reference haplotype, corrected for the number of cells (**Methods**). Individuals contributing with <10 cells per cell type are excluded, and only cell types represented by >50 individuals are shown.

(D) Distribution across individuals of Xi expression ratio of *JPX* in resting and stimulated monocytes. For each condition, boxes bound the interquartile range (IQR; 25th to 75th percentiles, whiskers extend from Q1-1.5*IQR to Q3+1.5*IQR).

(E) ISG scores in $CD4^+$ T cells stimulated with SARS-CoV-2 (red) and IAV (blue) as a function of Xi expression ratio at *P2RY8*.

(C and E). Regression lines and 95% CIs are shown separately for each cell type (C) or condition (E).

(F) Per-donor estimates of the Xi expression ratio for *TASL* in resting and stimulated myeloid cells. For each donor and condition, bars indicate 95% binomial CIs. The dashed line indicates equal expression from both chromosomes.

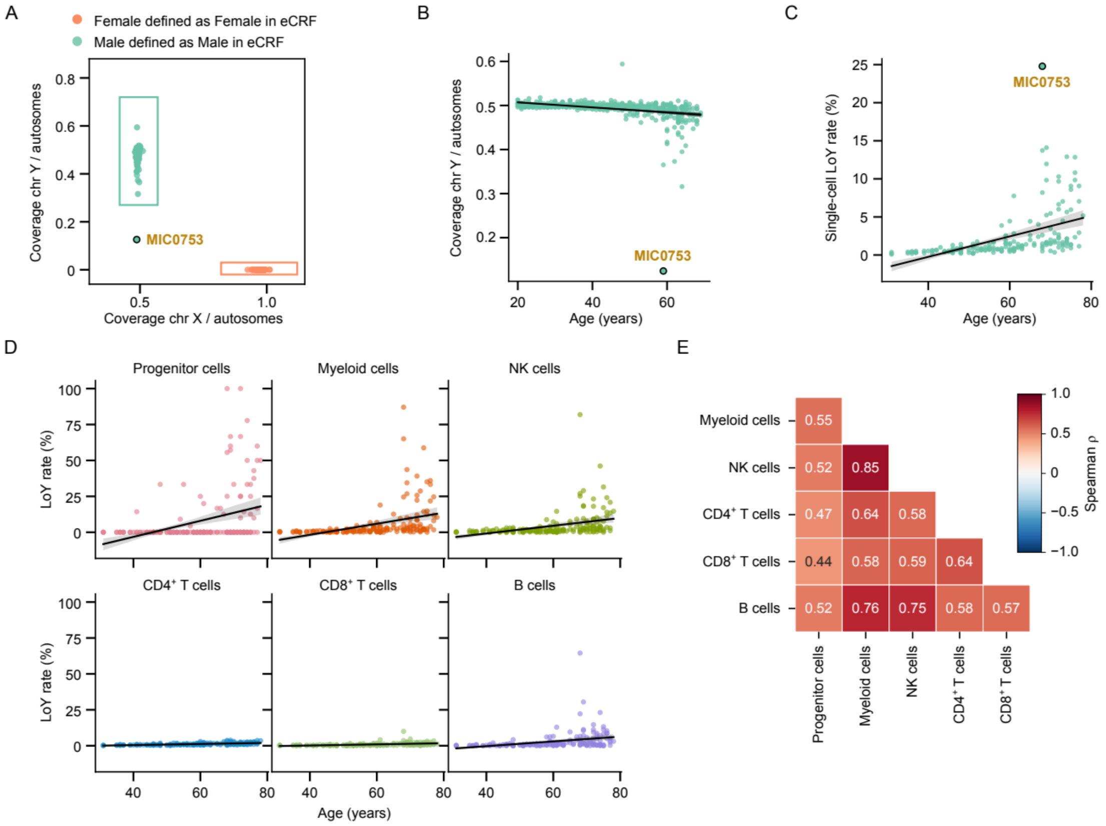


**Figure S25. Genomic and single-cell characterization of loss of Y the chromosome (LoY)**

(A) Scatter plot of the coverage of chromosomes X and Y relative to autosomal coverage across individuals, colored by self-reported gender, which matched genetic sex in all donors.

(B) Scatter plot of chromosome Y coverage relative to autosomal coverage in male individuals as a function of age.

(C) Scatter plot of single-cell LoY rates in male individuals as a function of age.

(D) Scatter plots of LoY rates in progenitor, myeloid, NK, $CD4^+$ T, $CD8^+$ T, and B cell lineages as a function of age.

(E) Heatmap showing Spearman’s correlation coefficients between LoY rates across major cell lineages.

(B-D) Lines represent linear regression fits.

(A-C) The donor MIC0753, exhibiting extreme LoY, is highlighted

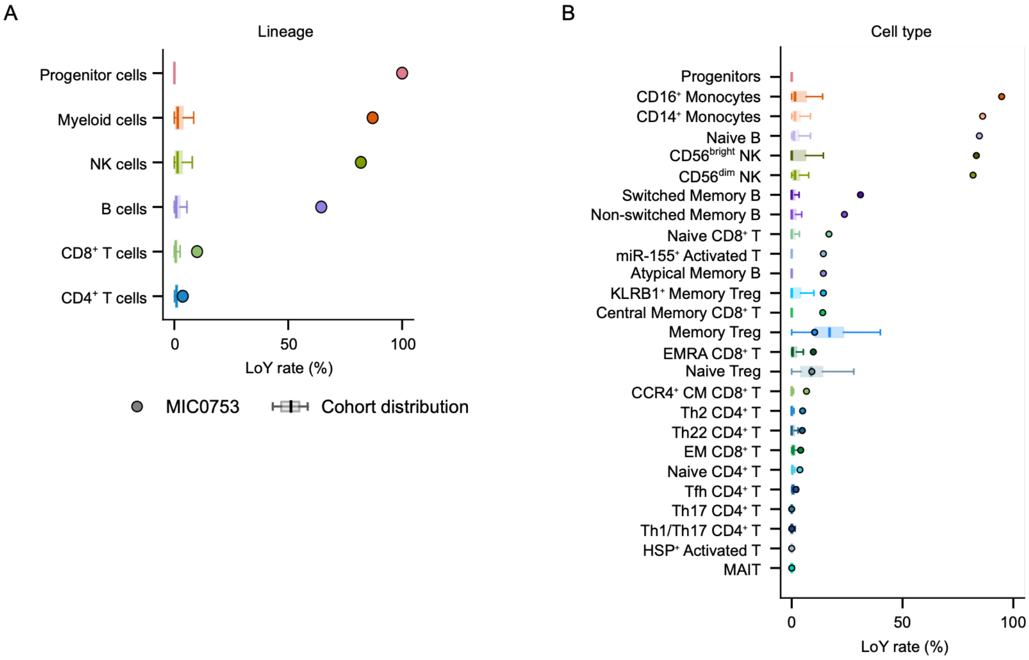


**Figure S26. LoY rates across immune cell lineages and cell types in donor MIC0753**

(A) LoY rates in donor MIC0753 across major blood cell lineages, with the corresponding cohort distributions shown for comparison.

(B) LoY rates in donor MIC0753 across all individual cell types, with the corresponding cohort distributions shown for comparison.

(A-B) Boxes bound the interquartile range (IQR; 25th to 75th percentiles, whiskers extend from Q1-1.5*IQR to Q3+1.5*IQR).

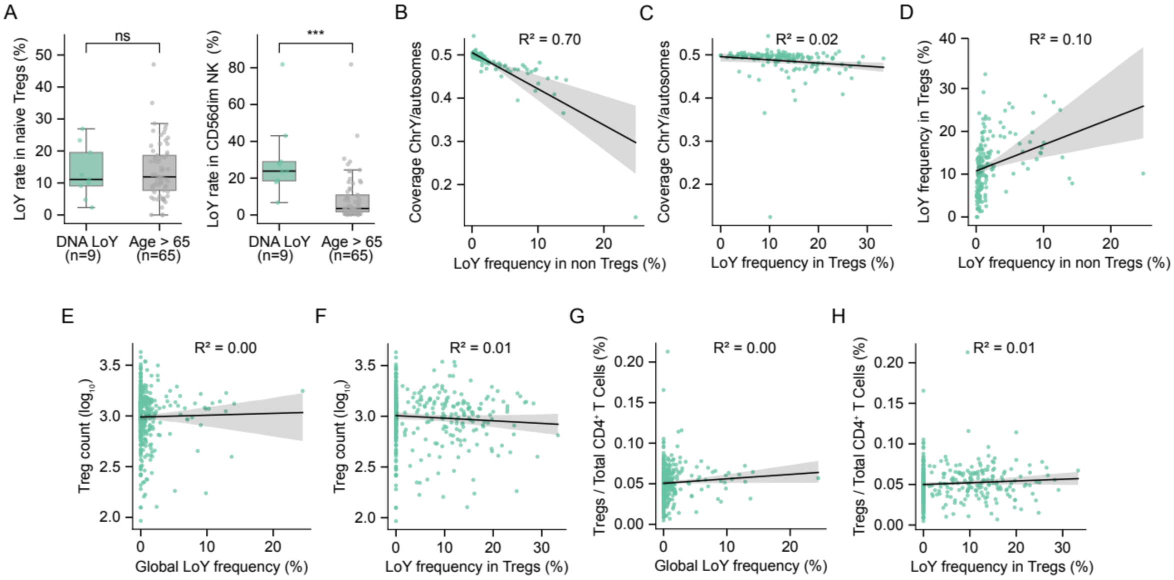



**Figure S27. Analysis of LoY in regulatory T cells, Related to Figure 4**

(A) LoY rates in naïve Tregs and $CD56^{dim}$ NK cells among 9 individuals with high WGS-based LoY and 65 age-matched controls (aged >65 years). Boxplots show the distribution of LoY rates in each group, with dots representing individual donors. Statistical significance was determined by Mann-Whitney U test (ns, not significant; ***, $P < 0.001$).

(B and C) Chromosome Y to autosomal sequence coverage ratio plotted against LoY frequency in non-Tregs (B) and Tregs (C). Linear regression lines (black) and 95% CIs (shaded regions) are shown alongside the coefficient of determination ($R^2$).

(D) Comparison of LoY frequency in Tregs (y-axis) and non-Tregs (x-axis) across individuals ($R^2 = 0.10$).

(E,F) Relationship between flow cytometry-derived Treg counts ($\log_{10}$ scale) and global LoY frequency (E; $R^2 = 0.00$) or Treg-specific LoY frequency (F; $R^2 = 0.01$).

(G,H) Ratio of Tregs to total $CD4^+$ T cells from flow cytometry plotted against global LoY frequency (G; $R^2 = 0.00$) or Treg-specific LoY frequency (H; $R^2 = 0.01$).

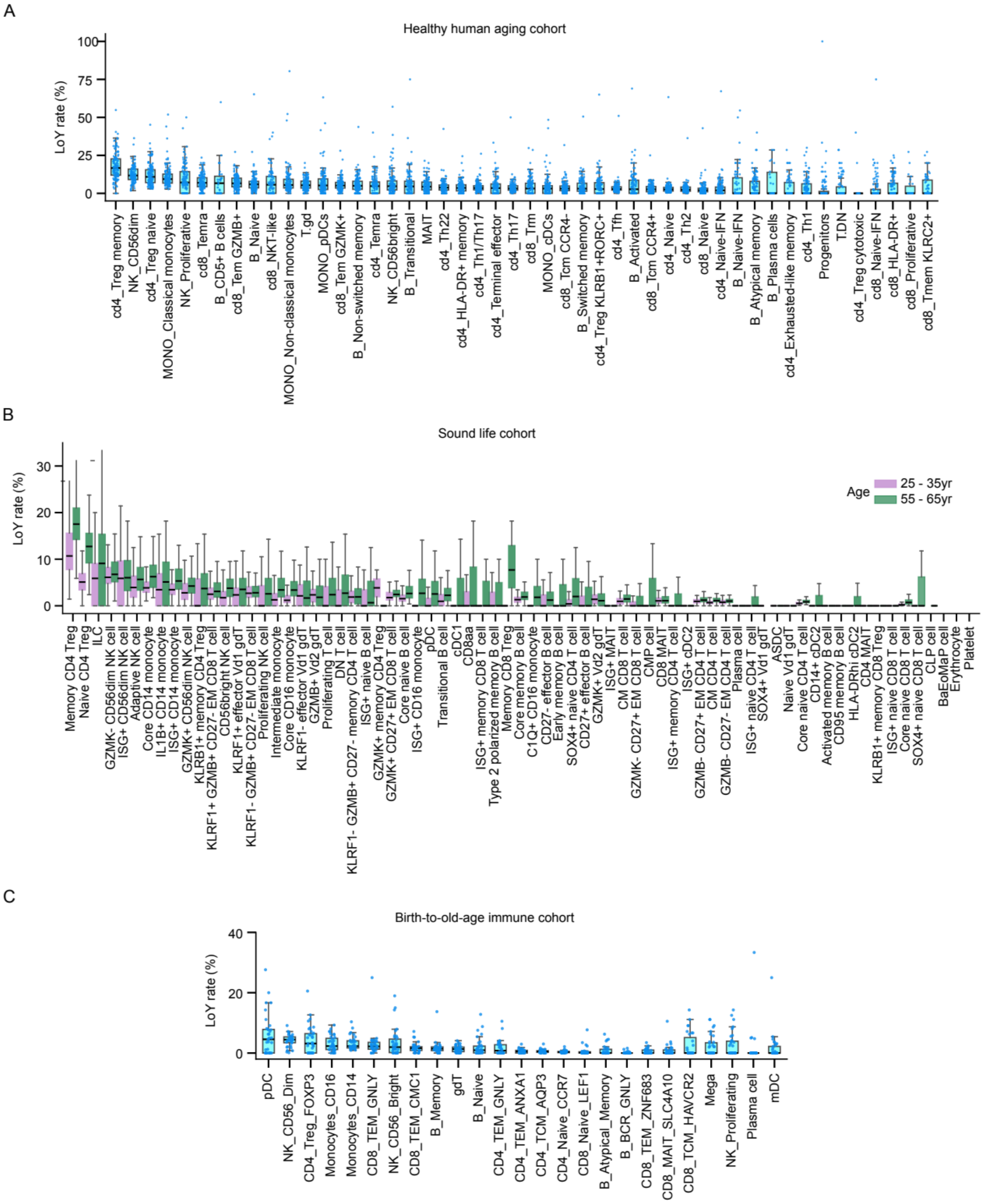


**Figure S28. LoY rates across cell types in independent cohorts, Related to Figure 4**

(A-C) Boxplots showing LoY rates (%) across immune cell types, ordered by decreasing LoY rate, in three independent cohorts: (A) Healthy human aging cohort[30], (B) Sound life cohort[6], stratified by age group (25–35 years in purple vs. 55–65 years in green), and (C) Birth-to-old-age immune cohort[31]. In each panel, center lines represent the median, box limits indicate the interquartile range (IQR), and whiskers extend to $1.5 \times$ IQR. Individual dots represent outlying data points.

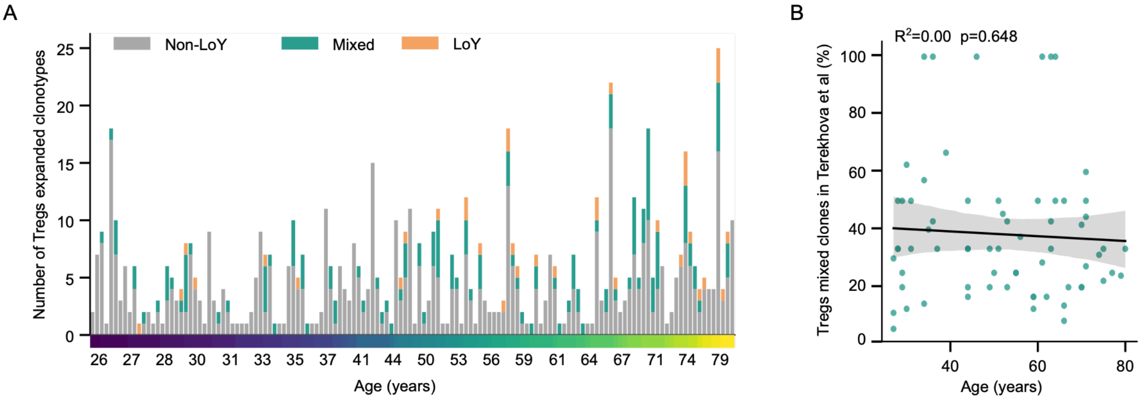


**Figure S29. Expanded Treg clonotypes across individuals, Related to Figure 4**

(A) Total number of expanded regulatory T cell (Treg) clonotypes detected per donor, with donors ordered by age and clonotypes color-coded according to LoY status (grey, non-LoY clonotypes; orange, LoY clonotypes; teal, mixed clonotypes containing both LoY and non-LoY cells).

(B) Percentage of mixed Treg clonotypes per individual as a function of age, in the cohort reported by Terekhova et al.[30]. The solid black line represents a linear regression fit, and grey shading indicates the 95% CI ($R^2 = 0.00$, $p = 0.648$).

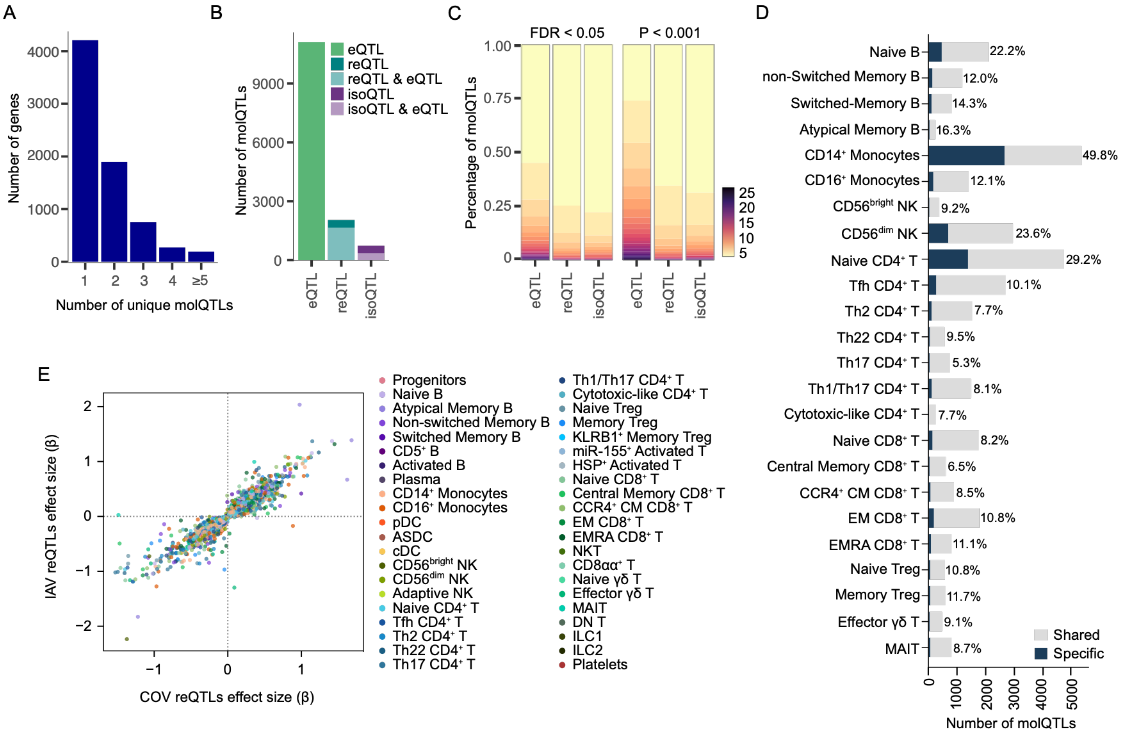


**Figure S30. Landscape and cell-type specificity of molecular QTLs, Related to Figure 5**

(A) Distribution of the number of unique independent index SNPs per gene across all molecular QTLs (molQTLs).

(B) Number of unique independent index SNPs per molQTL type. For reQTLs and isoQTLs, colors indicate whether the same SNP is also an eQTL (in which case it is counted as both an eQTL and a reQTL or isoQTL).

(C) Distribution of the number of cell types in which each molQTL type shows a significant effect, using two significance thresholds (FDR < 0.05, or $P < 0.001$). Colors indicate the number of cell types in which each molQTL is detected.

(D) Stacked bar plot showing the total number of molQTLs per cell type. Cell type-specific molQTLs (detected in only one cell type, ‘specific’) are shown in dark blue, whereas molQTLs shared across multiple cell types ("Shared") are shown in grey. Percentages at the end of each bar indicate the proportion of cell type-specific molQTLs in the corresponding cell type.

(E) Comparison of reQTL effect sizes following influenza A virus (IAV) and SARS-CoV-2 (COV) stimulation. Points are colored according to the cell type in which each reQTL was identified.

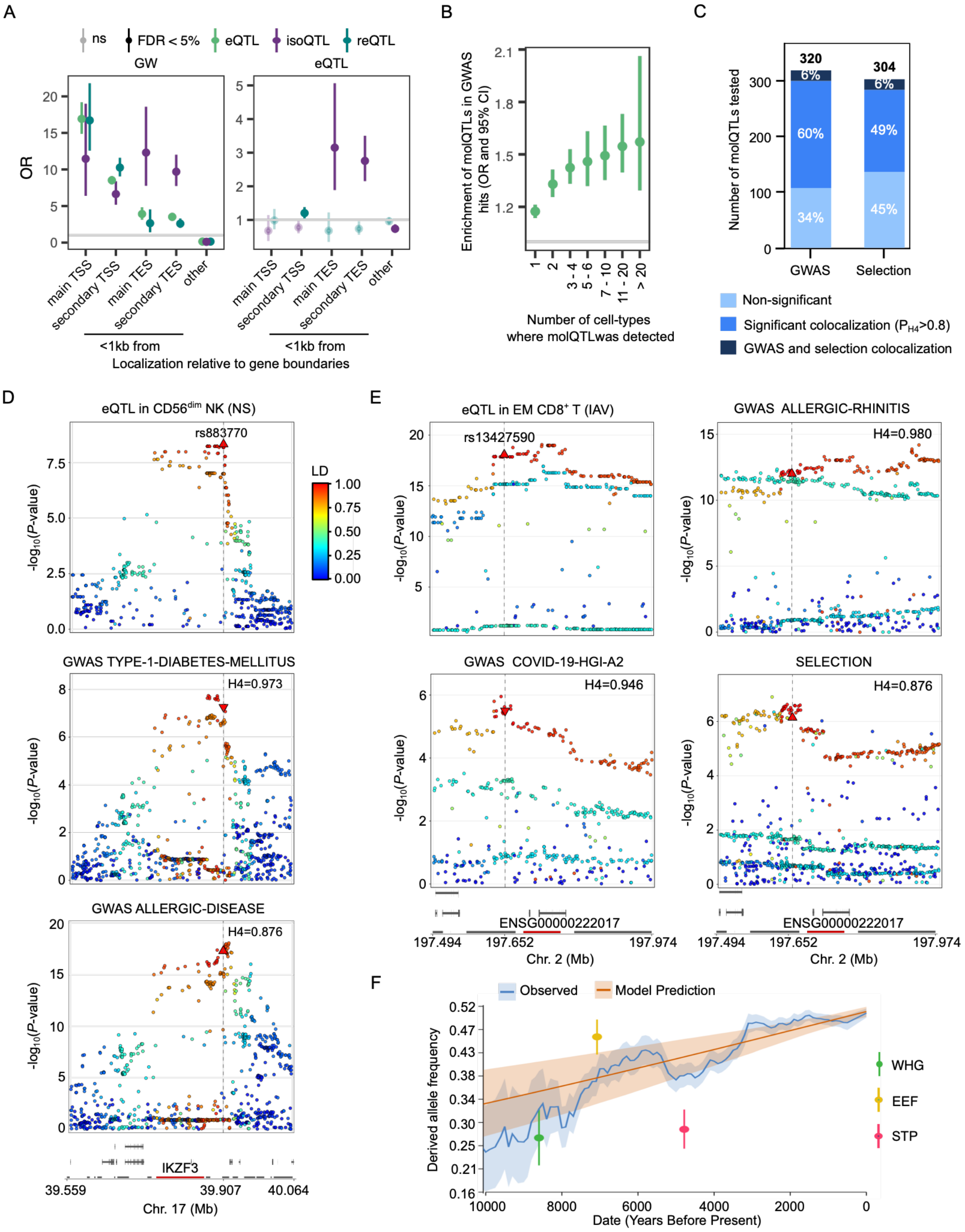



**Figure S31. Overlap of molQTLs with disease-associated and natural selection signals**

(A) Odds ratios (OR) for the enrichment of eQTLs (green), isoQTLs (purple) and reQTLs (teal) within 1 kb of main or secondary transcription start sites (TSS) and transcription end sites (TES), or outside these regions (“other”). *Left* (GW): Enrichment relative to the genome-wide background. *Right* (eQTL): Enrichment relative to baseline eQTLs. Points represent ORs, and vertical lines indicate 95% binomial CIs. Black outlines and saturated colors indicate significant enrichment (FDR < 0.05), whereas non-significant results are shown in faded colors. The horizontal grey line indicates OR = 1.

(B) Enrichment of molQTLs among GWAS hits as a function of the number of cell types in which each molQTL was detected (1, 2, 3–4, 5–6, 7–10, 11–20 and >20). Points represent ORs, and error bars indicate 95% binomial CIs. The horizontal grey line indicates OR = 1.

(C) Colocalization of molQTLs with GWAS (*left*) and natural selection (*right*) signals. Stacked bars show the number of molQTLs overlapping a GWAS or selection signal

($-\log_{10}(P) > 5$) that were tested for colocalization, categorized as follows: no significant evidence of colocalization (light blue), significant colocalization with the corresponding GWAS or selection signal (posterior probability of a shared causal variant, $PP_{H4} > 0.8$; blue), or significant colocalization with both GWAS and selection signals (dark blue). Numbers above the bars indicate the total number of molQTLs tested, and percentages indicate the proportion of tested molQTLs in each category.

(D) Colocalization of an *IKZF3* eQTL in non-stimulated $CD56^{dim}$ NK cells (*top*) with GWAS signals for type 1 diabetes mellitus (*middle*) and allergic disease (*bottom*). In each regional association plot, points represent variant-level $-\log_{10}(P)$ values and are colored according to linkage disequilibrium (LD, $r^2$) with the eQTL index SNP rs883770 (labeled). Triangles indicate the direction of effect (upward, positive; downward, negative). The vertical dashed line indicates the position of the eQTL index SNP. Posterior probabilities of a shared causal variant ($PP_{H4}$) are indicated in each GWAS panel. Genes at the locus are shown at the bottom, with *IKZF3* highlighted in red.

(E) Colocalization of an eQTL for *ENSG00000222017* in IAV-stimulated effector memory $CD8^{+}$ T cells (*top left*) with GWAS signals for allergic rhinitis (*top right*) and critical COVID-19 (HGI-A2*; bottom left*), as well as a signal of natural selection over the past 10,000 years (*bottom right*). Points are colored according to LD with the eQTL index SNP rs13427590 (labeled). Triangles indicate the direction of effect, and the vertical dashed line indicates the position of the eQTL index SNP. $PP_{H4}$ values are indicated in the GWAS and natural selection panels. Genes at the locus are shown below the regional association plots, with *ENSG00000222017* highlighted in red.

(F) Allele frequency trajectory of the eQTL index SNP rs13427590 over the past 10,000 years. The derived allele frequency estimated from ancient DNA is shown as a function of time (years before present). The blue line represents the estimated allele frequency, and the orange line represents the model-predicted frequency, with shaded areas indicating CIs. Points and vertical error bars indicate allele frequency estimates and 95% CIs, respectively, in Western hunter-gatherer (WHG, green), early European farmer (EEF, yellow) and Steppe (STP, pink) ancestry groups. Data were obtained from the AGES database.[17]

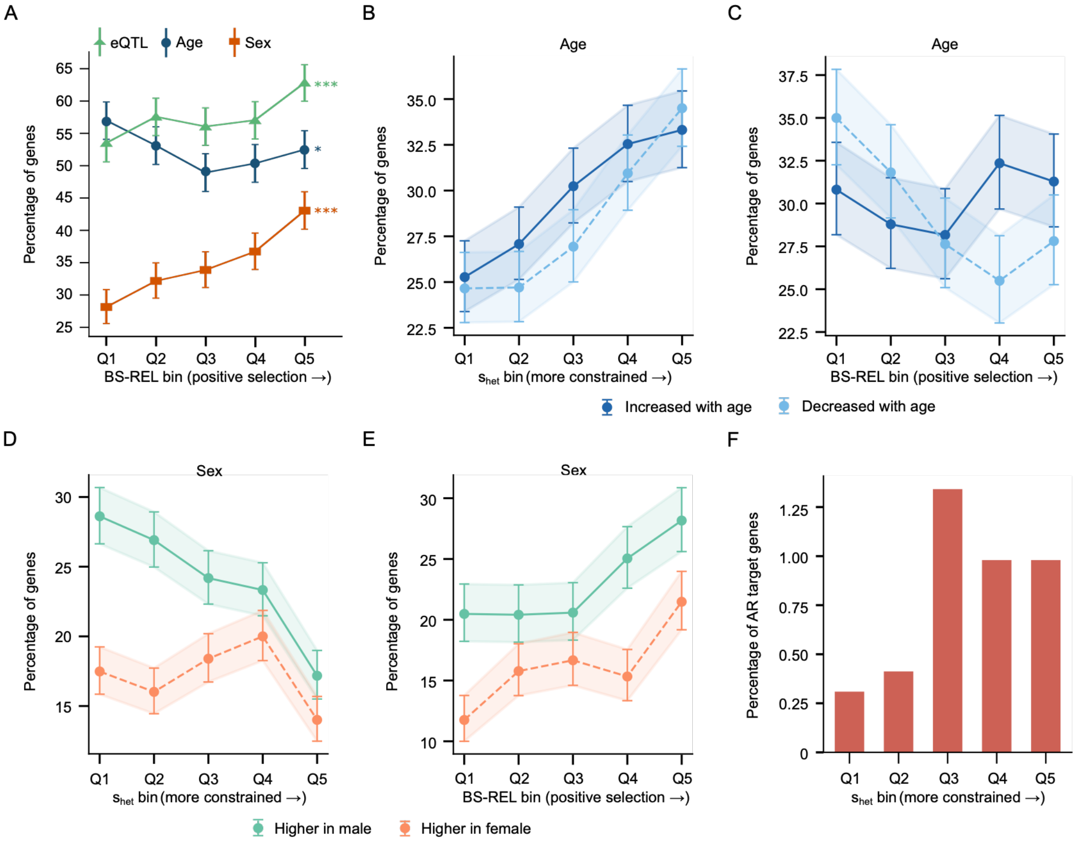


**Figure S32. Associations of gene constraint and positive selection with age-, sex-, and genetic effects on gene expression**

(A) Percentage of age- and sex-associated genes (dark blue circles and orange squares, respectively) and genes under genetic control (≥1 eQTL, green triangles) across BS-REL quintiles, ordered from weaker to stronger evidence of positive selection (Q1-Q5). Points represent the percentage of genes in each quintile, and error bars indicate 95% binomial CIs. Asterisks indicate the significance of trends across quintiles (*$P < 0.05$, ***$P < 0.001$).

(B,C) Percentage of genes showing increased (dark blue, solid) or decreased (light blue, dashed) expression with age, within each $s_{het}$ quintile (B) and BS-REL quintile (C). Points represent percentages, with error bars and shaded areas indicating 95% CIs.

(D,E) Percentage of genes with higher expression in males (green, solid) or females (orange, dashed), within each $s_{het}$ quintile (D) or BS-REL quintile (E). Error bars and shaded areas indicate 95% CIs, as in (B,C).

(F) Percentage of androgen receptor (AR) target genes in each $s_{het}$ constraint quintile.
